# SARGENT: ARG-based modeling of complex traits across populations and through evolutionary time

**DOI:** 10.64898/2026.12.04.771437

**Authors:** Nurdan Kuru, Shareef Khalid, Adam Siepel

**Affiliations:** Simons Center for Quantitative Biology, Cold Spring Harbor Laboratory, Cold Spring Harbor, NY; Graduate Program in Genetics, Stony Brook University, Stony Brook, NY

## Abstract

With recent advances in the reconstruction of ancestral recombination graphs (ARGs) for large human cohorts, new methods are emerging to leverage ARGs in the analysis of complex traits. It has been shown that ARGs can be naturally accommodated within the traditional framework of linear mixed models, but so far the role of the ARG has been limited to defining an improved genetic relatedness matrix. Here, we develop an ARG-based model for complex traits that unifies linear mixed models with Bayesian sparse regression. Our model, called *SARGENT* (*S*parse *ARG*-based *EN*coding of *T*raits), explicitly integrates observed genotypes and reconstructed local genealogies, allowing for both known and “missing” sources of heritability. We show by simulation that, given sufficiently accurate ARGs, SARGENT can offer improvements over state-of-the-art methods for genomic prediction from individual-level data when at least some causal variants are absent from the genotype matrix. ARG-based modeling additionally reveals that portability of trait prediction across ancestry groups is driven by older alleles, and that the “allele age spectrum” (AAS) of a trait predicts its portability. An analysis of several traits from All of Us shows that a summary-statistic extension of SARGENT offers competitive performance in biobank-scale trait prediction, and that the AAS differs substantially across traits. Altogether, these results show that joint modeling of SNPs and ARGs has the potential to improve genomic prediction and offer new insights into the evolutionary history of complex traits.

## Introduction

The idea of making use of relatedness among individuals in mapping from genotype to phenotype dates back to the origins of statistical genetics, appearing in Francis Galton’s early attempts to formulate a “Law of Ancestral Heredity,” Karl Pearson’s incomplete efforts to refine Galton’s theory, and R. A. Fisher’s eventual synthesis of these ideas with Mendelian genetics [1]. As the field developed through the twentieth century, techniques were introduced to extract information about relatedness from a variety of sources, including known pedigrees [2, 3], genetic markers [4–7], phylogenies [8, 9], and coalescence times [10] (reviewed in [11, 12]). The use of genetic relatedness—first from pedigrees and later from genotype-based genetic relatedness matrices (GRMs)—became particularly central in animal breeding, where it was incorporated into Henderson’s linear mixed model framework [13–16] to enable optimal prediction of breeding values and improve genetic gain. Over the past few decades, GRMs have also been widely adopted in human genetics [17–19] and plant breeding [20], and they are now central in state-of-the-art methods for association mapping and genomic prediction across systems [21–24].

As new methods have emerged to reconstruct evolutionary histories for large collections of genomes in the form of *ancestral recombination graphs* (ARGs) [25–32], investigators have begun to extend the notion of relatedness to consider the detailed coalescence and recombination events recorded in an ARG, which together fully define the correlation structure of a collection of colinear genomes [12,29,33–37]. In this way, complex-trait analyses can potentially leverage a refined representation of genetic covariance based on an explicit evolutionary model, in place of an approximation from pairwise genetic distances. Early attempts at incorporating ARGs into complex-trait analysis have demonstrated improvements in finding QTLs in understudied populations or with allelic heterogeneity [34], and improved power for trait associations particularly when causal variants are poorly tagged by genotyped or imputed markers [35].

Existing ARG-based approaches for complex-trait analysis, however, have made use of the ARG in somewhat limited ways. While these models differ in detail, they all use the ARG primarily to define a replacement for the GRM—called an “expected GRM” (eGRM) [33,34] or ARG-GRM [29]—which they then use in place of the genetic information directly provided by the primary genotype matrix. These ARG-based GRMs may better capture the influence of rare or poorly tagged variants, but, in other respects, the resulting models are essentially equivalent to standard GRM-based linear mixed models (LMMs). These studies have not fully leveraged the rich information in the ARG concerning variability over evolutionary time or along the genome, for example, by decomposing contributions to heritability by coalescence time, or precisely localizing trait associations to particular genomic positions. Finally, only a few applications of ARG-based LMMs have been considered, including region-based association testing or QTL mapping [34, 35], variance component analysis [35, 37], and genomic prediction within populations [37]. To our knowledge, the usefulness of these models for cross-ancestry prediction, fine-mapping, or broader evolutionary analyses has not yet been thoroughly investigated.

A longstanding alternative to LMMs for complex-trait analysis is sparse regression [38–41], where sparsity of associated variants is typically imposed by penalized-likelihood or Bayesian methods. In a sense, this modeling strategy is diametrically opposed to that of LMMs, because it assumes that only a small proportion of variants affect the phenotype, whereas LMMs assume all variants are relevant, with effect sizes normally distributed around zero [42]. As has been noted [15, 43], the LMM approach thus follows in a direct line from Fisher’s original infinitesimal model [2, 44], whereas sparse regression implicitly assumes a more oligogenic architecture. The Bayesian approach to sparse regression provides a convenient means for interpolating between the two paradigms, with the strength of the prior on per-genotype effect sizes influencing the degree of polygenicity. Indeed, Zhou et al. [42] showed that a hybrid model, called the Bayesian sparse linear mixed model (BSLMM), included both the standard LMM and sparse regression as special cases (see also [43, 45–47]). Importantly, BSLMM was capable, to a degree, of learning the genetic architecture from the data and it improved on standard approaches in both variance-component estimation and phenotype prediction. This model itself proved to be too computationally burdensome for use at biobank scales, but together with related approaches, it helped to inspire approximations and algorithmic improvements in methods such as BOLT-LMM [21, 48], SBayesR [23], and LDpred2 [49], which maintain a Bayesian architecture but have better scaling properties.

In this article, we unify ARG-based LMMs with Bayesian sparse-regression in a model we call *SARGENT* (*S*parse *ARG*-based *EN*coding of *T*raits). Like previous ARG-LMMs, SARGENT captures the full covariance structure of the ARG through random effects, but in addition, it directly incorporates the genotype matrix through fixed effects. As in the well-established BayesR family of models [23, 47, 50], the observed genotypes are assigned a sparse Gaussian mixture prior, so that most variants have no effect but a few can have large effects. The fixed and random effects are estimated jointly, using a stochastic expectation-maximization (EM) algorithm. We evaluate SARGENT extensively on simulated data, considering genomic prediction within and across populations as well as fine-mapping and other evolutionary analyses of complex traits. In our simulations, we explicitly include variants that contribute to trait heritability but whose identity remains unknown, as with structural variants that are intractable to sequencing or genotyping. We show that, like BSLMM, SARGENT is adaptive, behaving more like a standard sparse-regression model when the signal for association comes predominantly from typed SNPs and more like an ARG-LMM as the contribution from untyped variants increases. Taking advantage of the evolutionary information in the ARG, we further decompose contributions to heritability by allele age, and show that these “allele age spectra” (AAS) are predictive of portability across ancestries. We then adapt SARGENT to make use of summary statistics from large-scale GWAS data and apply it to several traits from the All of Us Biobank, demonstrating competitive performance in genomic prediction and differences between traits in AAS. Altogether, we show that SARGENT offers improvements in a variety of important analyses of complex traits by exploiting the rich information encoded in the ARG.

## Results

### Overview of modeling and inference strategy

We model a vector of *n* phenotypes, **y** ∈ ℝ^*n*^, as,

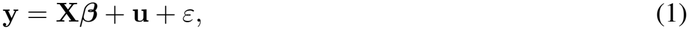

where **X** ∈ ℝ^*n×p*^ is a standard genotype matrix for *n* individuals and *p* markers (coded as 0/1/2 dosages and standardized), ***β*** ∈ ℝ^*p*^ is a corresponding vector of coefficients, **u** ∈ ℝ^*n*^ is a normally distributed random vector that reflects the pairwise relatedness of all individuals, and *ε ∼ N* (**0**, *σ*^2^**I**) captures nongenetic contributions to **y**. In the language of LMMs, ***β*** represents the *fixed effects* and **u** represents the *random effects* contributing to **y**.

In traditional LMMs, the covariance of **u** is defined by a *kinship* or *genetic relatedness matrix* (GRM), often denoted **K**, which is estimated from a known pedigree or available genotype data. It has recently been shown, however, that **K** can instead be defined from a given ancestral recombination graph (ARG) 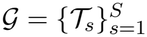 by taking a weighted average over covariance matrices **G**_*s*_ induced by the local trees *T*_*s*_ in the ARG [29, 33, 34]. These local covariance matrices **G**_*s*_, in turn, can be characterized using the longstanding practice of assuming the contributions to a polygenic trait evolve along the branches of a tree by a simple continuous diffusion (Brownian motion) process [8, 9] (see **Methods**). Together, these assumptions lead to an ARG-derived matrix **K** that can be interpreted as the expected genome-wide GRM (eGRM).

The main idea behind SARGENT is to combine such ARG-based random effects with fixed effects on all typed variants (**Fig. 1**). Similar to previous ARG-LMMs, we weight each local covariance matrix by the corresponding genomic span *l*_*s*_, so that the random effects have covariance,

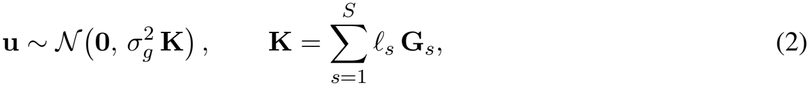

where 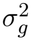 is a single variance component and **K** is the span-weighted eGRM. Therefore, the marginal distribution of **y** is Gaussian with mean **X*β*** and covariance 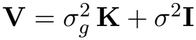 .

**Figure 1:**
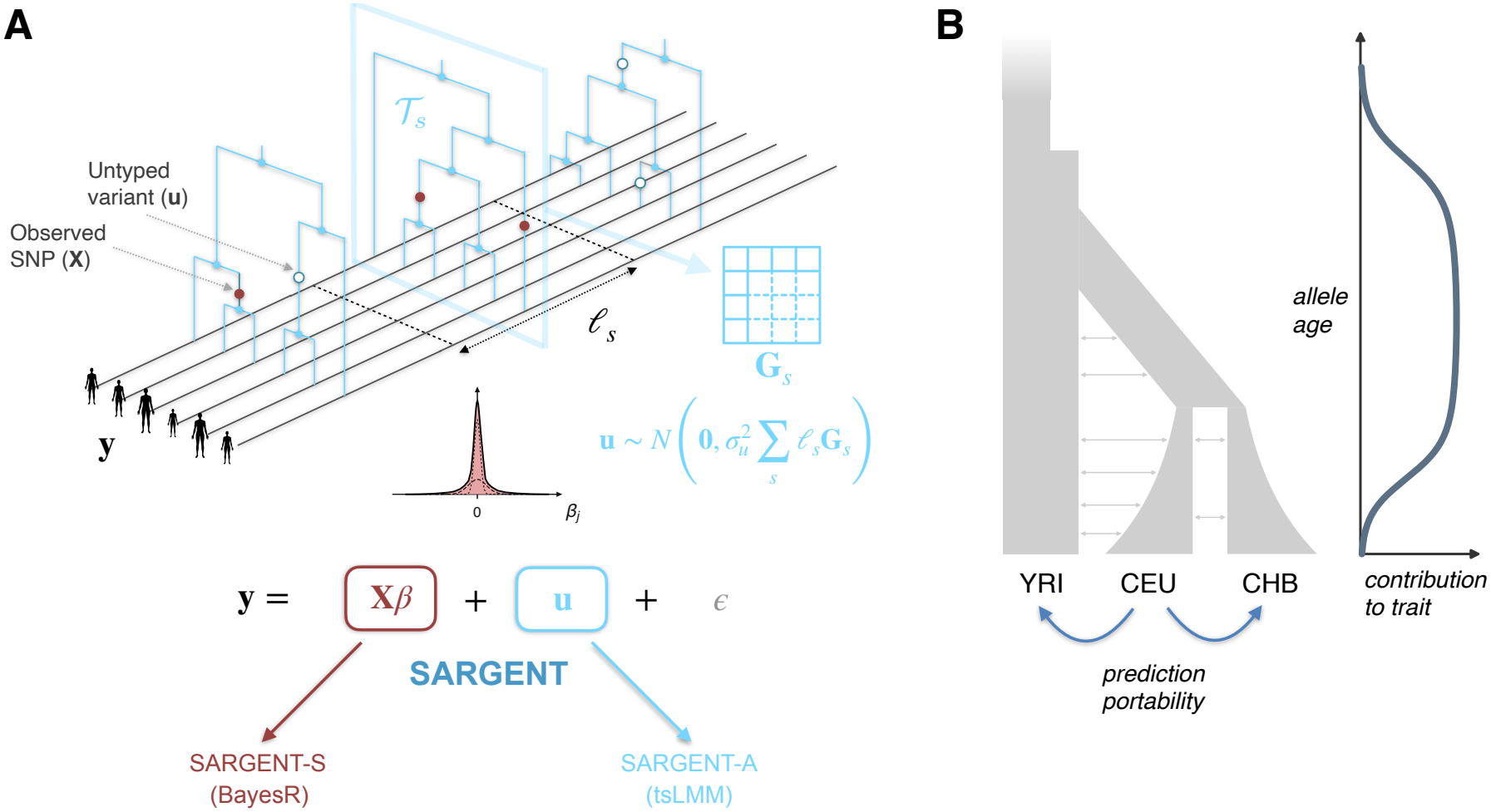
Conceptual illustration of *SARGENT* (*S*parse *ARG*-based *EN*coding of *T*raits). **(A)** Given an ancestral recombination graph (ARG) inferred for a large panel of individuals using a scalable method, the model describes a corresponding vector of complex traits **y** using a linear mixed model in which the observed genotypes **X** correspond to fixed effects ***β*** and the complex correlation structure of the ARG is captured using random effects **u**. In particular, each local tree *T*_*s*_ induces a corresponding covariance matrix **G**_*s*_ under the assumption that contributions to the trait evolve along the branches of the tree by Brownian motion, and the covariance of **u** is given by a weighted combination across segments, 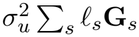, where *l*_*s*_ is the genomic span of segment *s*. Sparsity is induced through Gaussian-mixture priors on the SNP effects (*β*_*j*_). The fixed and random effects are jointly estimated from the data using an iterative algorithm (**Methods**). Notably, if the random effects are omitted (SARGENT-S), the model approximately reduces to the BayesR model [47,50], whereas if the fixed effects are omitted (SARGENT-A), it approximately reduces to a standard ARG-LMM such as tsLMM [37]. **(B)** Demographic model used for simulations [53, 54], consisting of Yoruba (YRI), European (CEU), and Han Chinese (CHB) ancestry groups (illustration adapted from [54]). In some experiments, the model is fitted to individuals from one ancestry group (e.g., CEU) and prediction accuracy is tested in another group (e.g., YRI). ARG-based analysis additionally allows inference of the relative contributions to a complex trait of variants with different allele ages, as discussed later in the paper.

For the typed-SNP effects we follow other Bayesian approaches for modeling polygenic traits [15, 21, 42, 47] by assigning a sparsity-inducing prior to each *β*_*j*_. In particular, we adopt the Gaussian mixture of the BayesR family [23, 47, 50], which appears to strike a good balance between simplicity and expressiveness,

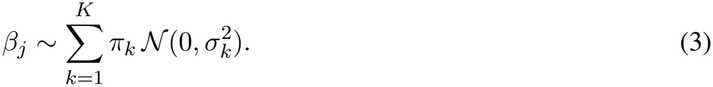

As in previous work [47,50], we assume *K* = 4 and treat the component variances 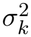 as fixed hyperparameters, estimating only the mixture weights *π*_*k*_. This approach allows us to marginalize over the *β*_*j*_ parameters, rather than estimating them directly.

Notably, the SARGENT model generalizes other well-established models in various ways. By removing the ARG-based random effects 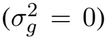, we obtain a standard sparse typed-SNP regression model, here called SARGENT-S, that is closely related to BayesR (see **Table 1**). Similarly, by removing the SNP-based fixed effects (***β*** = **0**) we obtain a standard span-weighted ARG-LMM, SARGENT-A, which we show behaves nearly identically to tsLMM [37]. It is also worth noting that, in the limit of a large and densely typed genotype matrix, **X**, together with a perfectly reconstructed ARG, *G*, the scaled kinship matrix, 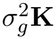, should converge to a SNP-based estimate of the GRM, causing the random component of the model to behave like that of a standard GRM-based LMM. While the SARGENT model does not precisely generalize the influential BSLMM model [42], it is analogous to it by integrating sparse regression with an LMM, effectively interpolating between these two modeling paradigms in a data-driven manner.

**Table 1:** Models and implementations compared in this study.

| **Name** | **Description** | **Reference** |
|---|---|---|
| *Individual-level methods* |  |  |
| GCTA | Infinitesimal mixed model on a typed-SNP relationship ma-trix, fit by REML. | [18, 19] |
| hapla | Mixed model on relationship matrices built from local hap-lotype clusters rather than individual SNPs. | [58] |
| BSLMM | Typed-SNP mixed model combining a sparse large-effect component with an infinitesimal one (GEMMA). | [42] |
| tsLMM | Mixed model whose relationship matrix is derived from the ARG instead of the SNPs. | [37] |
| BayesR | Sparse typed-SNP regression under a mixture-of-normals prior, fit by MCMC (GCTB). | [23, 47, 50] |
| SARGENT | Sparse typed-SNP effects and an ARG-based random effect, estimated jointly. | (this article) |
| *Methods using GWAS summary statistics* |  |  |
| LDpred2 | Bayesian polygenic score from GWAS summary statistics and an LD reference panel. | [49] |
| SBayesR | Summary-statistic version of BayesR, using GWAS sum-mary statistics and an LD reference panel (GCTB). | [23] |
| GWAS PRS | Published polygenic score weights, applied to the All of Us individuals without retraining. | [79, 106] |
| GWAS C+T | Polygenic score obtained by clumping and thresholding of the simulated GWAS. | [76] |
| SARGENT-G | SARGENT with typed-SNP effects informed by external GWAS summary statistics. | (this article) |

To fit the model to data, we jointly estimate the fixed and random effects with a stochastic EM algorithm, iterating a Bayesian update of the sparse typed-SNP effects and a restricted-maximum-likelihood (REML) update of the ARG variance component. The typed-SNP update step can either use Gibbs sampling or a faster mean-field variational approximation [40, 51]. In addition, throughout our implementation, we take advantage of linear-time operations on tree-sequence representations of the ARG [35,37] to ensure efficiency (see **Methods**).

Importantly, because each local matrix **G**_*s*_ reflects the branching structure of the corresponding local tree, the ARG-based random effect distributes heritable variance across branches of the ARG. As we will show, this property can be leveraged in a variety of ways, such as by capturing associations with genetic variants that are missing from **X**, fine-mapping such missing variants, and extracting information about the allele ages of trait-associated variants. For these reasons, the SARGENT model is particularly well suited for cases of incomplete genotype data (as from structural variants) and for applications that benefit from information about the temporal structure of heritable variation.

### Genomic prediction within an ancestry group in the presence of untyped causal variants

We began by evaluating the ability of SARGENT to predict held-out phenotypes on simulated data, in a setting where true evolutionary histories are known and model misspecification can be controlled. Briefly, we simulated 1,000 training and 500 test individuals (all diploid) over 500-kb regions using msprime [52] under the three-population out-of-Africa model in stdpopsim [53, 54] (see **Methods**). We initially drew all individuals from the European-ancestry (CEU) group, later extending the analysis to distinct ancestries (see below). Each trait was assigned either high (*h*^2^ = 0.8) or moderate (*h*^2^ = 0.5) total heritability, determined by 100 causal variants that were drawn uniformly from sites with minor-allele frequency (MAF) *>*1%. To achieve a realistic relationship between effect sizes and allele frequency, we assigned these causal variants effect variances proportional to [2*p*(1 *− p*)]^*α*^ where *p* is the MAF and *α* = *−*0.4, approximately as observed for human polygenic traits (see, e.g., [55–57]). Individual phenotypes were then generated as a sum of causal-variant effects and independent Gaussian noise, with the noise scaled to achieve the target heritability.

The ARG is primarily of value in trait prediction when causal variants are incompletely genotyped, owing to conditional independence of the phenotype and ARG given the causal genotypes (see **Discussion**). We therefore designed our simulations to include such untyped variants in two complementary ways. In our main set of simulations, we explicitly introduced a separate class of 40 additional untyped causal variants (MAF *>*2%), with a parameter *φ* controlling their fractional contribution to the overall heritability. These untyped variants can be thought of as simulated structural variants, which contribute to traits of interest but are difficult to genotype. In addition to *φ*, we measured for each simulation a second, smaller quantity, *φ*_LD_, which discounts each causal variant’s contribution by how well it is tagged by the best-matching typed variant (see **Methods**). Thus, *φ* is the fraction of heritability carried by variants absent from the typed panel, whereas *φ*_LD_ is the fraction that is not captured by the best-tagging SNP. In our setting, the two were nearly proportional, with *φ*_LD_ *≈* 0.36 *φ*. We simulated data sets over a range of values of *φ*, with values close to zero representing scenarios where essentially all causal variants are typed and large values representing scenarios where untyped variants account for substantial fractions of heritability (up to *φ* = 0.9 or *φ*_LD_ = 0.32). In a second set of simulations, we instead varied the density of the typed panel, thinning it from whole-genome sequencing (*∼*3800 SNPs/Mb) down to the densities of common genotyping arrays and sparser, low-coverage panels. In this case, a portion of the simulated causal variants are untyped simply because they are absent in sparser panels.

We applied SARGENT to each simulated data set, fitting the model to the 1,000 training samples and then measuring prediction accuracy on the 500 held-out samples in terms of the squared Pearson’s correlation (*r*^2^). For comparison, we carried out identical experiments with a range of leading methods for genomic prediction based on individual data, including three SNP-based methods—BSLMM (implemented in Gemma) [42], BayesR (implemented in GCTB) [23, 50], and the standard BLUP approach in GCTA [19]— as well as a recently published haplotype-based method, hapla [58], and an ARG-based LMM, tsLMM [37] (see **Table 1**). With SARGENT and tsLMM, we carried out experiments first based on the true ARG and later based on reconstructed ARGs (see below).

For validation, we evaluated not only the full version of SARGENT but also specializations of the model that consider the ARG only (denoted SARGENT-A) and the SNPs only (SARGENT-S), using Gibbs sampling for inference of fixed effects, which we found performed slightly better than variational inference (see **Methods**). As noted, the SARGENT model reduces to a standard ARG-LMM when SNPs are ignored and it reduces to a standard Gaussian mixture model for SNP effects when the ARG is ignored. Thus, we expect similar performance of the ARG-only SARGENT-A model to tsLMM, and of the SNP-only SARGENT-S model to BayesR, modulo differences in implementation. We found, indeed, that the prediction accuracy on held-out samples was nearly identical across a range of values of *φ* for SARGENT-A and tsLMM, and for SARGENT-S and BayesR (**Supplementary Fig. S1**). These previously published methods thus naturally represent bounds on SARGENT’s performance when either the ARG or the SNPs dominate in inference. In these experiments, we found that our SARGENT-S implementation was somewhat faster than the GCTB implementation of BayesR (by about 3.5x), but our SARGENT-A implementation was slower than tsLMM (by about 4x; **Supplementary Table S1**), owing to its strategy of explicitly building and caching the eigen-decomposition of the kinship matrix (see **Methods** and **Discussion**).

Consistent with this bounding behavior, the full SARGENT model—which uses both the SNPs and the ARG—performed nearly identically to the best SNP-based methods at low values of *φ*, where most causal variants are typed, and nearly identically to tsLMM at high values of *φ*, where untyped variants make large contributions and ARG-based methods perform best (**Fig. 2A**; **Supplementary Fig. S2**). In this way, SARGENT exhibits the desired behavior of leveraging causal SNPs when they are available and falling back on the information in the ARG when they are not, thereby matching best-in-class performance at both ends of the *φ* spectrum. Interestingly, however, at intermediate values of *φ*, SARGENT displays small but consistent advantages over SNP-based methods (by up to *∼*5% relative to BSLMM) while maintaining an advantage over tsLMM. It is therefore the best method at accommodating moderate contributions from untyped variants.

**Figure 2:**
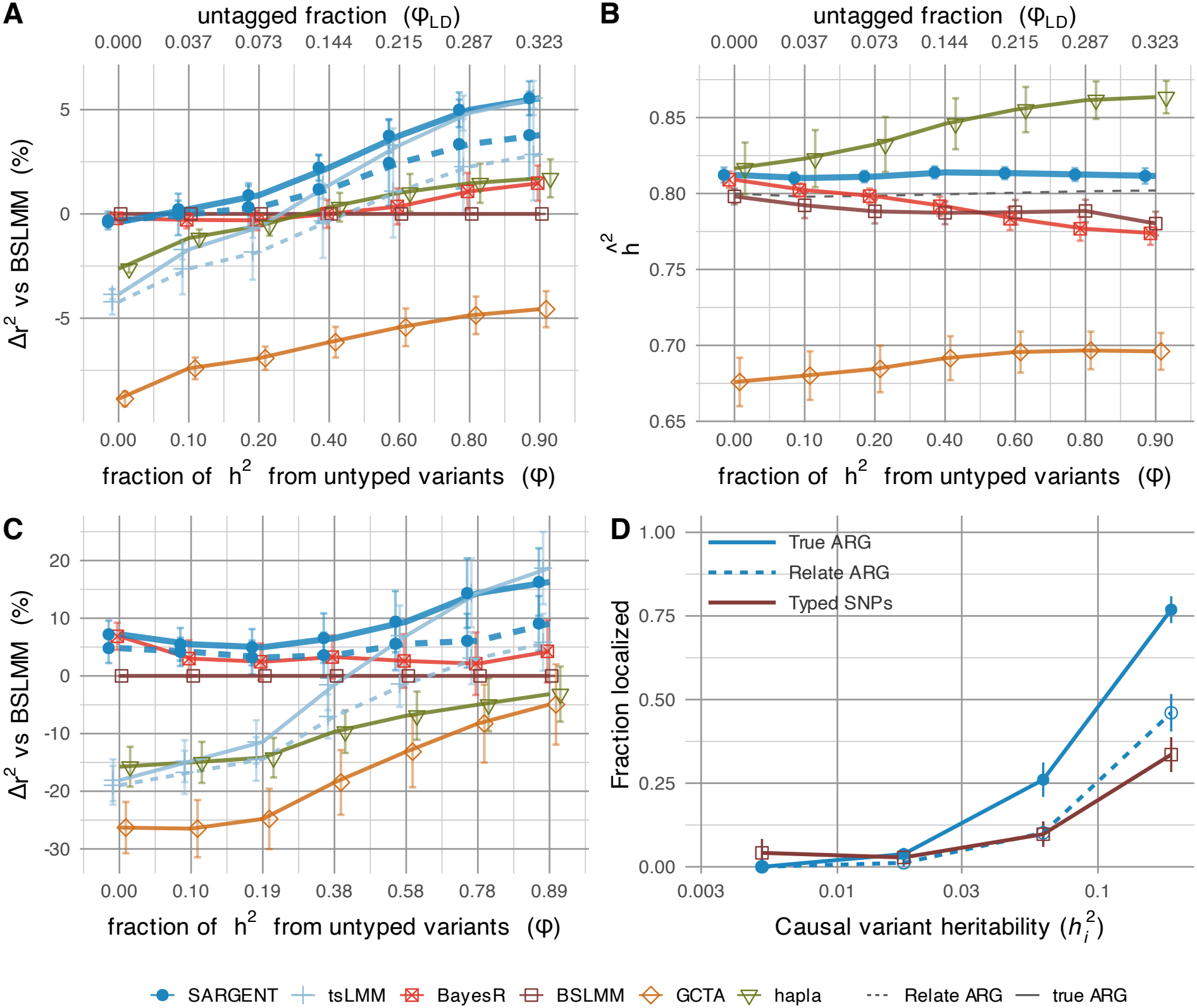
Prediction accuracy and localization (simulated data). **(A)** Held-out prediction accuracy within an ancestry group (CEU), relative to BSLMM (Δ*r*^2^). **(B)** Estimates of total heritability (*ĥ*^2^) within an ancestry group. **(C)** Prediction accuracy for a CEU*→*YRI transfer, relative to BSLMM (Δ*r*^2^). **(D)** Fraction of untyped causal variants localized, as a function of the heritability accounted for by each variant (*h*_i_^2^). In **A–C**, results are shown for SARGENT and for previously published methods BayesR, GCTA, tsLMM, BSLMM, and hapla (see **Table 1**). *φ* (bottom *x*-axis) indicates the fractional contribution of untyped variants to *h*^2^ and *φ*_LD_ (top *x*-axis) is the approximate share that cannot be recovered by the best-tagging SNP (see text). Line types indicate use of either the true (solid) or a Relate-reconstructed (dashed) ARG for SARGENT and tsLMM. In **B**, the dashed line indicates the true *h*^2^. tsLMM is omitted here owing to a different normalization in its variance-component estimator. In **D**, localization is achieved when a method’s 5% family-wise significant set contains a unit reaching *r*^2^ *≥* 0.8 with its true carrier vector (**Methods**). Points represent means over 10 **(A, B)** or 40 **(C)** replicates (*±*1 SE); or, in **D**, over the replicates contributing to each bin (24–40 of 40; *±*1 SE). As discussed in the text, simulations assumed the stdpopsim out-of-Africa model [53, 54], with *L* = 500 kb, *h*^2^ = 0.8, and *n*_train_*/n*_test_ = 1000*/*500.

Notably, in these experiments, SARGENT and the other top methods achieve *r*^2^ values close to the heritability when *φ* = 0 (*r*^2^ *≈* 0.78 in **Supplementary Fig. S2A** and *r*^2^ *≈* 0.47 in **Supplementary Fig. S2B**). The best SNP-based methods decline substantially in accuracy at large *φ* (to *r*^2^ *≈* 0.70 and *r*^2^ *≈* 0.40, respectively), but by taking advantage of the ARG, SARGENT and tsLMM recover a portion of that accuracy (achieving *r*^2^ *≈* 0.73 and *r*^2^ *≈* 0.42, respectively). As might be expected, the hapla method— which uses haplotype clusters rather than SNPs—shows performance intermediate between the SNP- and ARG-based methods across values of *φ*. The GCTA method performed more poorly than the others in these experiments, apparently because its use of a single normal prior for every SNP is misspecified relative to the sparse architecture simulated here (with roughly 5% of typed SNPs being causal).

We observed similar behavior in our second set of experiments, where we varied the density of the typed SNPs rather than the contributions of a separate class of untyped SNPs. As when varying *φ*, the SNP-based methods perform best at high densities of typed SNPs, with SARGENT matching them (**Supplementary Fig. S3A&B**). Their performance steadily declines as the typed-SNP density decreases, and the ARG-based methods (tsLMM and SARGENT) eventually eclipse them. At 250 SNPs/Mb, approximately as with many common genotyping arrays, SARGENT and tsLMM offer improvements of as much as 9–10% (with *h*^2^ = 0.8) over the best SNP-based methods. As SNP density further decreases, to a level seen in some agricultural applications, the SNP-based methods decline steeply in accuracy. Notably, in these experiments, where the true ARG is assumed to be known, tsLMM is invariant to SNP density and appears as a horizontal line in the plots. SARGENT shows similar performance to tsLMM overall, but offers a slight improvement at high SNP densities.

In these experiments, the untyped causal variants are common, so that even if they are poorly tagged by any one typed SNP, they nevertheless tend to be well predicted by combinations of typed SNPs. Indeed, even at *φ* = 0.9, only about 2% of the genetic variance lies outside the linear span of the genotype matrix (see **Supplementary Methods**). To test a regime with less efficient tagging, we simulated untyped variants that were rare relative to the panel (40 variants with MAF 0.5–1%), so that up to 24% of the genetic variance was beyond the reach of any linear SNP model (**Supplementary Fig. S4**). In this setting, the SNP-based methods declined far more steeply in accuracy (e.g., from *r*^2^ *≈* 0.78 to 0.46–0.48), whereas the ARG-based methods declined only to *r*^2^ *≈* 0.64 (based on the true ARG), leading to relative improvements of ARG methods of more than 30% (results for *h*^2^ = 0.5 were similar; **Supplementary Fig. S4**). Thus, the use of the ARG appears to be especially beneficial in genomic prediction when untyped causal variants are rare and inefficiently tagged by typed SNPs (see also [29, 35]).

We also evaluated each method’s estimates of heritability against the true values of *h*^2^ = 0.8 and *h*^2^ = 0.5 (**Fig. 2B**; **Supplementary Fig. S2C&D**). Most estimators were fairly close to the truth, with somewhat better agreement (within 2–4%) at high simulated heritability than at moderate heritability (within 5–8%), where the signal from the data is weaker. Two exceptions were hapla, which substantially over-estimated heritability at large values of *φ*, where its REML variance-component estimator is misspecified; and GCTA, which generally under-estimated heritability, again owing to its misspecified prior. As might be expected, the SNP-based methods under-estimated *h*^2^ at large *φ*, where they have access to fewer of the causal variants. By contrast, SARGENT’s estimates of *h*^2^ stayed nearly constant as *φ* increased, although they did slightly over-estimate the true values. Interestingly, we found that SARGENT’s separate SNP and ARG components provided unbiased estimates of *h*^2^, but their combination in one model causes some of the noise in the data to be absorbed, resulting in a slight upward bias. The heritability estimates in the experiments based on varying SNP density were generally similar, although in this case, the SNP-based estimators could be seen to plummet at very low density (**Supplementary Fig. S3C&D**).

In real applications, of course, the true ARG is not known and must be reconstructed from sequence or genotype data. We therefore repeated our experiments using ARGs reconstructed from the same simulated sequences by Relate [26] in place of the true ARGs generated during simulation. We found, overall, that prediction accuracy and estimates of heritability for the ARG-based methods (SARGENT and tsLMM) were only slightly degraded by inaccuracies in ARG reconstruction (**Fig. 2A**, dashed lines; **Supplementary Fig. S5**). Prediction accuracy was essentially identical at *φ* = 0, but decreased by around 1% at *φ* = 0.2 and by 2–3% at the largest value of *φ* = 0.9, across both heritability levels. The decline in accuracy, however, was more pronounced in the case of low-frequency untyped SNPs (**Supplementary Fig. S4**; see **Discussion**). Nevertheless, even with reconstructed ARGs, SARGENT continued to outperform SNP-only methods at medium to high values of *φ*. We repeated the experiment using the SINGER method [31] in place of Relate, and found that prediction accuracy did not depend strongly on the choice of method (**Supplementary Fig. S6**).

### Genomic prediction across ancestry groups in the presence of untyped causal variants

Portability across ancestry groups remains a critical challenge in genomic prediction, with existing prediction methods exhibiting substantial declines in accuracy when they are trained on one ancestry group and applied to another [59–63]. Because the ARG fully captures the correlation structure of diverse genome sequences, we wondered if ARG-based prediction methods might enable more efficient propagation of information between groups and therefore mitigate deficiencies in cross-ancestry portability.

To evaluate SARGENT and the other methods in this setting, we extended our simulation study to include individuals from several ancestry groups. We simulated ARGs using the three-population out-of-Africa model in stdpopsim, including European (CEU), Han Chinese (CHB), and Yoruba (YRI) groups. In this case, each simulation replicate included 1,500 individuals from two designated populations, including 1,000 from a *source* population and 500 from a distinct *target* population. We then fit the model to the 1,000 individuals from the source population and evaluated accuracy on the 500 individuals from the target population (see **Methods**). Thus, the training and test panels differed systematically in ancestry, and genomic prediction in the test panel is limited by the degree to which it shares either SNPs or ARG branches with the training panel. We considered three pairs of ancestry groups with a range of divergence levels: CEU*→*YRI, YRI*→*CEU, and CEU*→*CHB. For comparison, we also simulated a hypothetical three-way admixed population (ADMIX; composed of 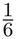African, 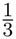 European, and 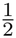 East Asian ancestry; see [64]) and considered transfer from CEU to this group. As in the previous experiments, we simulated traits with both high (*h*^2^ = 0.8) and moderate (*h*^2^ = 0.5) total heritability, assuming a range of contributions of untyped causal variants to heritability (*φ*), and 100 typed and 40 untyped (when *φ >* 0) causal variants (see **Methods**). We again initially assumed that the true ARG is known, and later considered the effect of ARG reconstruction.

Not surprisingly, we found that overall prediction accuracy was considerably reduced in this setting. For example, for a CEU*→*YRI transfer with high heritability, the maximum accuracy was just under *r*^2^ = 0.4, or about half that observed within the CEU population (**Supplementary Fig. S7**). As in the within-population case, prediction accuracy declined steadily with the contributions from untyped variants (*φ*), and this decline was steeper for SNP-based methods than for ARG-based methods. At high values of *φ*, absolute prediction accuracy across methods declined to *r*^2^ *≈* 0.2 or less.

Relative to BSLMM—which is still widely considered to be a gold standard for SNP-based prediction from individual-level data—the previously published ARG- and haplotype-based methods (tsLMM and hapla) clearly underperform in cross-ancestry prediction at low values of *φ*, where most causal variants are present in the genotype matrix (**Fig. 2C, Supplementary Figs. S7&S8**). As *φ* increases, however, these methods gradually close the performance gap, and by values of *φ ≈* 0.58 (*φ*_LD_ *≈* 0.22) in the CEU*→*YRI case, tsLMM exceeds the prediction accuracy of both BSLMM and BayesR. As in the within-population experiments, SARGENT combines the best features of SNP-based and ARG-based methods, matching BayesR at low *φ* and tsLMM at high *φ*, and outperforming both of them at intermediate values of *φ*. Notably, SARGENT outperforms BSLMM by up to *∼*15% at large values of *φ*.

When instead of using the true ARG, we reconstruct it using Relate, we find that accuracy overall is only slightly diminished (**Fig. 2C, Supplementary Fig. S7&S8**, dashed lines). At small values of *φ*, the performance penalty of ARG reconstruction is negligible. At large values of *φ*, however, the ARG-based methods do decline sufficiently that their advantage relative to SNP-based methods becomes marginal. Thus, ARG reconstruction exposes a tension: at large *φ*, the ARG-based methods benefit from representing genealogical branches that lack typed mutations, but those are exactly the branches that are most challenging to resolve when inferring the ARG from genotype or sequence data (see **Discussion**). This result also was largely unchanged by the use of `SINGER` in place of `Relate` (**Supplementary Fig. S6**).

When alternative cross-ancestry transfers are compared, they differ largely in expected ways (**Supplementary Figs. S9 & S10**). Transfers between more recently diverged populations, such as CEU*→*CHB, result in considerably higher prediction accuracy than those between more deeply divergent populations, such as CEU*→*YRI. Similarly high accuracy was obtained when transferring from CEU to the admixed population, which shares a substantial portion of its ancestry (one third) with the source population. Notably, a transfer from the more genetically diverse YRI population to the less diverse CEU population results in substantially higher accuracy than does the reverse transfer. Strikingly, if the training cohort is “spiked” with representatives of the target population (at 10% of training samples), prediction accuracy for held-out samples increases dramatically (e.g., by more than two-fold for CEU*→*YRI at *h*^2^ = 0.8; **Supplementary Fig. S11**), suggesting that broadening representation in biobank projects can have disproportionately large benefits. Nevertheless, across these experiments, the relative performance of SARGENT and the other prediction methods remained similar to what was observed for CEU*→*YRI in **Fig. 2**. In particular, at small *φ*, SARGENT, BayesR, and BSLMM all performed similarly but significantly outperformed tsLMM by leveraging the available typed SNPs, whereas at larger *φ* this advantage was largely eliminated and tsLMM was nearly equivalent to SARGENT, with BayesR and BSLMM slightly behind. In the presence of ARG reconstruction, however (lighter bars in **Supplementary Figs. S9 & S10**), the large-*φ* advantage of the ARG-based methods was diminished as the benefits of the ARG were offset by reconstruction error. It is possible that these advantages can be restored by improved methods for ARG reconstruction, but with current reconstruction methods, the best ARG- and SNP-based methods perform similarly in cross-ancestry prediction across values of *φ* (see **Discussion**).

### ARG-based fine-mapping of untyped causal variants

Because branches in the ARG correspond to particular genomic spans, branch associations potentially carry information about the locations along the genome of untyped causal variants—an idea that emerged early in the genotype-array era [65, 66] but might now be more impactful with the availability of population-scale ARGs. To examine whether SARGENT could help in fine-mapping of untyped variants, we devised a simple score test based on the LMM to evaluate trait associations for each branch in the ARG (**Methods**). This test can be applied in a post-hoc manner to a genomic region of interest, enabling all branches (and by extension, their corresponding genomic intervals) to be scored and ranked after the SARGENT model is fitted to the data.

We tested this strategy on ARGs simulated under conditions similar to those described above (500-kb segments, 1,000 CEU individuals, *h*^2^ = 0.8) but with all heritability carried by low-frequency (MAF 0.5– 1%) untyped variants, so that causal variants tended to have strong association signals and not to be well tagged by typed SNPs. In these experiments, we evaluated the statistical power for detecting a branch or typed SNP whose carriers matched those of the causal variant with *r*^2^ *≥* 0.8 at a fixed family-wise error rate [FWER] of 5%, binning variants by the heritability attributed to each one (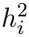 ; **Methods**). We compared the performance of three tests as a function of 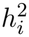 : our ARG-based score test with (1) true and (2) `Relate`-inferred ARGs; and (3) an analogous score test based on typed SNPs only, which depends on tagging for power.

In these experiments, we found that all three tests had weak power at low 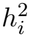, when no causal variant had a strong signal, but steadily gained power as 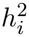 increased, achieving appreciable sensitivity by 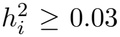 (**Fig. 2D**). In the regime where causal variants were detectable, the test based on the true ARG exhibited roughly twice as much power as the SNP-based test, reaching a sensitivity of 77% when 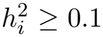 as compared with 34% for the SNP-based test. Errors in ARG reconstruction, however, degraded power noticeably, removing about 70% of the advantage of the ARG-based test at 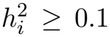 and bringing it even with the SNP-based test at moderate 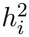 . In a second set of simulations, the untyped causal variants were drawn from common variation instead, so that they were generally well tagged by typed SNPs. As expected, the performance of the SNP-based test improved in this case, but the test based on the true ARG maintained a clear advantage, although this advantage was largely eliminated by ARG reconstruction (**Supplementary Fig. S12**). Particular examples from these simulation studies highlight that the use of the true ARG helps substantially in pinpointing the locations of untyped causal variants, but that genomic resolution and power are reduced when ARGs are reconstructed from sequence data (**Supplementary Fig. S13**). Overall, these results indicate that leveraging branch associations in the ARG can be useful in localizing untyped causal variants, but improvements in ARG inference will be required to realize more decisive advantages over tagging SNPs.

### Allele age explains portability across ancestry groups

Several groups have investigated the question of what accounts for portability across ancestry groups [63, 67–70]. In addition to factors such as limited size and diversity in the training set and differences between populations in linkage disequilibrium (LD), it is clear that differences in minor allele frequency (MAF) play an important role in reducing portability (e.g., [71]). Indeed, in the extreme case where derived alleles that are predictive of a trait in the training set are entirely absent from the target population (and cannot be compensated for by tagging), a loss of accuracy is inevitable.

We hypothesized that the *age* of each derived allele might be more directly informative about portability than the present-day allele frequency in the training population. An important strength of the ARG is that it is highly informative about allele age—far more so than allele frequency alone, which tends to vary over time in an unpredictable manner [25, 26]. Even among variants at appreciable frequency in the training set, only some will have arisen prior to the divergence of the source and target populations, and thus potentially carry transferable information about a trait. By making full use of the ARG, it might be possible to better distinguish older, shared alleles from younger ones specific to the source population, even if they are at similar modern-day frequencies.

To evaluate the relationship between allele age and portability, we first re-analyzed our simulated data on cross-ancestry prediction (**Fig. 2**), focusing on the CEU*→*YRI transfer, two representative values of *φ* (0.10 and 0.58), and cases where the true ARG is known. After fitting the model to each simulated training dataset, we measured the contribution of each individual SNP to predictive accuracy in held-out data by its contribution to the covariance between the predicted and true trait values, normalized so that the sum over all SNPs equaled the overall Pearson’s correlation *r* (see **Methods**). We compared these measurements for CEU*→*YRI with equivalent quantities for held-out CEU samples (CEU*→*CEU), defining portability as the ratio of cross-ancestry to within-ancestry *r* values. We calculated these *r* contributions and their ratios not only for all SNPs but also for groups of SNPs of various ages, using the (parent-node) age of the branch to which each SNP was assigned in the ARG. In this way, the relative portability of SNPs of different ages could be compared, together with the overall portability of trait predictions.

For both choices of *φ*, we found that the SNPs that contributed substantially to prediction accuracy in the within-ancestry (CEU*→*CEU) case spanned a broad range of ages, from about 370 to 78,000 generations (95% CI for pooled data for both values of *φ*) with a median of 7,700 generations (**Fig. 3A**). By contrast, the SNPs that contribute most to cross-ancestry prediction accuracy (CEU*→*YRI) tended to be considerably older, ranging from 1,400 to 86,000 generations (median 13,600). Accordingly, the portability of SNPs rose dramatically with age, increasing from *<*20% at 1,800 generations to close to 100% by 5,600 generations, the assumed time of the CEU/YRI split in the three-population stdpopsim model (**Fig. 3B**). The high portability of alleles that arose in the ancestral population is expected, but interestingly, some younger alleles are also portable, perhaps owing to tagging of older alleles or to migration between populations. We evaluated alternative measures of portability based on the ARG and the full SARGENT model rather than the SNPs alone (see **Methods**) and observed a similar dependency on age (blue curves in **Fig. 3B**). Finally, if the SNPs are stratified by MAF, portability still depends strongly on age within each stratum, indicating that allele age remains highly informative after accounting for frequency (**Fig. 3C**).

**Figure 3:**
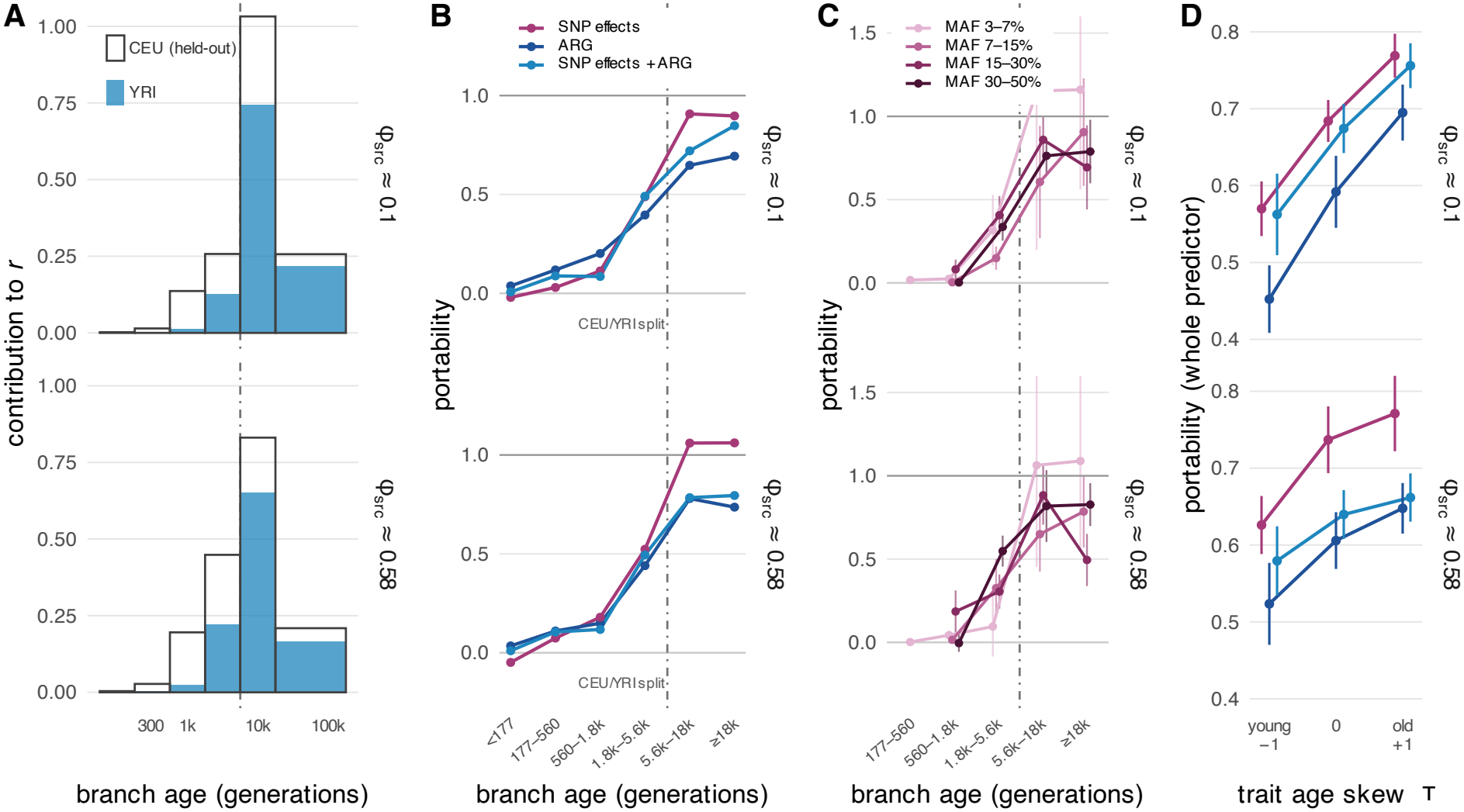
Allele age accounts for portability across ancestry groups (simulated data). **(A)** Contributions to prediction accuracy (measured by Pearson’s *r*; see **Methods**) as a function of the allele ages of individual SNPs. Results are shown for 500 held-out CEU (empty) and YRI (filled in blue) individuals after fitting the model to 1,000 CEU individuals from the same simulations (*L* = 500 kb), and for low (*φ* = 0.10; top) and high (*φ* = 0.58; bottom) rates of untyped variants. Bars are scaled so that sums equal total value of *r* in each case (0.85 and 0.58 at top, 0.63 and 0.45 at bottom). Ages are partitioned into equal bands on a log_10_ scale, with the two largest age classes combined owing to sparse data. Vertical bar represents the simulated CEU/YRI split (5,600 generations). **(B)** Portability as a function of age, measured by the ratio of *r* for YRI to *r* for CEU. Maroon lines are based on SNP data from (A); blue lines represent variance-component estimators for ARG branches or the ARG and SNPs together (**Methods**). **(C)** Portability of SNPs stratified by minor allele frequency (MAF). Strata below 3% are omitted because ratios become highly variable. **(D)** Overall portability for simulated traits whose heritability is skewed toward young (*τ* = *−*1) or old (*τ* = +1) variants (**Methods**). Error bars represent one standard error across replicates (30 for SNPs, 10 for ARG-based predictors).

To see whether the relationship with allele age could further explain the overall portability of a trait, we extended our simulator to allow for a parameter, *τ*, that causes the SNP-specific contributions to a trait to skew toward older (*τ >* 0) or younger (*τ <* 0) SNPs. This extension simply rescales the effect size initially assigned to each causal SNP *j* by a factor of 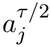, where *a*_*j*_ is SNP *j*’s allele age in generations (see **Methods**), allowing the age distribution to be tuned by the degree of departure from a baseline of *τ* = 0. We then simulated an “old” trait (with *τ* = +1) and a “young” trait (with *τ* = *−*1) and compared them with a trait from our previous simulations (with *τ* = 0) in terms of how portable they were in CEU*→*YRI cross-ancestry prediction. We found, indeed, that portability increased monotonically with the age skew of the trait, with the young trait showing the poorest portability and the old trait exhibiting improvements in portability of as much as 24% (for *φ* = 0.10) and 15% (for *φ* = 0.58) (**Fig. 3D**). Together these analyses demonstrate that portability of genomic prediction accuracy across ancestries depends strongly on how heritability is distributed relative to allele age, and that age provides substantial information about portability beyond allele frequency alone.

### Estimation of the allele age spectrum for a complex trait

As shown in the previous section, complex traits can plausibly differ in the age distributions of their contributing variants, with implications for portability across ancestry groups. These differences will also have other downstream implications, for example, on statistical power for detecting associations, measuring heritability, or characterizing polygenicity, as well as on the overall accuracy of genomic prediction. In real traits, systematic differences of this kind can result from selection or other evolutionary forces (see **Discussion**).

Because the ARG provides information both about genetic association and allele age, we wondered if it would be possible to adapt SARGENT to provide a direct characterization of an “allele age spectrum” (AAS) associated with a given trait, representing the full age distribution of genetic contributions to the trait. To see whether the AAS could be recovered from the ARG and the trait values alone, we re-analyzed the simulated data sets described in **Fig. 3D**, representing traits skewed toward young and old alleles. We developed a simple REML-based variance-component estimation strategy to measure the relative contributions to heritability of branches of various ages (see **Methods**), and used the resulting distributions as estimates of the AAS for the simulated young and old traits. We found that these estimated AAS closely matched the true distributions and were clearly distinct for the two simulated traits (**Fig. 4A**). Notably, both estimated AAS were markedly shifted toward older alleles relative to the genome-wide distribution of all segregating SNPs (gray background), which is dominated by young, rare variants that explain little of the heritability. It is worth emphasizing that, while the AAS is straightforward to obtain using ARG-based models such as SARGENT, it is not accessible from standard statistical genetic analyses of SNP data, which typically have access only to allele frequencies, and not to allele ages.

**Figure 4:**
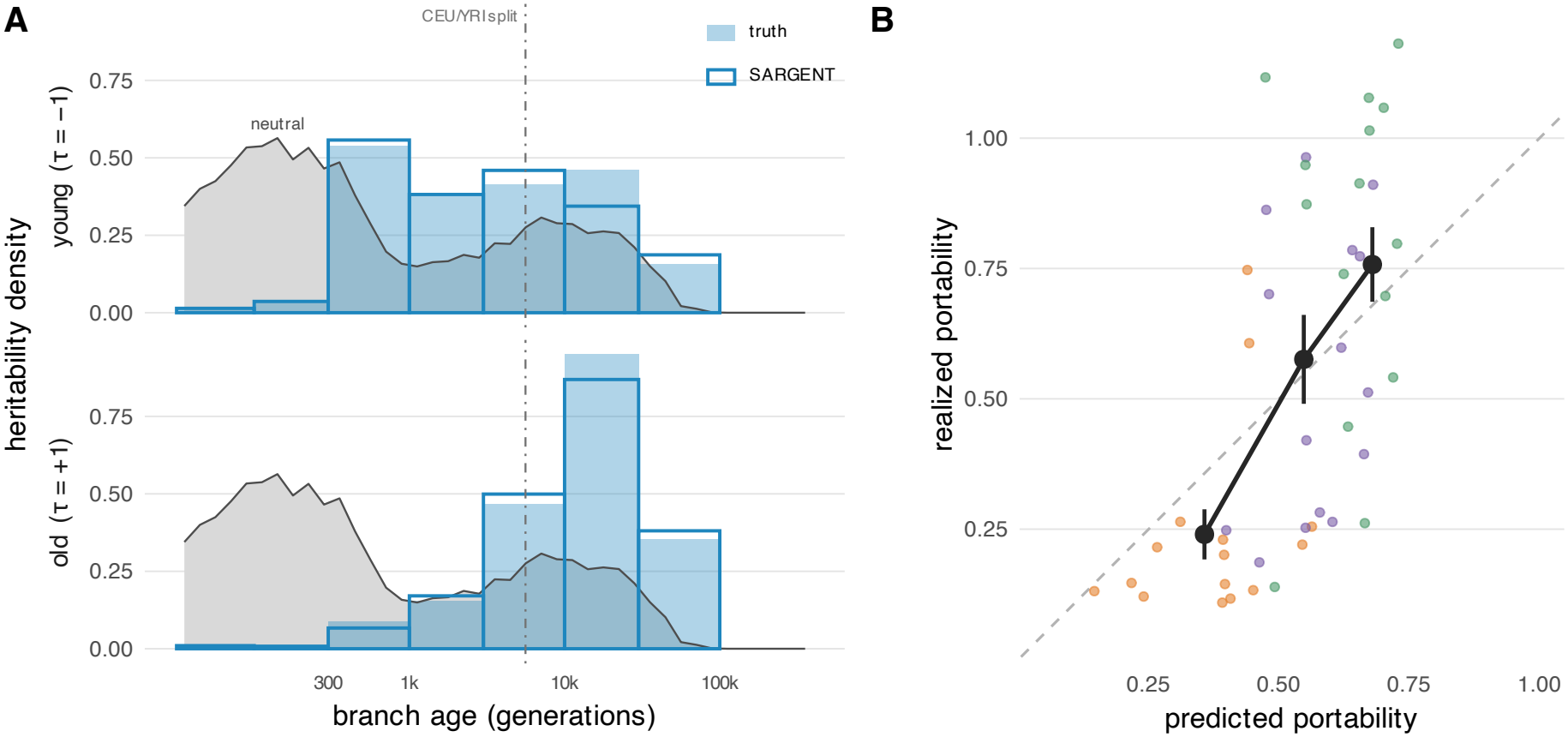
The allele age spectrum (simulated data). **(A)** Distributions of contributions to the heritability of a trait by allele age for the simulated truth (solid light blue) and the estimates from SARGENT (dark blue outline). Results are for 10 replicates of 1,000 simulated CEU individuals (*L* = 500 kb) with high heritability (*h*^2^ = 0.8) and moderately high rates of untyped variants (*φ* = 0.5). Distributions are shown for a young-skewed trait (*τ* = *−*1; top) and an old-skewed trait (*τ* = +1; bottom). For comparison, the distribution of the ages of all typed SNPs is shown in gray (same in both plots). The age of each SNP or branch is approximated using the midpoint of the associated branch in the ARG. Dashed line marks the out-of-Africa split. **(B)** Predicted versus realized CEU*→*YRI portability (1000 training samples, 500 test samples) for 45 simulated datasets (15 each with *τ* ∈ *{−*1, 0, +1*}*). Predicted portability is based on values estimated for each age bin from disjoint data. Individual points are faintly colored by *τ* (*τ* = *−*1 orange, *τ* = 0 purple, *τ* = +1 green). Dark points are the mean realized portability *±* SE in terciles of predicted values. Dashed line, *y* = *x*.

Because allele age is a major determinant of cross-ancestry portability, the AAS leads naturally to a measure of predicted portability. We developed such a predictor by separately estimating the portability of variants in each age stratum for a given transfer, then predicting overall portability as a mixture across strata (see **Methods**). When we compare resulting predicted with realized portabilities for the CEU*→*YRI transfer using our simulated ARGs and traits, we find that the prediction accuracy is reasonably good (*r* = 0.6, RMSE = 0.28), although the predicted values do exhibit some range compression compared to the truth (slope = 1.4; **Fig. 4B**). Overall, we find that the AAS is an informative summary of the age distribution of heritable variation of a complex trait, it can be estimated accurately from primary data under the SARGENT model, and it can be used to predict portability across populations with reasonable accuracy.

### Analysis of genome-scale data

While promising, our simulation-based results are generally based on genomic segments of only 500 kb containing 100–140 causal variants. Real GWAS-scale datasets are larger by orders of magnitude, including millions of SNPs, and, for many traits, many thousands of causal variants. Thus, real data requires prediction methods that scale in both computational and statistical terms—that is, methods fast enough to process millions of variants and sufficiently sensitive to detect diffuse signals for trait association across the entire human genome.

To evaluate how SARGENT would scale to genome-wide applications, we first simulated datasets consisting of *∼*10,000 diploid individuals and complete genomes of 2.9 Gb, including *∼*78 M segregating sites and 1.05 M typed SNPs (modeled on HapMap3; see **Methods** and **Supplementary Table S2**). This size of *∼*10,000 individuals is small by modern GWAS standards but near the upper limit of what is practical for ARG reconstruction with most current methods. As in our previous experiments, we simulated traits at high (*h*^2^ = 0.8) and moderate (*h*^2^ = 0.5) heritability. In this case, we simulated representatives of European (EUR), African (AFR), and American (AMR) populations (*∼*3,300–3,400 individuals each) using the four-population American-admixture model (`AmericanAdmixture_4B18`) [64] implemented in `stdpopsim` [53]. We assumed a highly polygenic architecture, with *∼*2% of common SNPs (MAF *p >* 0.01) having nonzero effect sizes, and effect variance again proportional to [2*p*(1 *− p*)]^*α*^ with *α* = *−*0.4 (see **Methods**). We then applied SARGENT together with BSLMM, BayesR, GCTA, and hapla to these simulated data, considering predictions within and between ancestry groups, as in our smaller-scale experiments, and conditioning on the true ARGs from the simulations. Owing to the constraint on the total of *∼*10,000 individuals, cross-ancestry experiments used disjoint training and testing sets of *∼*3,300–3,400 individuals each. The within-ancestry experiments were further constrained to a total of *∼*3,400, which were divided into a training set of *∼*2,700 and a held-out test set of only *∼*700 individuals (details in **Supplementary Table S3**). For comparison, we also included SARGENT-A and SARGENT-S in these experiments.

Not surprisingly, we found that all of the individual-level predictors performed fairly poorly in this setting (**Supplementary Fig. S14A&B**), with *r*^2^ values of at most *∼*0.06 at *h*^2^ = 0.8 and *∼*0.045 at *h*^2^ = 0.5. Evidently, with these highly polygenic traits and limited sample sizes, the genome-wide signal for trait association is simply too weak to be distinguished effectively from the background. We did find, however, that SARGENT and SARGENT-A performed best among the individual-level methods in nearly every comparison, with *r*^2^ values at the upper limits of *∼*0.06 and *∼*0.045, respectively. SARGENT-A performed similarly to SARGENT, suggesting that most of the signal was coming from the ARG rather than from individual typed SNPs, as might be expected with an infinitesimal-like genetic architecture. As in the smaller scale experiments, SARGENT-S performed similarly to BSLMM and BayesR. Notably, even with only *∼*3,000 individuals per run, most of these methods were fairly compute intensive, with execution times ranging from a few hours to more than half a day.

Several genomic prediction methods have addressed the problem of scalability using modeling strategies that rely on summary statistics from large GWAS datasets rather than directly considering individual-level data [23, 49, 72–75]. This approach depends on certain approximations—chiefly, that per-marker effects and externally estimated correlations among markers together suffice in place of the original data—but it has the crucial benefit of allowing information about trait association to be extracted from arbitrarily large panels at a computational cost that scales with the number of markers but not the number of individuals. We therefore adapted SARGENT to consider an external set of GWAS summary statistics for a subset of SNPs, together with an externally supplied matrix of linkage disequilibrium among those SNPs. This extension of the method, called SARGENT-G (for SARGENT-GWAS), uses the same model as the individual-level version of SARGENT, including the same BayesR-like prior, but it extends the likelihood function with a second component based on GWAS summary statistics (see **Methods**), of the form introduced by Zhu and Stephens [73] and used in SBayesR [23]. The two likelihood components are conditionally independent given the effect sizes, so that SARGENT-G combines both sources of information for SNPs included in the GWAS, but relies on the individual-level data alone for the remaining SNPs. SARGENT-G reduces to the standard SARGENT model when no summary statistics are supplied.

To test SARGENT-G, we carried out a second set of genome-wide simulations where we generated not only individual-level data for *∼*10,000 individuals from the EUR, AFR, and AMR populations, as above, but also matched GWAS-type data for 100,000 additional individuals of European ancestry. The total number of segregating sites across both datasets was 103 M, while the number of typed SNPs remained 1.05 M, again modeled on HapMap3 (**Supplementary Table S2**). These typed SNPs were shared by both datasets, and both were generated from the same causal variants and effects (see **Methods**). In a preprocessing step, we reduced the larger panel to summary statistics (marginal effect estimates and standard errors) and an LD matrix, then discarded the raw data. We then applied SARGENT-G to the individual-level dataset together with the GWAS summary statistics and LD matrix. For comparison, we also analyzed the GWAS data alone using two leading summary-statistic-based predictors, LDpred2 [49] and SBayesR [23], as well as using a simple polygenic score (GWAS C+T) obtained by clumping and thresholding the simulated GWAS dataset [76]. We found that all methods exhibited substantially improved performance on this more informative dataset, with within-population *r*^2^ values rising to *∼*0.5 and *∼*0.25 at high and moderate heritability, respectively (**Supplementary Fig. S14C&D**). The cross-ancestry accuracies ranged from *r*^2^ *≈* 0.10 to *r*^2^ *≈* 0.42 depending on the transfer and heritability level. SARGENT-G, LDpred2, and SBayesR all performed similarly on these data, with only minor differences across experiments. Not surprisingly, the simpler GWAS C+T method exhibited substantially reduced accuracy.

Encouraged by these results, we applied SARGENT-G, LDpred2, and SBayesR to data for several human traits from All of Us [77, 78], using summary statistics obtained from the UK Biobank, the Genetic Investigation of ANthropometric Traits (GIANT) Consortium, and the Global Lipids Genetics Consortium (GLGC) [22, 79, 80]—all European-ancestry-dominated GWAS that did not overlap with All of Us (**Supplementary Table S4A**). We used data for traits having a range of heritability levels, including height, total bilirubin, HDL and LDL cholesterol, alkaline phosphatase, and mean platelet volume. For prediction within the EUR group, we randomly divided the EUR individuals into training (80%) and test (20%) sets, whereas for prediction across groups, we trained on all EUR individuals and tested on all AFR or AMR individuals (**Supplementary Table S3**). Phenotypes were adjusted for age and sex, with the adjustment fitted in the training individuals only (see **Methods**). As a baseline, we also evaluated scores for the same traits based on published polygenic score weights [69, 79, 80], which were applied to the All of Us individuals without retraining (GWAS PRS; full details in **Supplementary Table S4B**). To allow application of SARGENT-G, we first reconstructed ARGs using complete genome sequence data for *∼*10,000 individuals drawn from similar ancestry groups as in our simulations (EUR, AFR, and AMR; **Supplementary Table S3**), using tsinfer [27] rather than `Relate` in this case because of its improved scalability, and dating the inferred ARGs with `tsdate` [81]. ARG reconstruction used all *∼*10,000 individuals, including those later held out for testing, as in our simulation experiments.

As with the simulated data, we found that, across all traits, SARGENT-G offered similar performance to LDpred2 and SBayesR and was generally more accurate than the baseline GWAS PRS predictions (**Fig. 5A–C**; **Supplementary Fig. S15**). In addition, prediction accuracy for height within EUR, at *r*^2^ = 0.38, was similar to previously reported values. For example, LDpred2 scores trained in the UK Biobank also explained *∼*38% of the variance in held-out UK individuals [69], whereas a substantially larger meta-analysis achieved *∼*45% in European-ancestry individuals [79]. Similarly, LDpred2 scores based on the UK Biobank explained 0.36, 0.20, 0.21, and 0.35 of the variance in total bilirubin, HDL cholesterol, alkaline phosphatase, and mean platelet volume, respectively, among UK individuals [69, 82], compared with our SARGENT-G estimates of 0.31, 0.22, 0.18, and 0.14. Notably, All of Us heritability estimates tend to be lower than those based on UK Biobank, possibly owing to heterogeneity in phenotype definitions across clinical records [63, 83], which could particularly impact laboratory traits sensitive to measurement platforms such as mean platelet volume. As expected, accuracy generally dropped markedly when training and testing samples were drawn from different ancestry groups, with EUR*→*AMR performing better than EUR*→*AFR (see, e.g., [83]). In these cases, our All of Us estimates were also generally similar to published estimates. For example, when applied to individuals of African ancestry, UK Biobank-based LDpred2 *r*^2^ values fell to 0.07–0.10 for height (compared with SARGENT-G’s 0.11), 0.23–0.25 for total bilirubin (0.14), 0.06–0.08 for HDL cholesterol (0.07), 0.05–0.07 for alkaline phosphatase (0.07), and 0.09–0.10 for mean platelet volume (0.05). Similarly, predictors based on the genome-wide significant SNPs of ref. [79] dropped to *r*^2^ values of 0.06–0.11 when applied to individuals of African ancestry (comparable to SARGENT-G).

**Figure 5:**
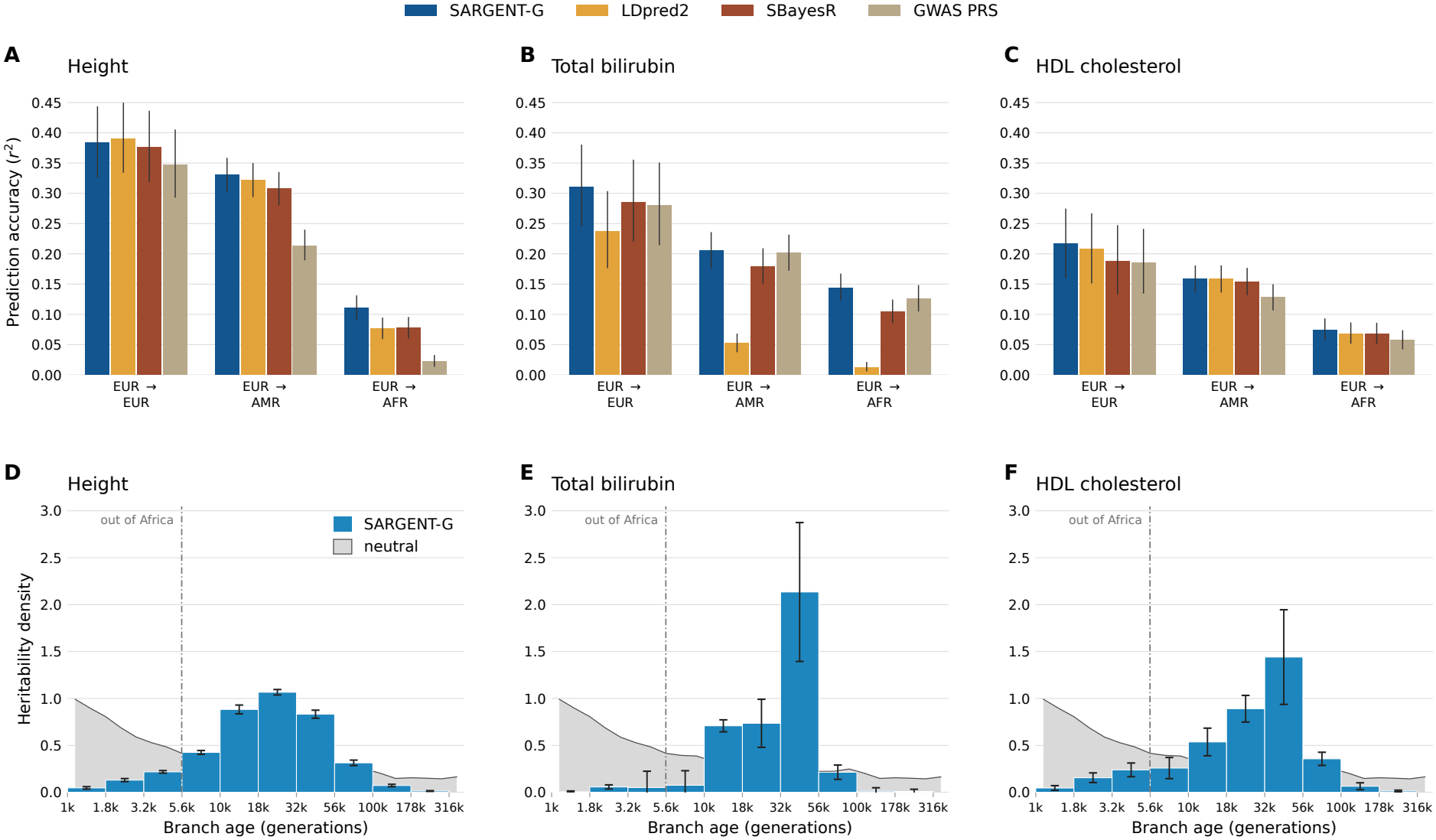
Prediction accuracy and the allele age spectrum (All of Us data). **(A–C)** Held-out prediction accuracy (*r*^2^) for height, total bilirubin, and HDL cholesterol within the European-ancestry group (EUR*→*EUR) and across ancestry groups (EUR*→*AMR, EUR*→*AFR). Results are shown for SARGENT with GWAS summary statistics (SARGENT-G) and for LDpred2, SBayesR, and published polygenic score weights (GWAS PRS; see text). Error bars represent 95% bootstrap confidence intervals. **(D–F)** Allele age spectra for height, total bilirubin, and HDL cholesterol, measuring contributions to heritability by allele age. Error bars represent leave-one-chromosome-out standard errors. Gray area, neutral expectation from the genome-wide distribution of the ages of segregating sites.

Finally, we estimated AAS for several traits from All of Us data, adapting our previous methods to accommodate the larger scale and less predictable nature of real data. In particular, we omitted the youngest age bands, for which there was little signal, we estimated error bars using a leave-one-chromosome-out strategy, and we focused on SNPs only in our variance component estimation, because the random-effects component of the AAS was unstable in this setting. With these changes, we were able to obtain genome-wide AAS for height, total bilirubin, and HDL cholesterol (**Fig. 5D–F**). Interestingly, the AAS for height showed a clear shift toward contributions from younger alleles (weighted median: 21,192 generations) as compared with total bilirubin and HDL cholesterol (32,299 and 28,954 generations, respectively), possibly reflecting directional or stabilizing selection on height [57,84,85]. Not surprisingly, a measure of the effective number of contributing 100 kb windows (*N*_poly_; see **Methods**) indicated that height was highly polygenic, with *N*_poly_ *≈* 2,200 and no window explaining more than 0.5% of the predicted variance. By contrast, the AAS for total bilirubin showed a pronounced peak at *∼*32,000–56,000 generations, which was driven by a single locus of large effect (*UGT1A1*) on chromosome 2 [86, 87]. Indeed, when chromosome 2 is omitted from the analysis, this peak disappears (**Supplementary Fig. S16**). Accordingly, total bilirubin was the least polygenic of the three traits, with *N*_poly_ = 2.4 and the 100-kb window containing *UGT1A1* explaining 65% of the variance. HDL cholesterol showed an intermediate degree of polygenicity, with *N*_poly_ = 37.3. An analysis of *N*_poly_ by age band indicated that the peak for total bilirubin had *N*_poly_ = 1.5, whereas every height band fell between 125 and 1,721 (**Supplementary Fig. S17**).

These results are preliminary and more work will be needed to fully understand the age-related contributions to these and other traits. Nevertheless, our initial analysis suggests that the AAS offers a promising new perspective on the genetic architecture of complex traits, with the potential to yield new evolutionary and biological insights (see **Discussion**).

## Discussion

In this article, we have introduced *SARGENT* (*S*parse *ARG*-based *EN*coding of *T*raits), a new statistical modeling framework for complex traits that unifies an ARG-based linear mixed model (ARG-LMM) [29, 33–37] with sparse Bayesian regression for genotyped SNPs [38–41]. Like BSLMM [42], SARGENT interpolates between the oligogenic sparse-regression and infinitesimal LMM paradigms in a data-driven, Bayesian manner. Unlike BSLMM, however, it makes full use of the evolutionary information in a pre-estimated ARG. We have shown here that SARGENT and other ARG-based methods, such as tsLMM [37], can have significant advantages over standard SNP-based methods in genomic prediction, both within and between ancestry groups, when the heritability of a trait derives in large part from untyped variants. At the same time, SARGENT’s hybrid structure allows it to match the performance of the best SNP-based methods when all causal variants are typed. In the intermediate range, when both typed and untyped variants make substantial contributions to heritability, SARGENT outperforms both existing SNP-based and ARG-based methods. We also showed that SARGENT can be useful in fine-mapping by localizing the signal for untyped variants even when they are poorly tagged by typed SNPs, provided the ARG is sufficiently accurate (**Fig. 2D**). SARGENT is open-source software implemented in C and makes use of tskit [88] for efficient manipulation of tree-sequence representations of ARGs (see **Methods**).

Our empirical results are consistent with the theoretical expectation that ARG-based methods will offer advantages over SNP-based methods in genomic prediction only when at least some causal variants are missing from the genotype matrix. This observation derives from the fundamental property that the phenotype is conditionally independent of the underlying genealogies given the causal genotypes, so that the ARG contains additional phenotypic information only when some causal variants have not been assayed. Nevertheless, the advantages of considering the ARG can be appreciable when the fraction of heritability attributed to such untyped variants becomes large, with relative increases in *r*^2^ compared with SNP-based methods of as much as *∼*5% within and *∼*15% across ancestry groups (**Fig. 2A&C**), increasing even further when causal variants are poorly tagged (**Supplementary Fig. S4**).

The practical value of SARGENT in genomic prediction, therefore, depends on how much “missing heritability” in real data is attributable to untyped causal variants. It is widely believed that variants that are intractable to standard genotyping and sequencing methods—such as copy number and other structural variants (SVs), and tandem repeats such as STRs and VNTRs—make important contributions to many traits. Indeed, such variants underlie some of the strongest known common-variant associations in human genetics, including complex copy-number variation at *C4* in schizophrenia [89] and VNTRs at *LPA, ACAN, TMCO1*, and *EIF3H* [90, 91]. A recent analysis of *∼*50,000 imputed SVs for UK Biobank samples, based on *∼*500 haplotype-resolved assemblies, estimated that SVs contributed at least 4.7% of the common genetic variation for complex traits, on average, after accounting for tagging from SNPs [92]. By combining empirical data with simulations, the authors further estimated that the causal contribution of SVs was *∼*8%. The estimated contributions varied considerably by trait, with some serum biomarkers—such as total and direct bilirubin, and lipoprotein(a)—yielding contributions to common variation in excess of 10%. Another recent study suggested that SVs accounted for an average of 10.1% of heritability in 31 SV-enriched traits [93]. Additional studies have suggested that SVs and STRs account for *∼*4–8% of eQTL and GWAS signals, respectively [94, 95], and that expression-associated STRs contribute *∼*10–15% of the *cis*-heritability of gene expression mediated by common variants [96] (see also [97] for a striking example in tomato). Many of these estimates may be conservative because they are driven by common variants that can be reliably imputed. Overall, it seems plausible that untyped variants account for at least *∼*10–15% of the heritability of many complex traits. If so, real datasets could easily reside near the middle of the range we considered in **Supplementary Fig. S4**, where ARG-based methods showed performance improvements over SNP-based methods of as much as *∼*15%.

We tested SARGENT empirically by applying it to genome-wide data from All of Us for six human traits with various levels of heritability. This analysis immediately revealed that the strategy of analyzing individual-level data with explicit ARG inference was not practical at scale, so we adapted our model to make use of auxiliary GWAS summary statistics together with moderately large ARGs, genotype matrices, and phenotypes (including up to *∼*10,000 individuals). Our GWAS-augmented method, SARGENT-G, displayed prediction performance in held-out data that was comparable to that of two leading summary-statistic-based methods, LDpred2 and SBayesR, and on par with recent reports for other biobanks [69, 79, 82]. Thus, SARGENT-G appears to be competitive with leading summary-statistic methods, but—despite its use of the additional information in the ARG—not yet significantly better. At this stage, it remains unclear what are the dominant factors that prevent SARGENT-G from demonstrating a more decisive advantage over methods that operate on summary statistics alone, but they likely include some combination of errors in ARG inference, limited contributions from untyped variants, and challenges in the SARGENT-G model in balancing the signals from unequally sized GWAS and individual-level datasets. Notably, a version of SARGENT-G that used SNPs and GWAS data only performed nearly as well as the full model, suggesting that once summary statistics are included in the model, the ARG makes limited contributions. Additional work will be required to identify and address these limitations, but we remain optimistic that ARG-based methods can eventually be adapted to achieve clear performance improvements in genomic prediction.

Notably, we did not compare SARGENT-G with methods explicitly designed for multi-ancestry prediction, such as PRS-CSx [98] or CT-SLEB [83], because these methods require GWAS data from target as well as source ancestry groups. We focused instead on a setting in which all phenotypic information came from European-ancestry individuals. Furthermore, the gains from such methods appear to derive mainly from the non-European training data rather than from the models themselves [63]. An extension of SARGENT-G to summary statistics from multiple ancestry groups would be a natural topic for future work.

We showed in our simulations that, by considering the ARG, SARGENT not only leverages untyped variants in genomic prediction, but it also has the ability to localize the signal from such variants along the genome (**Fig. 2D**). Nevertheless, we found that it was difficult in this framework to take full advantage of trait associations with specific ARG branches. We experimented with model extensions that directly accommodated heterogeneity in the ARG along the genome, such as by allowing for free weight parameters (with sparsity penalties) for individual branches or local trees. These strategies, however, tended to increase computational cost without appreciably improving prediction or localization, owing to large numbers of free parameters and collinearity of the local covariance matrices, and we ultimately abandoned them for a simple span-weighted eGRM. In general, while the Gaussian ARG-LMM framework [12, 29, 33, 34] elegantly captures the correlation structure of the full ARG, the assumed infinitesimal prior can evidently “wash away” the signal associated with individual branches. As a consequence, large effects tend to be imperfectly absorbed by the SNP component of the model, with the ARG portion capturing a more diffuse genealogical signal from across the genome. This mismatch with the infinitesimal prior may help to explain the declining prediction accuracy we observe with increasing prevalence of larger-effect structural variants, as contrasted with the robust accuracy of ARG-based methods when only SNP density is altered (**Supplementary Fig. S3**). More work will be needed to find ways of resolving this tension between the sparse-regression model for fixed effects and the LMM for random effects, with the goal of better leveraging untyped variants of large effect in prediction and localization.

Beyond genomic prediction and localization, we showed that ARG-based models can also be used in characterizing the temporal dimension of complex traits. The information about time derives naturally from the allele ages of associated SNPs or branches in the ARG, but cannot easily be obtained through standard analyses of genotype matrices. We first showed that allele age is highly informative about the problem of cross-ancestry portability. In particular, the SNPs and ARG branches that contribute most to portability are clearly enriched for older allele ages relative to the full set that is predictive of a trait. Moreover, allele age is considerably more informative than MAF alone, suggesting that age is the critical variable determining portability and MAF is primarily a noisy indicator of age. Finally, this age effect not only explains which SNPs or ARG branches contribute most to portability for a given trait, but differences in age distributions can cause one trait to be substantially more portable than another, with old-skewed traits transferring between ancestry groups far more readily than young-skewed traits. This effect is sufficiently strong that it can be used to predict the degree of portability for a given trait with reasonable accuracy based on an ARG. These results help to explain why certain traits and certain cross-ancestry transfers exhibit much higher portability than others [59, 68, 69, 71].

This relationship between allele age and portability led us to devise methods to estimate a full “allele age spectrum” (AAS) for a given trait and ARG. The AAS represents the age distribution of the genetic contributions to a trait, reflecting the estimated ages of associated SNPs or ARG branches. In simulations, we found that a variance-component estimation approach allowed the true AAS to be reconstructed with high accuracy, potentially allowing comparison of AAS for real traits based on reconstructed ARGs. One major reason for differences between AAS would be differential influences from selection—for example, a shift toward younger alleles from directional or stabilizing selection [99], or a shift toward older alleles from balancing selection. Such differences could also arise, however, from other evolutionary forces, such as environmental changes that reshape the genotype-phenotype map, temporal variation in mutational input, or demographic perturbations such as introgression. We made an initial attempt at estimating AAS for three real traits—height, total bilirubin, and HDL cholesterol—and did observe fairly striking differences among them. In particular, the AAS for height exhibited a clear shift toward contributions from younger alleles, possibly owing to selection, and total bilirubin showed a pronounced peak from a large-effect locus (*UGT1A1*) on chromosome 2. Additional work will be needed to ensure AAS estimates replicate across datasets and are robust to errors in ARG branch-length estimation, as well as to understand their evolutionary implications. A natural extension would be to adapt SARGENT to model polygenic selection directly, either using summary statistics analogous to the singleton density score (SDS) [84] or a full likelihood method similar to PALM [100].

Our initial simulation experiments assumed the true ARG is known, which is clearly unrealistic, so we also performed experiments based on ARGs reconstructed from the available genotype matrix. In these experiments, SARGENT and other ARG-based methods only declined slightly in performance, with little sensitivity to the reconstruction method (**Supplementary Fig. S6**). The likely reason for this insensitivity is that the largest covariance terms in the eGRM, corresponding to the shortest evolutionary distances in the ARG, are also the easiest ones to recover from sequence data. By contrast, the aspects of the ARG that are most difficult to reconstruct—such as deep branching orders or large pairwise distances—tend to correspond to minor terms in the eGRM with weak effects on prediction performance. Still, in the presence of large numbers of untyped variants, errors in ARG reconstruction sufficiently degrade the performance of ARG-based methods to eliminate much of their advantage over SNP-based methods (**Fig. 2C**; **Supplementary Fig. S7B**). This observation suggests a quandary: the primary benefit of ARG-based methods is in capturing branches absent from typed SNPs, but those are the same branches that are most difficult to reconstruct from incomplete data. Interestingly, however, this problem was much less apparent in our simulation experiments with low-frequency structural variants (**Supplementary Fig. S4**), where more information about the branches in question seems to be available from flanking sites. Thus, the effectiveness of ARG-based models likely depends on the specific nature of untyped variants, e.g., their ages, allele frequencies, and whether or not they exhibit allelic heterogeneity. Overall, there are many opportunities for additional work in the emerging area of ARG-based analysis of complex traits, and we anticipate a great deal of progress in this field in the imminent future.

## Methods

### The SARGENT model

Let **y** ∈ ℝ^*n*^ be a vector of phenotypes for *n* diploid individuals and **X** ∈ ℝ^*n×p*^ a matrix of genotypes at *p* typed variants. SARGENT assumes a linear mixed model,

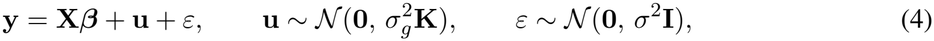

where ***β*** ∈ ℝ^*p*^ is a vector of fixed effects, **u** ∈ ℝ^*n*^ is a vector of random effects with covariance given by the *n × n* kinship matrix **K** and a scalar variance component 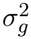, and *ε* captures nongenetic contributions. After marginalizing over **u**, the distribution of **y** is Gaussian with mean **X*β*** and covariance,

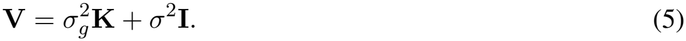

The phenotype is mean-centered before fitting, so the model has no intercept.

Each individual’s genotype at variant *j* is defined by its number of derived alleles, 0, 1 or 2. Each column of **X** is then centered and scaled to unit variance, so that 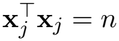 and *β*_*j*_ is expressed in phenotypic units per standard deviation of genotype. The allele frequencies used for standardization are computed over all sampled individuals, including training and testing sets.

### Fixed effects

Following the BayesR family of models [23, 47, 50], SARGENT assigns a finite Gaussian mixture prior to each typed-SNP effect,

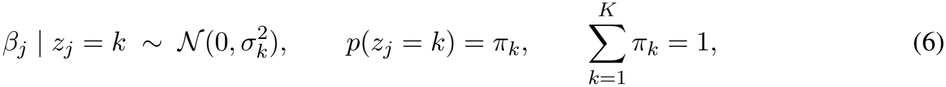

where *z*_*j*_ is a latent indicator for the mixture component at SNP *j*. Throughout this study, we use *K* = 4 components: a null component with 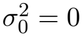 and three non-null components with 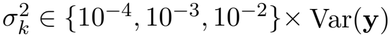 [47]. As in previous work, the component variances are treated as fixed hyperparameters and only the mixture weights *{π*_*k*_*}* are estimated, which allows the *β*_*j*_ values to be marginalized rather than estimated as free parameters.

### Random effects

The kinship or genetic relatedness matrix (GRM) **K** (equation 4) is derived from an ancestral recombination graph (ARG) *G*. The ARG partitions the genome into *S* nonrecombining segments corresponding to local trees 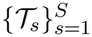 having genomic spans *{l*_*s*_*}* [12, 29, 33–35]. Assuming that contributions to a polygenic trait accumulate along the branches of a tree by a Brownian-motion diffusion process [8, 9], the covariance between two haplotypes arising from a local tree *T*_*s*_ is proportional to the length of their shared branches, that is, to the total branch length from the root of the tree to their most recent common ancestor. For diploid individuals *i* and *i*^*′*^ we average over the corresponding four haplotype pairs, so that the local matrix **G**_*s*_ has entries,

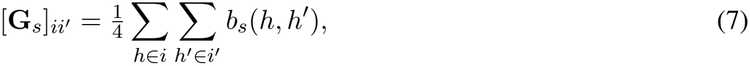

where *b*_*s*_(*h, h*^*′*^) is the shared branch length between haplotypes *h* and *h*^*′*^ in *T*_*s*_. As in previous ARG-LMMs [33, 37], we weight each local matrix by its span and define the expected GRM (eGRM) as,

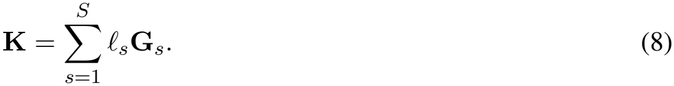

Before fitting the model, **K** is double-centered, **K** ↦ **HKH** with **H** = **I** *−* **11**^⊤^*/n*, and rescaled so that its mean diagonal is one. Centering removes a constant offset reflecting shared deep branches in the tree, which, if left in place, is absorbed into 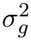 and inflates estimates of heritability. When making predictions for held-out individuals, the same row, column and grand means are applied to the cross-covariance block, so that the two blocks remain on a common scale.

Notably, the full SARGENT model (equation 4) approximately reduces to previously published models when either the random or fixed effects are omitted. If the random effects are omitted (e.g., by setting 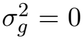), SARGENT reduces to a sparse typed-SNP regression model closely related to BayesR, which we denote SARGENT-S. If instead the fixed effects are omitted (e.g., by setting ***β*** = **0**), SARGENT reduces to a span-weighted ARG-LMM closely related to tsLMM, which we denote SARGENT-A. We used these relationships to verify that our inference algorithms and software implementation were correct (**Supplementary Fig. S1**). SARGENT also supports a generalization in which each local tree receives its own weight, 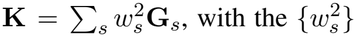 estimated under a discrete mixture prior. This variant is described in the **Supplementary Methods** but was not used for the results reported here.

### Joint inference of fixed and random effects

One complication with the model is that the fixed and random effects can compete to explain the same associations. In particular, because each typed variant arises from a mutation on a branch of the ARG, its association with a trait **y** can generally be explained through either **X*β*** or **u**. In principle, one could estimate ***β*** first and then fit **u** to the residual 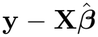, so that the typed SNPs explain as much as possible of the phenotypic variance and the ARG is only invoked to account for the remainder. In practice, however, this sequential strategy tends to drive the ARG-based variance component 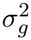 toward zero, even in cases where the ARG alone predicts better than the typed variants alone.

Instead, we found that it was more effective to estimate the fixed and random effects jointly, using a stochastic EM algorithm. In the stochastic E-step, ***β*** is updated by one sweep of a Gibbs sampler over the typed variants, holding the variance components fixed. In particular, each *β*_*j*_ is sampled coordinate-wise from its full conditional distribution under the mixture prior of equation 6, together with its component indicator *z*_*j*_ (stochastic search variable selection), and the mixture weights *{π*_*k*_*}* are updated from the sampled indicators. In the M-step, 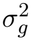 and *σ*^2^ are updated by REML based on the current residual, **r** = **y** *−* **X*β***. Posterior means E[*β*_*j*_] are accumulated over post-burn-in sweeps. Convergence is declared when the relative change in *σ*^2^ between successive iterations falls below 10^*−*3^. The variance components are computed by Polyak–Ruppert averaging over iterations following convergence.

SARGENT alternatively supports updates to ***β*** by mean-field variational inference rather than Gibbs sampling (e.g., [40, 51, 101]). The variational algorithm, however, resulted in slightly reduced accuracy in our benchmarks, so all results reported here use the slower but more accurate Gibbs sampler. The variational updates are provided in the **Supplementary Methods**.

### Efficient computation on tree sequences

Both updates depend on the *n × n* matrices **K** and **V**^*−*1^, which become prohibitive to manipulate explicitly as *n* becomes large. Instead, SARGENT operates directly on the compact tree-sequence encoding of the ARG through the `tskit` library [88].

The key operation for these calculations is the matrix-vector product **G**_*s*_**z** for a single local tree, which can be evaluated in time linear in the number of nodes by two traversals of *T*_*s*_ [35, 37]. Specifically, a post-order pass accumulates, at each node *u*, the sum *S*[*u*] of **z** over the haplotypes below *u*, with each individual’s entry split evenly between its two haplotypes. A pre-order pass then accumulates acc[*u*] = acc[pa(*u*)] + *l*_*u*_*S*[*u*], where *l*_*u*_ is the length of the branch above *u*, and the result for individual *i* is the sum of acc over its two haplotypes. Finally, we sum over trees to obtain **Kz**, and hence **Vz**, at a cost linear in the total number of nodes in the tree sequence. Consecutive local trees in a tree sequence differ by only a few edges, so we update *S*[*u*] and the branch lengths incrementally across tree boundaries using `tskit’s` edge-diff machinery rather than retraversing each tree from scratch.

Under the uniform weighting used here, **K** is fixed throughout the fitting procedure, so it turns out to be worth realizing once. We first compute the columns of **K** as matrix-vector products, as described above, then decompose **K** once as **K** = **UΛU**^⊤^. Finally, we rotate by **U**^⊤^ to marginalize the random effect exactly,

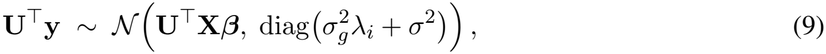

so that each Gibbs sweep reduces to a weighted version of the same coordinate update, with weights 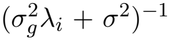 . The variance components can therefore be updated in *O*(*n*). The eigendecomposition is computationally expensive (*O*(*n*^3^)), but it can be carried out once per ARG and then cached to disk, so its cost is amortized over every phenotype and model variant that depend on that ARG.

SARGENT alternatively supports a matrix-free alternative in which **K** is never materialized. In this case, systems in **V** are solved by conjugate gradients, and the traces required by the REML update are approximated by a stochastic estimator (**Supplementary Methods**). This strategy scales to sample sizes at which an *n × n* decomposition is infeasible. It is also required whenever the segment weights are free parameters, since in this case **K** changes on every iteration. At the sample sizes considered here, however, the cached eigendecomposition is faster and exact, and it was used for all results reported in this article.

### Genomic prediction

Predictions for held-out individuals are obtained by best linear unbiased prediction (BLUP). The predicted genetic values in the test sample are computed as,

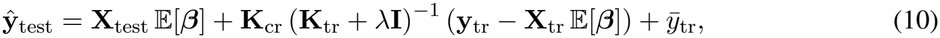

where **K**_tr_ denotes the centered training block of the kinship matrix, **K**_cr_ denotes the centered cross-block between test and training individuals, and 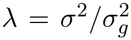 denotes the fitted variance ratio. For SARGENT-S the random-effect (**K**-dependent) term is omitted and for SARGENT-A the fixed-effect (***β***-dependent) term is omitted. In the full model, the random-effect term is fitted to the residual from the fixed effects and the variance components for *λ* are re-estimated with that residual.

### Assessing prediction accuracy

Throughout this article, prediction accuracy is measured by *r*^2^, the squared Pearson correlation between predicted and observed phenotypes in the held-out individuals. In the absence of covariates, *r*^2^ is identical to the incremental *R*^2^ conventionally reported for polygenic scores [23, 49, 61]. We prefer it to the raw coefficient of determination, 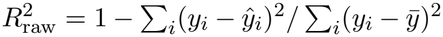, where *y*_*i*_ and *ŷ*_*i*_ are the observed and predicted phenotypes of test individual *i* and 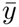 is the test-sample mean, because the scale of our predictors is set by the training sample and need not match that of the test sample, particularly in cross-ancestry prediction. 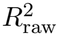 penalizes such a mismatch in scale, whereas *r*^2^ does not. Specifically, for predictions centered on the test-sample mean, 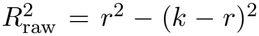, where *k* is the ratio of the standard deviations of the predicted and observed test-sample phenotypes and (*k − r*)^2^ represents a scale penalty. Notably, this penalty also differs across prediction methods, because some predictors (e.g., BLUP) partly self-calibrate through shrinkage and others do not. Overall, *r*^2^ provides a simple and fair basis for comparing methods, by measuring how closely each predictor tracks the truth without penalizing differences in scale.

In cases where accuracy is reported relative to BSLMM (**Fig. 2A&C**), all methods are fitted to the same replicates so differences are computed within each replicate and standard errors are computed from the paired differences. For the experiments in **Fig. 2A**, where per-replicate values were not retained, we approximated these paired standard errors from the summary standard errors, accounting for the correlation between methods across replicates observed in our other experiments.

### Heritability estimation

Following ref. [42], we estimate heritability as the proportion of phenotypic variance explained by the fitted genetic values,

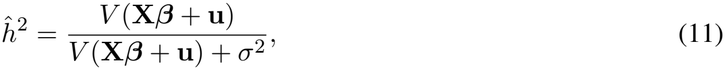

where 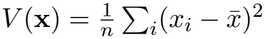 is the empirical variance across individuals. Notice that **X*β*** and **u** are fitted jointly and may be correlated; taking the variance of their sum accounts for their covariance. We prefer this realized-variance estimate to the ratio 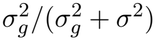, which can be inflated when the kernel is misspecified. For SARGENT and SARGENT-S, *ĥ*^2^ is averaged over post-burn-in Gibbs samples.

By contrast, for SARGENT-A, the posterior expectation of *V* (**u**) is available in closed form. Let *λ*_*i*_ and the columns of **U** be the eigenvalues and eigenvectors of the centered kernel, and let 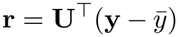 . Then

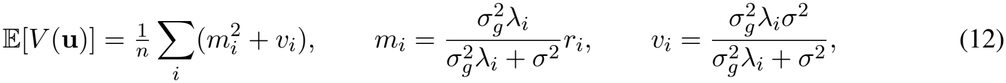

where *m*_*i*_ and *v*_*i*_ are the posterior mean and variance of **u** along eigenvector *i*. The *v*_*i*_ term is needed because the posterior mean is shrunk toward zero and therefore underestimates the genetic variance.

Notably, the differences in *h*^2^ estimates across genomic prediction methods (**Fig. 2B**; **Supplementary Fig. S2C&D**) partially reflect differences in models and estimation methods. First, while BSLMM (GEMMA) and BayesR (GCTB) report realized variance estimates similar to SARGENT’s, GCTA and hapla report the plug-in REML ratio 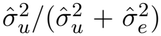, using a standardized GRM from typed SNPs and a haplotype-cluster kinship matrix, respectively. Second, GCTA and hapla assume an infinitesimal model, in which every variant (or haplotype cluster) contributes a small, normally distributed effect, while BSLMM and BayesR assume sparse models (in different ways). Third, the SNP-based methods all consider typed variants only, so they capture the total *h*^2^ only to the extent that untyped variants are well tagged. Fourth, the “true” *h*^2^ shown for comparison is the realized heritability, 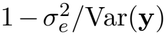, computed in the test individuals (where the trait scale is set; see **Simulation of causal variants and phenotypes**) and averaged across replicates. It differs slightly from the nominal value owing to sampling noise. Finally, as noted in **Fig. 2**, we omit tsLMM from these comparisons because its variance components are not on a comparable scale. Specifically, tsLMM models genetic covariance using the unnormalized branch-length relatedness matrix of the ARG, scaled by the mutation rate, so its genetic variance parameter represents the variance of the effect of a single mutation rather than of the genetic values, and the ratio of such variance components is not an estimate of *h*^2^.

### Coalescent simulations

All simulated ARGs and sequences were generated using `msprime` 1.4.1 [52] under the three-population out-of-Africa model (`OutOfAfrica_3G09`) [54] implemented in `stdpopsim` 0.3.0 [53], except where noted below. For simplicity, the region-scale simulations assumed uniform mutation and recombination rates of 10^*−*8^ per bp per generation. Unless noted otherwise, each simulation replicate represented a genomic region of *L* = 500 kb containing *n*_train_ = 1000 training and *n*_test_ = 500 test individuals.

The within-population experiments drew both the training and test samples from the European (CEU) population, whereas the cross-ancestry experiments drew the training sample from a source population and the test sample from a target population. In both cases, the source and target samples were simulated jointly, so that all individuals shared a single ARG. We considered three cross-ancestry transfers: CEU*→*YRI, CEU*→*CHB and YRI*→*CEU. In each case, we also considered a variant in which 10% of the training set was drawn from the target population, at fixed *n*_train_, in such a way that test individuals continued to be excluded from the training set (**Supplementary Fig. S11**).

The CEU*→*ADMIX transfer instead used the American-admixture model (AmericanAdmixture_4B18) of ref. [64]. This model extends a three-population out-of-Africa history with a hypothetical admixed population founded by a single pulse 12 generations ago (ancestry proportions 1*/*6 African, 1*/*3 European and 1*/*2 East Asian; initial size 30,000; 5% growth per generation). This transfer was otherwise handled identically to the others.

The whole-genome simulations also used the `AmericanAdmixture_4B18` model. These simulations used the `stdpopsim HapMapII_GRCh38` recombination map [102] and the model’s mutation rate of 2.36 *×* 10^*−*8^ per bp per generation. Each simulation included *∼*10,000 individuals, with *∼*3,300–3,400 each from the European (EUR), African (AFR) and admixed American (AMR) populations, together with 100,000 additional EUR individuals for the simulated GWAS (**Supplementary Tables S2 and S3**). All 109,990 individuals were simulated jointly, so that they shared a single ARG. The typed SNPs were the 1.05 M simulated sites matched to HapMap3 positions, and were the same in both panels.

### Simulation of phenotypes and causal variants

Starting with simulated ARGs and sequences, as described above, we generated corresponding phenotypes by: (1) sampling polymorphic sites for causal variants; (2) assigning an additive effect to each causal variant; (3) deriving each individual’s genetic value from the sum of its allele-specific effects; and (4) rescaling these genetic values so their variance equaled the target heritability (*h*^2^ = 0.8 or *h*^2^ = 0.5). The remaining variance, 1 *− h*^2^, was attributed to independent Gaussian noise, meant to represent nongenetic effects.

Within this general scheme, the key variable across our experiments was how causal variants were defined. In our main design, the additive genetic variance was divided between two classes of causal variants: typed SNPs, which are present in the genotype matrix, **X**, and untyped variants, which are absent from **X**. As noted in the main text, we introduced a parameter *φ* to control the relative contributions of these two classes of variants, with untyped variants accounting for a fraction equal to *h*^2^*φ* of the phenotypic variance and typed SNPs accounting for the remainder, *h*^2^(1 *− φ*). Within each class, causal variants were selected subject to a minor allele frequency (MAF) threshold. We also considered two alternative designs, based on variable densities of typed SNPs or low-frequency untyped variants. Further details are provided below:

### Typed SNPs

The main design used 100 causal SNPs, drawn uniformly from sites with minor allele frequency (MAF) above 1%. Each SNP was assigned a per-allele effect with variance proportional to [2*p*(1*− p*)]^*α*^, where *p* is the derived-allele frequency and *α* = *−*0.4, consistent with empirical estimates [55–57].

### Untyped causal variants

In cases where *φ >* 0, we added a class of 40 untyped causal variants (MAF above 2% unless noted otherwise), representing variant classes, such as structural variants, that are typically absent from genotype data. Each was defined by one or more branches of the true ARG and was absent from the simulated sequences and from **X** (see **Untyped heritability and the untyped fraction** *φ*, below). The effect sizes for these variants were drawn from a Gaussian distribution on the standardized-genotype scale, without frequency dependence. Notably, because the untyped heritability, *h*^2^*φ*, is distributed among only 40 variants, each explains a substantial fraction (on average, *h*^2^*φ/*40) of the untyped genetic variance.

### Typed-SNP density

In a separate experiment we varied the density of the typed panel, allowing untyped variants to emerge from sparse sampling rather than from a separate class of variants (**Supplementary Fig. S3**). In this case, typed SNPs were sampled without replacement with probability proportional to 2*p*(1 *− p*), favoring common variants as genotyping arrays do. Panels were thinned to 3800, 1400, 830, 250, 80 and 30 SNPs/Mb, approximating whole-genome sequencing and a range of genotyping arrays.

### Low-frequency untyped variants

To consider a setting where untyped variants were less efficiently tagged, we additionally simulated untyped variants that were rare relative to the panel (**Supplementary Fig. S4**). In this case, the typed panel consisted of all SNVs with MAF *≥* 1%, and the untyped class consisted of 40 single-origin variants with MAF between 0.5% and 1%, drawn from the simulated variants but excluded from **X**. The per-variant heritability is the same as for the other untyped causal variants, but because these variants are rare, their per-allele effects must be much larger to explain it (median per-allele effect of 0.5–0.8 phenotypic s.d., vs. 0.1–0.2 in the main design). This design therefore implies an architecture with relatively few large-effect, low-frequency variants.

### Whole-genome simulations

The whole-genome simulations had no separate class of untyped variants. Instead, causal variants were drawn from all simulated sites with MAF above 1% (*∼*2% of such sites), with effect variance proportional to [2*p*(1*−p*)]^*α*^ and *α* = *−*0.4, as for typed SNPs above. Because the typed panel was fixed at HapMap3 positions, a causal variant was untyped simply if it did not fall at such a position.

Rescaling to meet the target heritability was based on the test individuals, so that the ceiling on prediction accuracy is the same in every experiment. Each class of causal variants was first scaled to its own target variance, and the total genetic value was then rescaled so that its variance equaled *h*^2^. Realized heritability in the training individuals therefore varies somewhat across experiments. In cross-ancestry experiments, the two populations shared the same causal variants and per-allele effects (*ρ*_*β*_ = 1), and differed only in allele frequencies and LD. The noise was independent of ancestry, so that phenotypic differences between populations could occur only through differences in causal allele frequencies, which are encoded in the shared ARG, and not through ancestry-correlated nongenetic factors. Allele frequencies for all steps were computed on the pooled sample.

### Untyped heritability and the untyped fraction *φ*

As described above, the untyped fraction *φ* was varied across a range of values, and the effects of the typed and untyped causal variants were rescaled accordingly. Let *V* and *U* be the sets of typed and untyped causal variants, and let causal variant *j* have standardized effect *β*_*j*_. Then,

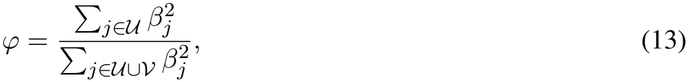

that is, the fraction of causal variance due to variants absent from the panel. To account for the fact that an untyped variant may still be tagged by a typed one, we also report the effective untyped fraction,

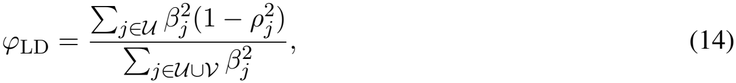

where 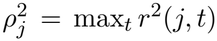 is the maximum squared correlation of untyped variant *j* with any typed SNP *t*. This quantity can be interpreted as the fraction of causal variance that no single typed marker can recover. It is measured separately for each replicate, based on LD computed from the pooled sample. In our simulations, *φ*_LD_ is nearly proportional to *φ* with *φ*_LD_ *≈* 0.36 *φ*. We use the design parameter *φ* as the primary axis in our plots, but we also report *φ*_LD_ because it helps to explain the gap between array-based and sequence-based heritability estimates.

A third measure accounts for the full typed panel used jointly,

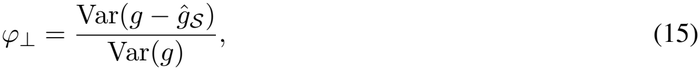

where *g* is the total genetic value and *ĝ*_*S*_ is its best linear predictor from the full set *S* of typed SNPs. We estimated *ĝ*_*S*_ by ridge regression in a large reference sample from the same simulation (20,000 training and 5,000 held-out individuals; three replicates per setting).

Untyped variants were assigned directly to branches of the simulated genealogies. Each variant was placed at a random position, with carriers defined by the descendants of one or more branches of the local tree, chosen in proportion to branch length. Assignments to multiple branches were allowed because some structural variants arise recurrently. The number of branches per variant was drawn from a Zipf distribution with exponent 2.5, capped at 20, so most untyped variants arose on a single branch.

### Age-dependent architectures

To vary the distribution of trait heritability by allele age, we introduced a parameter *τ* that rescales the effect assigned to each causal SNP *j* by 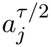, where *a*_*j*_ is the simulated allele age of *j* in generations. The per-variant contribution 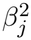 therefore scales as 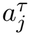 . Rescaling is applied before normalization, so total *h*^2^ is held at its target and *τ* redistributes heritability between young and old variants. In particular, *τ* = 0 recovers the baseline architecture, whereas negative *τ* loads heritability onto young variants and positive *τ* loads heritability onto old variants. This rescaling is applied to the typed causal SNPs only, not to the untyped class. We simulated *τ* ∈ *{−*1, 0, +1*}* at *φ* ∈ *{*0, 0.5*}* for the CEU*→*CEU and CEU*→*YRI transfers.

### ARG reconstruction

ARG reconstruction for simulated data was performed using `Relate` 1.2.4 [26] and `SINGER` 0.1.9-beta [31]. Both programs were applied to genotype matrices exported from tree sequences using `tskit vcf` and restricted to typed biallelic SNPs using `bcftools`. Note that, because ARG inference was based on typed SNPs only (ignoring untyped variants), the quality of the reconstructions tended to degrade as the prevalence of untyped variants increased. Relate was run using `--mode All` with mutation rate *µ* = 2.36 *×* 10^*−*8^, effective population size *N* = 10,000 haplotypes, and a constant recombination rate of 1.282 cM/Mb, followed by conversion to a tree sequence with `RelateFileFormats --mode ConvertToTreeSequence. SINGER` was run using `singer_master` with mutation rate *µ* = 1 *×* 10^*−*8^, effective population size *N* = 10,000 (diploid) and a constant recombination rate of 1 *×* 10^*−*8^ (`-ratio 1.0`) with `-polar 0.99` for 3000 MCMC iterations (`-n 3000 -thin 20`). The final sample only was analyzed as a point estimate of the ARG. In all cases, ARG inference was applied to the training and test individuals together. Notably, paired analyses based on reconstructed and true ARGs differ only in the ARG (genotypes, phenotypes and replicate seeds were identical) so ARG-free analyses were only run once.

For the larger-scale real data analyses, we instead reconstructed ARGs using tsinfer 0.5.0 [27] and dated them with tsdate 0.2.5 [81]. Phased VCFs for 10,002 diploid individuals were first converted to VCF Zarr with `vcf2zarr` (bio2zarr) and ancestral states were taken from the Ensembl human ancestral sequence (GRCh38). Each autosome was divided into 5 Mb windows, with adjacent windows overlapping by 0.5 Mb, within the regions defined by the sequence-level recombination map of Halldórsson et al. [103] after excluding telomeres, centromeres and segmental duplications longer than 0.5 Mb, for a total of 621 windows across chromosomes 1–22. ARGs for each window were then inferred and dated independently. We kept only biallelic SNPs, dropping indels, multiallelic sites, and any variant at a position that appears more than once in the VCF. Topologies were inferred with `tsinfer.infer` without using a recombination map. Each tree sequence was then preprocessed with `tsdate.preprocess_ts` and dated with `tsdate.date` under the variational gamma (expectation propagation) method with the default 25 iterations and a mutation rate of *µ* = 1.25 *×* 10^*−*8^ per bp per generation. Five windows contained no sites and were omitted. Since the chunks overlap by 0.5 Mb, we did not merge the windows into a single tree sequence. Instead each genomic position was assigned to one window, with the boundary between neighbouring windows at the midpoint between the last site of the left window and the first site of the right window. Any window whose sites all fell inside another was dropped. SARGENT then used these trimmed, non-overlapping windows.

### Fine-mapping

For fine-mapping, each branch *b* of the ARG was assigned a score of,

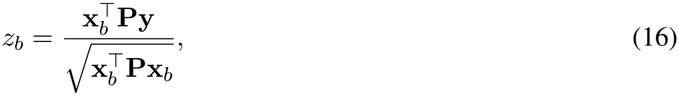

where **x**_*b*_ is an indicator vector identifying the individuals descended from *b*, 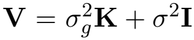 is the fitted covariance, and **P** is the corresponding REML projector. The quantity *z*_*b*_ can be interpreted as the score statistic for adding **x**_*b*_ as a fixed effect. The SNP-based test used the same statistic, with the standardized genotype vector of each typed variant in place of **x**_*b*_.

To obtain a null distribution, we sign-flipped the rotated residuals, 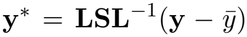, where **L** is the Cholesky factor of **V** and **S** = diag(*±*1) is random. The 5% FWER threshold was defined by the 95^th^ percentile of max |*z*| over 500 replicates. This threshold was computed separately for each test, using that test’s set of branches or variants.

For each untyped causal variant *i* with simulated effect variance *v*_*i*_, we defined,

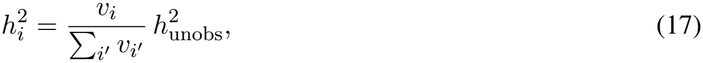

where 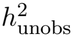 is the realized heritability of the untyped variants in that replicate. This normalization makes 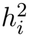 comparable across replicates. Variants were pooled across replicates and binned by 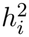, with boundaries at 0.003, 0.01, 0.03 and 0.1. Standard errors were computed across replicates, not variants.

Fine-mapping simulations used *φ* = 1 and 4 or 16 single-origin untyped causal variants per replicate, drawn at MAF 0.5–1% (**Fig. 2D**) or, as a control, at MAF *≥* 2% (**Supplementary Fig. S12**).

### Contributions to portability by allele age

To evaluate the relationship with allele age, we decomposed the fitted predictor as follows. Let the predicted genetic value be denoted 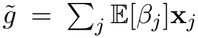, where the sum is over all typed variants. Assume that the effects E[*β*_*j*_] are estimated in a training sample from population *A* (such as CEU), and contributions are evaluated both in held-out individuals from *A* and in a sample from a second population *B* (such as YRI). We partition the typed variants into age bands, indexed by *m* and defined below, and write *Z*_*m*_ for the set of variants falling in band *m* and 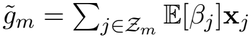 for the corresponding partial sum. We measure the contribution of 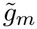 in each population by,

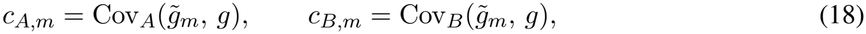

where, by measuring 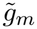 against the true genetic value *g* rather than the phenotype, we omit environmental noise. We then normalize by the standard deviations of the full predictor and the true genetic value,

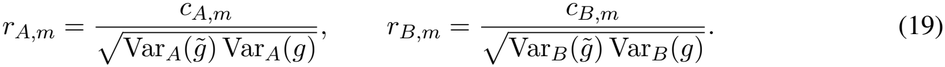

Because covariance is additive over a partition, these terms sum to the Pearson correlation between the full predictor and the true genetic value, e.g.,

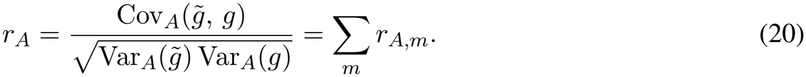

Thus *r*_*A,m*_ is the share of *r*_*A*_ contributed by the variants of band *m*. We first convert the effects to per-allele units, so the same weights apply in both populations.

We can therefore define the overall prediction *portability* as the ratio of these correlations,

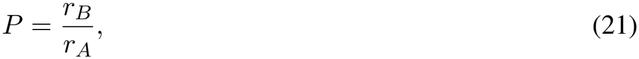

and the portability of an individual age band *m* as the corresponding ratio of contributions,

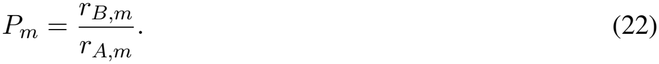

To account for allele ages, we label each variant with the age of the branch on which it arises, taken as the time of its parent node, and then assign it to a corresponding age band. The bands are equally spaced on a log_10_ scale and open at both ends. We ensure that a boundary between bands occurs at the divergence time of *A* and *B* (5,600 generations in our simulations), so that no band straddles the split. In a subsequent analysis, we additionally stratify by MAF in the training sample, with boundaries at 0.01, 0.03, 0.07, 0.15 and 0.30, to separate age from frequency (**Fig. 3C**).

An analogous decomposition is performed with the ARG random effect, to measure portability on the genealogy rather than on the typed SNPs. In this case, we partition the kinship matrix by branch age, **K** = ∑_*m*_ **K**_*m*_, fit the multi-component model by REML on the training phenotype, and evaluate a BLUP for each band in each population,

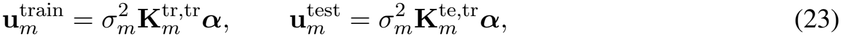

where 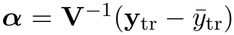 and 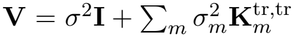 . The bands are scored and ratios are computed as for the SNPs. Both blocks use the same branches, centered and scaled by training-sample statistics alone, so no test-sample information contributes to the estimates.

### Estimation of the allele age spectrum

The allele age spectrum (AAS) is the distribution of trait heritability with respect to allele age. To estimate the AAS, we fit a multi-component variance model based on an age-partitioned kinship matrix. In particular, we fit the model,

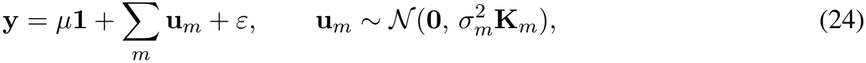

by REML, where **K**_*m*_ denotes the eGRM restricted to branches whose age falls in band *m*, so that ∑_*m*_ **K**_*m*_ = **K**. We use a multiplicative EM fixed-point iteration with the intercept profiled out. Bands were bounded at 0, 100, 300, 1,000, 3,000, 5,600, 10,000, 30,000 and 100,000 generations, with the edge at 5,600 again placed at the CEU/YRI split. Notice that this estimator considers untyped as well as typed contributions to heritability.

The AAS is reported in terms of realized-variance shares rather than as ratios based on *σ*_*m*_^2^. Specifically, the variance contribution of band *m* is given by,

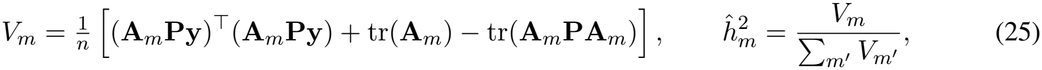

where **P** is the REML projector and 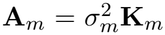 (compare to equation 11). The trace term accounts for posterior shrinkage, which the posterior mean alone would discard. Age bands are correlated kernels, so the individual 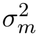 are weakly identified while the realized contributions are not.

For the analysis of real data, we estimated the AAS from the fitted SNP effects only. Let E[*β*_*j*_] be the posterior mean effect of variant *j* from a single SARGENT-G fit in the training sample, averaged over the Gibbs iterations remaining after the first 1,000 were discarded as burn-in, and let 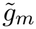 be the partial sum over 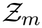 as above. We take the contribution of band *m* to be,

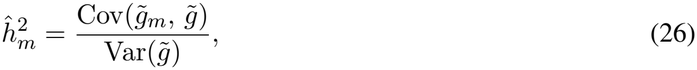

evaluated in the training individuals. The bands were defined as ten equal-width intervals on a log_10_ scale between 1,000 and 316,228 generations, so variants younger or older than that range, together with those with no age estimate, form a further term. We re-normalize the bands to sum to one and report 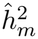 divided by the width of band *m*. Standard errors are from a leave-one-chromosome-out jackknife. As with the simulated data, the age of each variant is taken from the ARG.

To summarize the polygenicity of traits, we divide the autosomes into fixed 100-kb windows and report the effective number of contributing windows as,

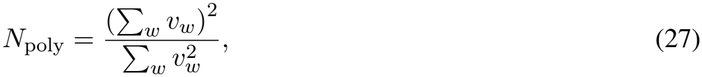

over all windows *w* with *v*_*w*_ *>* 0, out of 26,329 windows containing at least one variant, where 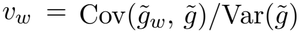 and 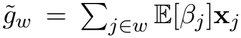 (cf. equation 26). Notably, the quantity *N*_poly_ equals the number of windows when each window contributes equally, and approaches 1*/f* ^2^ when a single window contributes a fraction *f* of the total and the remainder is distributed across many windows. We report this quantity both across the autosomes and within each age band, in the latter case restricting 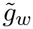 to the window’s variants in that band.

### Predicting portability from the allele age spectrum

Equations 20 and 22 imply that overall portability is a mixture of age-band portabilities,

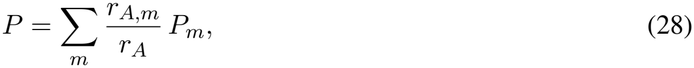

where the mixture weights are defined by the band-specific contributions to Pearson’s *r*. For a new trait, however, the quantities *r*_*A,m*_ and *P*_*m*_ are not immediately available. We therefore replace these weights by the estimated AAS, 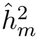, which uses the training population alone, and we replace the band portabilities by estimates *q*_*m*_ obtained from a separate set of simulated replicates,

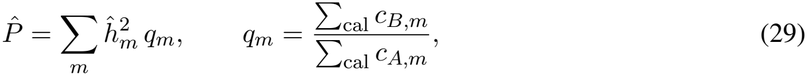

where the sums run over the calibration replicates. These simulations use the same value of *φ* as the test data but with unskewed architectures (*τ* = 0), while 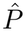 is evaluated on simulations from the *τ* grid with disjoint seeds, so no replicate is used for both purposes. The bands are the same as considered for the AAS, except that we pool the two oldest bands owing to sparse data, summing the covariances rather than the ratios. Since *q*_*m*_ estimates *P*_*m*_ on the covariance scale, 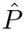 is scored against ∑_*m*_ *c*_*B,m*_*/* ∑_*m*_ *c*_*A,m*_, which differs from *P* only by the ratio of the normalizing constants in equation 19.

### Real data analysis

#### Data

We used short-read whole-genome sequences from the All of Us Research Program (Controlled Tier Dataset v8) [77, 78], on GRCh38 and phased by All of Us with Beagle [104]. We randomly selected 10,002 individuals from three ancestry groups (EUR, AFR and AMR), using the ancestry labels predicted by All of Us (**Supplementary Table S3**).

#### Variant quality control

Quality control was performed on all sequenced All of Us individuals, before subsetting to the individuals analyzed here, and retained high-quality autosomal SNPs. We removed sites with missingness above 5% or a Hardy-Weinberg equilibrium *p*-value below 10^*−*15^, and sites in low-complexity or segmentally duplicated regions. We also removed heterozygous calls with an allele balance below 20% and homozygous calls with an allele balance below 85%. Related individuals were not removed.

#### Phenotypes

We analyzed height, total bilirubin, HDL cholesterol, LDL cholesterol, alkaline phosphatase and mean platelet volume. Values outside a plausible range were removed (height 120–230 cm, total bilirubin 0.05–30, HDL cholesterol 10–200, LDL cholesterol 10–400, alkaline phosphatase 10–1,000 and mean platelet volume 5–20), and total bilirubin and alkaline phosphatase were log-transformed. Each phenotype was then adjusted for age and sex by linear regression and standardized, with the regression, mean and standard deviation all estimated in the training individuals. No principal components were included. Sample sizes after filtering are given for each trait in **Supplementary Table S3**. Individuals with no recorded value, no recorded age at measurement for that trait, or a DRAGEN sex ploidy other than XX or XY were also excluded.

#### Typed SNPs and ARG reconstruction

The typed panel consisted of the *∼*1.05 M HapMap3 SNPs in the map distributed with LDpred2 [49] that were found in the All of Us data, matched by chromosome, position and both alleles. ARGs were inferred from all sequenced variants, not only the typed panel, for all 10,002 individuals (see **ARG reconstruction**). Sizes of the typed panel and the inferred ARGs are given in **Supplementary Table S2**.

#### Summary statistics and LD

For each trait we used one published European-ancestry GWAS that did not include All of Us participants (**Supplementary Table S4A**). SARGENT-G, LDpred2 and SBayesR used the same summary statistics for each trait. For SARGENT-G and LDpred2 the variants were matched by chromosome, position and alleles, while SBayesR was given the summary statistics keyed by rsID and GCTB matched them to its own reference. SARGENT-G and LDpred2 used the UK Biobank European HapMap3 LD matrices, with LD blocks, distributed with LDpred2; SBayesR used the eigen-decomposed UK Biobank European HapMap3 LD matrices distributed with GCTB.

SARGENT-G applies a shrinkage parameter *λ* to the LD matrix. For each trait *λ* was chosen from the grid *{*0.01, 0.05, 0.1, 0.2, 0.3, 0.5, 0.7, 0.9*}* by a GWAS-only fit in which the training individuals were held out as a validation set, taking the value with the highest validation *r*^2^ among the runs that converged. This gave *λ* = 0.3 for height and total bilirubin and *λ* = 0.05 for HDL cholesterol.

#### GWAS PRS

We used published polygenic score weights (**Supplementary Table S4B**), matched to the typed SNPs by position and alleles and computed with plink2 --score. More than 99% of the weights were matched for the four UK Biobank scores and 93.5% for LDL cholesterol. For height, 89% were matched, and the weights on SNPs absent from our panel accounted for 15% of the sum of squared weights.

#### Evaluation

Prediction accuracy was measured as *r*^2^ in the test individuals (see **Assessing prediction accuracy**), with 95% bootstrap confidence intervals obtained by resampling the test individuals. Training and test sets for each trait and transfer are listed in **Supplementary Table S3**.

### Other prediction methods

All methods were trained and tested on the same individuals as SARGENT, and accuracy was computed in the same way for each (**Table 1**).

- **GCTA 1.95.2** [18, 19] was run on the training panel using the `--make-grm` option, followed by `--reml --reml-pred-rand` (maximum 200 iterations) and `--blup-snp` to convert the individual BLUPs to per-SNP effects. The GRM and BLUP steps used the same unfiltered training panel. Test individuals were scored from the per-SNP effects.
- **BayesR** [23, 47, 50] was run through GCTB 2.5.5 using `--bayes R` with four mixture components, `--pi 0.95,0.02,0.02,0.01, --gamma 0,0.0001,0.001,0.01, --maf 0.01`, a chain of 25,000 iterations with 5,000 burn-in and thinning of 10. Posterior mean per-SNP effects were used to score the test sample.
- **BSLMM** [42] was run through GEMMA 0.98.5 using `-bslmm 1` with 10^5^ burn-in and 10^6^ sampling iterations. The posterior per-SNP effect was obtained from the sampled parameter file as *α*_*j*_ + *β*_*j*_*γ*_*j*_, and heritability was obtained as the posterior mean of the chain’s `pve` column.
- **tsLMM** [37] was run from its Python implementation on the same ARGs supplied to SARGENT, with *µ* = 2.36 *×* 10^*−*8^ and an intercept covariate. Variance components were fitted by average-information REML with Haseman–Elston initialization, and test individuals were predicted using the package’s own BLUP implementation.
- **hapla 0.62** [58] was run on the phased typed panel as `hapla cluster` in windows of 8 SNPs with a half-window step, followed by `hapla struct --grm` to build a relationship matrix from the haplotype-cluster alleles. That matrix was then centered, fitted by REML and used for BLUP prediction by the same routines applied to the other kinship matrices.

In addition, the following methods were applied in the genome-wide analyses, using the summary statistics and LD references described above.

- **LDpred2** [49] was run as LDpred2-auto through bigsnpr 1.12.21, following the LDpred2 tutorial, with 30 chains with initial polygenicity ranging from 10^*−*4^ to 0.2, heritability initialized by LD score regression, and the tutorial’s quality control of the summary statistics and chain filtering.
- **SBayesR** [23] was run through GCTB with its default prior, after GCTB’s summary-statistic imputation step.

### Implementation and availability

SARGENT is implemented in C and is freely available at https://github.com/CshlSiepelLab/sargent, with options for installation via bioconda and homebrew. The inputs to the program are a phenotype file, a tree sequence supplying the local genealogies, and typed genotypes in PLINK .`bed/.bim/.fam` format. The main outputs are per-SNP posterior effect sizes, variance-component and heritability estimates and, with `--predict`, held-out predictions for each model variant. Tree sequence operations are supported natively using `tskit` [88]. OpenMP parallelism is used automatically when available. The results reported here were produced using SARGENT v0.10.0 [105] with the options `--stage1-gibbs --joint --uniform-arg`.

## Acknowledgments

We thank the community at Cold Spring Harbor Laboratory for feedback and discussion.

## Data availability

This study used data from the All of Us Research Program’s Controlled Tier Dataset v8 (release R9; cdrv8), accessible to authorized researchers on the Researcher Workbench (https://workbench.researchallofus.org/).

