## Supplementary Material for "SARGENT: ARG-based modeling of complex traits across populations and through evolutionary time"


#### Supplementary Methods

##### Untyped variants outside the linear span of the typed panel

In the simulations of the main text (**Fig. 2**), the untyped causal variants are common (MAF $> 2\%$), and the typed panel has whole-genome-sequencing density. In this setting, an untyped variant that is poorly tagged by any single typed SNP is nonetheless well predicted by a linear combination of many typed SNPs. To quantify this, we defined

$$\varphi_\perp = \frac{\mathrm{Var}(g - \hat{g}_{\mathcal{S}})}{\mathrm{Var}(g)},$$

where $g$ is the total genetic value and $\hat{g}_{\mathcal{S}}$ is its best linear predictor from all typed SNPs. We estimated $\hat{g}_{\mathcal{S}}$ by ridge regression in a separate reference sample from the same simulation (20,000 training and 5,000 held-out individuals; 3 replicates per setting), so that $\varphi_\perp$ approximates a population quantity rather than an in-sample fit. Under the main-text design, $\varphi_\perp \approx 0.02$ even at $\varphi = 0.9$, compared with $\varphi_{\mathrm{LD}} \approx 0.32$. Thus nearly all of the untyped heritability in those simulations is, in principle, recoverable by a sufficiently well-estimated SNP model, and the advantage of the ARG-based methods there reflects more efficient use of information that the typed panel already contains, rather than access to information it lacks.

To examine the latter case, we simulated a second design in which the untyped variants are rare relative to the typed panel. The typed panel consisted of all simulated SNVs with MAF $\geq 1\%$, with no thinning, and typed causal variants were required to meet the same threshold. The untyped class consisted of 40 single-origin variants with MAF between 0.5% and 1%, drawn from the simulated variants and excluded from the panel. All other settings followed the main-text simulations (CEU, out-of-Africa model, $L = 500$ kb, $h^2 = 0.8$, $n_{\text{train}}/n_{\text{test}} = 1000/500$, 10 replicates per value of $\varphi$, with the same replicate seeds at every value). ARGs were reconstructed by Relate from the typed panel only, as in the main text. In this design, $\varphi_\perp$ rose linearly with $\varphi$, reaching 0.24 at $\varphi = 0.9$ (**Fig. S4**).

Prediction accuracy of the SNP-based methods declined steeply with $\varphi$, from $r^2 \approx 0.78$ at $\varphi = 0$ to 0.46–0.48 at $\varphi = 0.9$, whereas the ARG-based methods declined only to $r^2 \approx 0.64$ with the true ARG (**Fig. S4A**). With ARGs reconstructed by Relate, SARGENT retained a substantial advantage over BayesR, increasing monotonically from $+0.008$ at $\varphi = 0.2$ to $+0.057$ at $\varphi = 0.6$ and $+0.105$ at $\varphi = 0.9$ (paired across replicates, $P \leq 0.002$ for all $\varphi \geq 0.2$), while matching BayesR at $\varphi = 0$ (dashed lines, **Fig. S4A**). The reconstructed ARGs retained 42–59% of the advantage obtained with the true ARG. Because the untyped variants in this design lie largely outside the linear span of the typed SNPs, these gains cannot be explained by estimation efficiency alone. They indicate that the genealogy reconstructed from common SNPs carries haplotype-level information about low-frequency variants that no linear combination of those SNPs provides.

We repeated this design at $h^2 = 0.5$, with the same untyped variants, typed panels and replicate seeds, so that $\varphi_{\perp}$ was unchanged (**Fig. S4B**). The results were qualitatively similar, but the differences between methods were smaller. The SNP-based methods declined from $r^2 \approx 0.47$ at $\varphi = 0$ to 0.24–0.25 at $\varphi = 0.9$, whereas the ARG-based methods declined to $r^2 \approx 0.31$ with the true ARG. With ARGs reconstructed by Relate, the advantage of SARGENT over BayesR was significant only for $\varphi \geq 0.6$, reaching $+0.031$ at $\varphi = 0.9$ (paired across replicates, $P \leq 0.011$ for all $\varphi \geq 0.6$), and the reconstructed ARGs retained 36–42% of the advantage obtained with the true ARG. At the largest values of $\varphi$, tsLMM performed slightly better than SARGENT with reconstructed ARGs ($r^2 = 0.282$ vs. 0.270 at $\varphi = 0.9$).

Two features of this design should be kept in mind. First, because 40 low-frequency variants carry up to 72% of the heritability, their effects are large: the median per-allele effect was 0.5–0.8 phenotypic standard deviations, compared with 0.1–0.2 in the main-text design. The design is therefore best viewed as a stylized architecture of few, large-effect, low-frequency variants, such as might arise from structural variation. Second, we considered this design only within an ancestry group. Most low-frequency variants are specific to one population: in these simulations, only 23% of variants with MAF 0.5–1% in CEU segregated at all in the YRI sample, compared with 94% of variants with MAF $\geq 5\%$. Causal variation of this kind cannot be carried across ancestry groups by any predictor trained in one of them.

#### Matrix-free computation for large samples

The route described in the main text (**Methods**) forms the span-weighted eGRM explicitly and eigendecomposes it once per tree sequence. It is exact, but it presumes that $\mathbf{K}$ is a single fixed matrix and that $n$ is small enough for an $O(n^3)$ decomposition. SARGENT also implements a matrix-free alternative that assumes neither, which we summarize here.

In this mode no $n \times n$ matrix is ever formed. Products with $\mathbf{V}$ come from the same two-pass tree traversal, and quantities involving $\mathbf{V}^{-1}$ are obtained indirectly, by solving linear systems $\mathbf{V}\tilde{\mathbf{z}} = \mathbf{b}$ with conjugate gradients [1], following ref. [2]. The whitened residual $\tilde{\mathbf{r}} = \mathbf{V}^{-1}\mathbf{r}$ costs a single solve per iteration, after which each per-SNP statistic $\mathbf{x}_j^{\top}\tilde{\mathbf{r}}$ is an inner product. Conjugate gradients requires at most $n$ iterations, but in practice converges in far fewer.

The traces $\mathrm{tr}(\mathbf{V}^{-1})$ and $\mathrm{tr}(\mathbf{V}^{-1}\mathbf{G}_s)$ required by the REML update are approximated by Hutchinson's stochastic estimator [3]. For each of $N_{\mathrm{probe}}$ Rademacher probe vectors $\boldsymbol{\epsilon}_i$ we solve $\mathbf{V}\mathbf{z}_i = \boldsymbol{\epsilon}_i$ once and reuse $\mathbf{z}_i$ for every trace, so that all $S$ segment traces are obtained in one additional traversal of the tree sequence; the default is $N_{\mathrm{probe}} = 10$. Since the statistical error of the estimator is $O(N_{\mathrm{probe}}^{-1/2})$, the probe solves are run to a looser tolerance than the main solve. Where available, OpenMP parallelism is applied across trees and probes.

This is the route taken when the per-segment weights $\{w_s^2\}$ (eq. S1, below) are estimated, because $\mathbf{K}$ then changes at every iteration and no single decomposition can be reused. It is also what would be used at sample sizes well beyond those considered here. At the scale of our simulations, and under uniform weighting, it is slower than the cached eigendecomposition as well as approximate, and we do not use it.

#### Per-segment variance components

The model fitted in the main text assigns a single variance component $\sigma_g^2$ to the span-weighted eGRM $\mathbf{K} = \sum_s \ell_s \mathbf{G}_s$. SARGENT also implements a generalization in which each local tree carries its own weight,

$$\mathbf{K} \equiv \sum_{s=1}^{S} w_s^2 \, \ell_s \mathbf{G}_s, \tag{S1}$$

so that heritability may vary along the genome. With equal weights, $w_s^2 = \sigma_g^2$, this reduces to the main-text model. To simplify notation, below we absorb the span into each local matrix, writing $\mathbf{G}_s$ for $\ell_s \mathbf{G}_s$. The marginal likelihood is then

$$\begin{aligned} p(\mathbf{y} \mid \mathbf{X}, \boldsymbol{\beta}, \mathcal{G}, \{w_s^2\}) &= \mathcal{N}(\mathbf{y};\, \mathbf{X}\boldsymbol{\beta},\, \mathbf{V}) \\ &\propto |\mathbf{V}|^{-1/2} \exp\left(-\tfrac{1}{2}(\mathbf{y} - \mathbf{X}\boldsymbol{\beta})^\top \mathbf{V}^{-1} (\mathbf{y} - \mathbf{X}\boldsymbol{\beta})\right), \end{aligned} \tag{S2}$$

with $\mathbf{V} = \sum_{s=1}^{S} w_s^2 \mathbf{G}_s + \sigma^2 \mathbf{I}$ (spans absorbed).

Similarly, we define a discrete mixture prior on each $w_s^2$,

$$w_s^2 \mid c_s = m \sim \delta(\tau_m^2), \qquad p(c_s = m) = \phi_m, \qquad \sum_{m=1}^{M} \phi_m = 1, \tag{S3}$$

where $c_s$ is a latent indicator for the mixture component at local tree $s$ and $\{\phi_m : m \in \{1, \ldots, M\}\}$ are the per-segment mixture coefficients. As in previous work [4, 5], we treat $\{\sigma_k^2\}$ and $\{\tau_m^2\}$ as fixed hyperparameters. The SNP mixture coefficients $\{\pi_k\}$ are estimated from the data. The segment mixture coefficients $\{\phi_m\}$ are given a Beta$(\phi_\alpha, \phi_\beta)$ hyperprior, which is uniform by default ($\phi_\alpha = \phi_\beta = 1$).

The SNP-effect prior is the same as in the main text, with $K = 4$ components and $\sigma_k^2 \in \{0,\ 10^{-4},\ 10^{-3},\ 10^{-2}\} \times \mathrm{Var}(\mathbf{y})$, following BayesR [4]. The segment-weight prior has $M = 2$ components: a null component ($\tau_0^2 = 0$) and a single non-null component. Because the magnitude of $\mathbf{G}_s$ depends on the choice of branch-length units (e.g., generations vs. coalescent time), we calibrate the non-null variance in phenotype-variance units by estimating a genome-wide scale factor $\hat{g} = \frac{1}{n}\,\mathbb{E}[\mathrm{tr}(\mathbf{G}_s)]$ using a single Hutchinson probe applied to the full tree sequence, then setting $\tau_1^2 = \mathrm{Var}(\mathbf{y})/(S \cdot \hat{g})$. With this calibration, $\tau_1^2$ corresponds to a per-segment contribution that, if shared by all $S$ segments, would account for approximately all of $\mathrm{Var}(\mathbf{y})$. The mixture coefficients $\{\pi_k\}$ are initialized uniformly and updated on each iteration (see below).

#### Mean-field variational approximation and algorithm for inference

As an alternative to the Gibbs sampler described in the main text (**Methods**), SARGENT can fit the model by mean-field variational inference. This alternative was not used for the results reported here. Our approach generally follows a strategy originally developed in the sparse Bayesian regression literature [6–8] and later adapted for BSLMM [9] and other hybrid models. We additionally employ computational strategies introduced in BOLT-LMM [2] to enable efficient approximate model-fitting at scale.

The algorithm proceeds in two stages, with an optional third. In Stage 1, the SNP effects are fitted with the random effect omitted, that is, with $\mathbf{V} = \sigma^2\mathbf{I}$. In Stage 2, $\mathbb{E}[\boldsymbol{\beta}]$ is held fixed, and the segment weights and $\sigma^2$ are fitted by REML-style updates based on the residual $\mathbf{r} = \mathbf{y} - \mathbf{X}\mathbb{E}[\boldsymbol{\beta}]$. An optional joint stage then refines all parameters together, starting from the Stage 2 solution. Below, we derive the general updates and then describe how each stage approximates them.

We begin by approximating the posterior distribution as a product over SNPs $j$ and segments $s$:

$$q(\boldsymbol{\beta}, \mathbf{z}, \mathbf{c}) = \prod_j q_j(\beta_j \mid z_j)\, q_j(z_j) \prod_s q_s(c_s). \tag{S4}$$

where we assume general multinomial forms for $q_j(z_j)$ and $q_s(c_s)$ and a Gaussian form for $q_j(\beta_j \mid z_j)$,

$$q(\beta_j \mid z_j = k) = \mathcal{N}(\beta_j \mid \mu_{jk}, v_{jk}). \tag{S5}$$

Notably, these $q$ densities directly imply mixture-component *responsibilities* for SNPs ($\gamma$) and segments ($\rho$), respectively, which play key roles in the algorithm:

$$\gamma_{jk} = q(z_j = k), \qquad \rho_{sm} = q(c_s = m). \tag{S6}$$

These responsibilities, together with the Gaussian parameters $\mu_{jk}$ and $v_{jk}$, fully determine the marginal means and variances of the SNP effects:

$$\mathbb{E}_q[\beta_j] = \sum_{k=1}^{K} \gamma_{jk}\mu_{jk}, \qquad \mathrm{Var}_q(\beta_j) = \sum_{k=1}^{K} \gamma_{jk}(v_{jk} + \mu_{jk}^2) - \mathbb{E}_q[\beta_j]^2. \tag{S7}$$

The diagonal matrix with entries $\mathrm{Var}_q(\beta_j)$ on the diagonal will be denoted $\mathbf{\Sigma}_\beta$.

A challenge in applying variational inference to the SARGENT model is that the matrix $\mathbf{V}$—whose inverse and determinant are needed for the likelihood function (equation S2)—is itself random under the variational posterior $q(c_s)$. The problem of optimizing the evidence lower bound (ELBO) can be considerably simplified by replacing $\mathbf{V}$ by its expectation. This expectation, in turn, can be expressed in terms of the segment responsibilities:

$$\mathbb{E}[\mathbf{V}] = \left( \sum_{s=1}^{S} \mathbb{E}[w_s^2] \mathbf{G}_s \right) + \sigma^2 \mathbf{I} = \left( \sum_{s=1}^{S} \sum_{m=1}^{M} \rho_{sm} \tau_m^2 \mathbf{G}_s \right) + \sigma^2 \mathbf{I}. \tag{S8}$$

In the presentation that follows, we replace $\mathbf{V}$ with its expectation throughout, but keep the symbol $\mathbf{V}$ to avoid cluttering the notation. This substitution leads to optimization of a “collapsed variational bound” instead of the true ELBO [10]. Similar approximations have been widely used in variational inference for linear mixed models.

By definition, the (collapsed) ELBO is given by:

$$\begin{aligned}
\mathcal{L}(q) &= \mathbb{E}_q[\log p(\mathbf{y}, \boldsymbol{\beta}, \mathbf{z}, \mathbf{c})] - \mathbb{E}_q[\log q(\boldsymbol{\beta}, \mathbf{z}, \mathbf{c})] \\
&= \mathbb{E}_q[\log p(\mathbf{y} \mid \boldsymbol{\beta}, \mathbf{c})] + \mathbb{E}_q[\log p(\boldsymbol{\beta} \mid \mathbf{z})] + \mathbb{E}_q[\log p(\mathbf{z})] + \mathbb{E}_q[\log p(\mathbf{c})] \\
&\qquad\qquad - \mathbb{E}_q[\log q(\boldsymbol{\beta}, \mathbf{z}, \mathbf{c})].
\end{aligned} \tag{S9}$$

Each term in the ELBO can be re-expressed as follows. First, the expected log likelihood is,

$$\begin{aligned}
\mathbb{E}_q[\log p(\mathbf{y} \mid \boldsymbol{\beta}, \mathbf{c})] &= -\frac{n}{2} \log(2\pi) - \frac{1}{2} \log |\mathbf{V}| - \frac{1}{2} \mathbb{E}_q \Big[ (\mathbf{y} - \mathbf{X}\boldsymbol{\beta})^\top \mathbf{V}^{-1} (\mathbf{y} - \mathbf{X}\boldsymbol{\beta}) \Big] \\
&= -\frac{1}{2} \log |\mathbf{V}| - \frac{1}{2} \mathbf{r}^\top \mathbf{V}^{-1} \mathbf{r} - \frac{1}{2} \operatorname{tr}\Big( \mathbf{X} \, \boldsymbol{\Sigma}_\beta \, \mathbf{X}^\top \mathbf{V}^{-1} \Big) + \text{const.},
\end{aligned} \tag{S10}$$

where $\mathbf{r} = \mathbf{y} - \mathbf{X}\mathbb{E}[\boldsymbol{\beta}]$ is the vector of residuals, and, as noted, $\mathbf{V}$ now denotes the expected value of $\mathbf{V}$ and $\boldsymbol{\Sigma}_\beta$ is the diagonal covariance matrix for the SNP effects.

The expected log SNP prior is,

$$\begin{aligned}
\mathbb{E}_q[\log p(\boldsymbol{\beta} \mid \mathbf{z})] &= \mathbb{E}_q \left[ \sum_{j=1}^{p} \sum_{k=1}^{K} 1[z_j = k] \left( -\frac{1}{2} \log(2\pi\sigma_k^2) - \frac{\beta_j^2}{2\sigma_k^2} \right) \right] \\
&= \sum_{j=1}^{p} \sum_{k=1}^{K} \gamma_{jk} \left( -\frac{1}{2} \log(2\pi\sigma_k^2) - \frac{1}{2\sigma_k^2} \, \mathbb{E}_q[\beta_j^2 \mid z_j = k] \right) \\
&= \sum_{j=1}^{p} \sum_{k=1}^{K} \gamma_{jk} \left( -\frac{1}{2} \log(2\pi\sigma_k^2) - \frac{\mu_{jk}^2 + v_{jk}}{2\sigma_k^2} \right).
\end{aligned} \tag{S11}$$

The expected log SNP assignment prior is simply,

$$\mathbb{E}_q[\log p(\mathbf{z})] = \mathbb{E}_q \left[ \sum_{j=1}^{p} \sum_{k=1}^{K} 1[z_j = k] \log \pi_k \right] = \sum_{j=1}^{p} \sum_{k=1}^{K} \gamma_{jk} \log \pi_k, \tag{S12}$$

and, similarly, the expected log segment assignment prior is,

$$\mathbb{E}_q[\log p(\mathbf{c})] = \mathbb{E}_q\left[\sum_{s=1}^{S}\sum_{m=1}^{M} 1[c_s = m]\log \phi_m\right] = \sum_{s=1}^{S}\sum_{m=1}^{M} \rho_{sm}\log\phi_m. \tag{S13}$$

Finally, the entropy is,

$$\begin{aligned}
-\mathbb{E}_q[\log q(\boldsymbol{\beta}, \mathbf{z}, \mathbf{c})] &= \sum_{j=1}^{p}\left[H(q_j(z_j)) + H(q_j(\beta_j \mid z_j))\right] + \sum_{s=1}^{S} H(q_s(c_s)) \\
&= \sum_{j=1}^{p}\left[\sum_{k=1}^{K} -\gamma_{jk}\log\gamma_{jk} + \sum_{k=1}^{K}\frac{\gamma_{jk}}{2}\log(2\pi e\, v_{jk})\right] + \sum_{s=1}^{S}\sum_{m=1}^{M} -\rho_{sm}\log\rho_{sm} \\
&= \sum_{j=1}^{p}\sum_{k=1}^{K}\gamma_{jk}\left[-\log\gamma_{jk} + \frac{1}{2}\log(v_{jk})\right] - \sum_{s=1}^{S}\sum_{m=1}^{M}\rho_{sm}\log\rho_{sm} + \text{const.}
\end{aligned} \tag{S14}$$

We can now derive the parameter updates on each iteration of the algorithm. First, for each SNP $j$, it is useful to define a leave-one-out residual,

$$\mathbf{r}_{-j} = \mathbf{y} - \sum_{\ell \neq j} \mathbf{x}_\ell \mathbb{E}[\beta_\ell]. \tag{S15}$$

Notice that this quantity includes expectations for all $\{\beta_\ell : \ell \neq j\}$ but not for $\beta_j$. The quadratic term of the expected log likelihood can now be re-expressed in terms of $\beta_j$ as follows,

$$\begin{aligned}
(\mathbf{y} - \mathbf{X}\boldsymbol{\beta})^\top \mathbf{V}^{-1}(\mathbf{y} - \mathbf{X}\boldsymbol{\beta}) &= (\mathbf{r}_{-j} - \mathbf{x}_j\beta_j)^\top \mathbf{V}^{-1}(\mathbf{r}_{-j} - \mathbf{x}_j\beta_j) \\
&= \mathbf{r}_{-j}^\top \mathbf{V}^{-1}\mathbf{r}_{-j} - 2\beta_j\mathbf{x}_j^\top \mathbf{V}^{-1}\mathbf{r}_{-j} + \beta_j^2\mathbf{x}_j^\top \mathbf{V}^{-1}\mathbf{x}_j \\
&= d_j\beta_j^2 - 2t_j\beta_j + \text{const.},
\end{aligned} \tag{S16}$$

where expectations are applied to all $\beta_\ell$ except $\beta_j$ and we introduce the key scalars (similar to [2]),

$$d_j = \mathbf{x}_j^\top \mathbf{V}^{-1}\mathbf{x}_j, \qquad t_j = \mathbf{x}_j^\top \mathbf{V}^{-1}\mathbf{r}_{-j}. \tag{S17}$$

Notably, $d_j$ can be interpreted as the whitened squared norm of SNP $j$ under the metric induced by $\mathbf{V}^{-1}$, and $t_j$ as the whitened correlation between SNP $j$ and the leave-one-out residual. Combining this expression with the conditional Gaussian prior for $\beta_j$ (with mean 0 and variance $\sigma_k^2$) leads to the following update for $q_j(\beta_j \mid z_j = k)$,

$$\begin{aligned}
q_j^*(\beta_j \mid z_j = k) &\propto \exp\left(-\frac{1}{2}d_j\beta_j^2 + t_j\beta_j\right)\exp\left(-\frac{\beta_j^2}{2\sigma_k^2}\right) \\
&\propto \exp\left[-\frac{1}{2}\left(d_j + \sigma_k^{-2}\right)\beta_j^2 + t_j\beta_j\right] \\
&\propto \exp\left[-\frac{1}{2}\left(d_j + \sigma_k^{-2}\right)\left(\beta_j - \frac{t_j}{d_j + \sigma_k^{-2}}\right)^2\right] \\
q_j^*(\beta_j \mid z_j = k) &= \mathcal{N}(\mu_{jk}^*, v_{jk}^*)
\end{aligned} \tag{S18}$$

with the updated mean $\mu_{jk}^*$ and variance $v_{jk}^*$ given by simple functions of the scalars $d_j$ and $t_j$ together with the prior precision $\sigma_k^{-2}$,

$$\mu_{jk}^* = \frac{t_j}{d_j + \sigma_k^{-2}}, \qquad v_{jk}^* = (d_j + \sigma_k^{-2})^{-1}. \tag{S19}$$

The SNP responsibilities can be updated by applying Bayes’ rule to the variational approximation and, again, combining Gaussian densities:

$$\begin{aligned}
\gamma_{jk} \leftarrow q(z_j = k) &\propto \pi_k \int p(\beta_j \mid z_j = k)\, \mathcal{L}(\beta_j)\, d\beta_j \\
&\propto \pi_k \int \exp\left(-\frac{\beta_j^2}{2\sigma_k^2}\right) \exp\left(-\frac{1}{2} d_j \beta_j^2 + t_j \beta_j\right) d\beta_j \\
&\propto \pi_k\, \mathcal{N}(\zeta_j; 0, d_j \sigma_k^2 + 1),
\end{aligned} \tag{S20}$$

where $\mathcal{L}(\beta_j)$ denotes the portion of the likelihood that depends on $\beta_j$ (see equation S16) and $\zeta_j = t_j/\sqrt{d_j}$ is the standardized test statistic (a Wald $z$-score under the null). The equivalence between the Gaussian integral and the expression above follows from the Wakefield approximation [11], which treats $\zeta_j$ as a sufficient statistic for $\beta_j$, and corresponds to treating the SNP effect as if it were estimated from a single datum with sampling variance $1/d_j$. Notably the responsibility is related to the Wakefield Bayes factor $\mathrm{BF}_k = \mathcal{N}(\zeta_j; 0, s_k)/\mathcal{N}(\zeta_j; 0, 1)$ with $s_k = d_j \sigma_k^2 + 1$; in particular, $\gamma_{jk} \propto \pi_k \mathrm{BF}_k$. For numerical stability, responsibilities are normalized in log-sum-exp form.

The variational posterior mean of $\beta_j$ can be obtained by simply averaging the component-specific means with respect to the responsibilities:

$$\mathbb{E}[\beta_j] = \sum_k \gamma_{jk} \mu_{jk}. \tag{S21}$$

Computing $d_j$ exactly would require a linear solve in $\mathbf{V}$ for every SNP, so each stage approximates it. In Stage 1, $\mathbf{V} = \sigma^2 \mathbf{I}$, so with standardized genotypes $d_j = n/\sigma^2$. In the joint stage, we follow BOLT-LMM [2] and use the constant $d_j \approx \mathrm{tr}(\mathbf{V}^{-1})$, refreshing the whitened residual $\tilde{\mathbf{r}} = \mathbf{V}^{-1}\mathbf{r}$ once per sweep. After each sweep, the mixture weights are updated as $\pi_k = \frac{1}{p} \sum_j \gamma_{jk}$ and, in Stage 1, $\sigma^2$ is updated as $\mathbf{r}^\top \mathbf{r}/n$. Updates are damped for stability. Because the coordinate updates can settle into a limit cycle, with individual SNPs oscillating between mixture components, we report a Polyak–Ruppert average of each $\mathbb{E}[\beta_j]$ over the later sweeps rather than its final value.

The segment weights $\{w_s^2\}$ enter the ELBO through $\mathbf{V}$. Dropping the trace term from equation S10, which is negligible in a polygenic setting (similar to [2,5]), we obtain a REML-style score for each segment $s$,

$$\begin{aligned}
\frac{\partial \mathcal{L}}{\partial w_s^2} &\approx -\frac{1}{2} \frac{\partial}{\partial w_s^2} \left[\log |\mathbf{V}| + \mathbf{r}^\top \mathbf{V}^{-1} \mathbf{r}\right] \\
&= -\frac{1}{2} \left[\mathrm{tr}(\mathbf{V}^{-1} \mathbf{G}_s) - \mathbf{r}^\top \mathbf{V}^{-1} \mathbf{G}_s \mathbf{V}^{-1} \mathbf{r}\right] = \frac{1}{2}(A_s - B_s),
\end{aligned} \tag{S22}$$

where

$$A_s = \tilde{\mathbf{r}}^\top \mathbf{G}_s \tilde{\mathbf{r}}, \qquad B_s = \mathrm{tr}(\mathbf{V}^{-1} \mathbf{G}_s). \tag{S23}$$

In principle, this score could be used to update the responsibilities $\rho_{sm}$. When $S \gg n$, however, it is too small to move $\rho_{sm}$ away from the prior. We therefore update a point estimate of each $w_s^2$ directly, and use it in place of $\mathbb{E}[w_s^2]$,

$$w_s^2 \;\leftarrow\; w_s^2 \cdot \frac{A_s}{B_s}, \tag{S24}$$

which has its fixed point at the REML moment condition $A_s = B_s$. Null segments shrink toward a small floor, and active segments grow until their score vanishes. The traces $B_s$ are estimated stochastically (see **Matrix-free computation for large samples**). With equal weights, as in the main text, the update becomes the standard EM update for $\sigma_g^2$. In that case, when the eigendecomposition of $\mathbf{K}$ is available, $\sigma_g^2$ is instead found by a one-dimensional search of the profile likelihood, as in EMMA [12]. After convergence, segments can be classified as active or null by a logistic function of $\log w_s^2$, shifted by the prior log-odds of activity.

The nongenetic variance $\sigma^2$ is updated in the same way. Its REML-style score is

$$\frac{\partial \mathcal{L}}{\partial \sigma^2} = -\frac{1}{2}\left[\mathrm{tr}(\mathbf{V}^{-1}) - \tilde{\mathbf{r}}^\top \tilde{\mathbf{r}}\right] = \frac{1}{2}(A_0 - B_0), \qquad A_0 = \tilde{\mathbf{r}}^\top \tilde{\mathbf{r}}, \quad B_0 = \mathrm{tr}(\mathbf{V}^{-1}), \tag{S25}$$

which leads to the update

$$\sigma^2 \leftarrow \sigma^2 \cdot \frac{A_0}{B_0}. \tag{S26}$$

In Stage 2, these updates are iterated a fixed number of times, and the reported values of $\{w_s^2\}$ and $\sigma^2$ are Polyak–Ruppert averages over the later iterations. In the optional joint stage, each iteration performs one solve for $\tilde{\mathbf{r}}$, one sweep over the SNP effects, and one update of $\{w_s^2\}$ and $\sigma^2$, with damping of the $\sigma^2$ update to prevent oscillation.

### Supplementary Tables

| Method | Seconds[a] | Model fitted |
| --- | ---: | --- |
| GCTA | 1.5 | typed-SNP GRM, REML + BLUP |
| tsLMM | 5.3 | span-weighted eGRM ARG-LMM |
| hapla | 9.4 | windowed haplotype clusters |
| SARGENT-S[b] | 18.9 | sparse typed-SNP fixed effects |
| SARGENT-A[b] | 21.4 | uniform ARG kinship, BLUP |
| SARGENT[b] | 47.7 | fixed + ARG, fitted jointly |
| BayesR | 65.3 | typed-SNP mixture prior, MCMC |
| BSLMM | 228.6 | sparse fixed + polygenic SNP random |

[a] Wall-clock time for one complete run, including model fitting and scoring the test sample.
[b] Includes building and decomposing the eGRM rather than reading a cached copy.

**Supplementary Table S1: Runtime by method.** For illustration, runtimes are shown for a single simulated data set ($n_{\text{train}} = 1000$, $n_{\text{test}} = 500$, $L = 500$ kb, 1,741 local trees, 1,798 typed variants, $\varphi = 0$). Each program was allocated two cores on an otherwise idle HPE ProLiant DL380 Gen10 server, with all threading libraries capped accordingly so that the rows are directly comparable.

**Supplementary Table S2: Sizes of the genome-wide data sets.**

| | Real AoU (10k) | Sim, 100k GWAS | |
| --- | --- | --- | --- |
| | | Whole ARG | 10k panel |
| Individuals | 10,002 | 109,990 | 9,990 |
| Haplotypes | 20,004 | 219,980 | 19,980 |
| Sites in ARG | 166,705,892 | 102,975,219 | 77,629,616 |
| Trees | 44,045,088 | 49,480,393 | 37,974,825 |
| Genome covered (Gb) | 2.75 | 2.88 | 2.88 |
| Typed SNPs used for prediction | 1,047,559 | 1,053,921 | 1,053,921 |

**Supplementary Table S3: Training and test sets by ancestry group and trait.**

| | | Individuals | | | EUR→EUR | | EUR→AFR | | EUR→AMR | |
| --- | --- | --- | --- | --- | --- | --- | --- | --- | --- | --- |
| Data | Trait | EUR | AFR | AMR | Train | Test | Train | Test | Train | Test |
| All of Us (Controlled Tier v8), 10,002 individuals with short-read WGS | | | | | | | | | | |
| | Panel (all) | 3,439 | 3,257 | 3,306 | – | – | – | – | – | – |
| | Height | 3,438 | 3,256 | 3,304 | 2,750 | 688 | 3,438 | 3,256 | 3,438 | 3,304 |
| | LDL cholesterol | 3,297 | 3,249 | 3,295 | 2,638 | 659 | 3,297 | 3,249 | 3,297 | 3,295 |
| | HDL cholesterol | 3,277 | 3,159 | 3,279 | 2,622 | 655 | 3,277 | 3,159 | 3,277 | 3,279 |
| | Total bilirubin | 3,136 | 3,049 | 3,164 | 2,509 | 627 | 3,136 | 3,049 | 3,136 | 3,164 |
| | Alkaline phosphatase | 3,154 | 3,114 | 3,236 | 2,523 | 631 | 3,154 | 3,114 | 3,154 | 3,236 |
| | Mean platelet volume | 2,743 | 2,539 | 2,880 | 2,194 | 549 | 2,743 | 2,539 | 2,743 | 2,880 |
| Whole-genome simulation | | | | | | | | | | |
| | Heritability 0.8, 0.5 | 3,440 | 3,250 | 3,300 | 2,752 | 688 | 3,440 | 3,250 | 3,440 | 3,300 |

#### Supplementary Table S4: External GWAS data used for All of Us.

**(A) GWAS summary statistics**

| Trait | Study | Cohort | Ancestry, $N$ | Database / accession |
| --- | --- | --- | --- | --- |
| Height | Yengo et al. 2022 [13] | GIANT (excluding 23andMe) | European, 1,597,374 | GWAS Catalog GCST90245992 |
| Total bilirubin | Mbatchou et al. 2021 [14] | UK Biobank (field 30840) | British ancestry, 388,303 | GWAS Catalog GCST90014012 |
| HDL cholesterol | Graham et al. 2021 [15] | GLGC | European, 1,320,016 | GLGC 2021 EUR results; GWAS Catalog GCST90239652 |
| LDL cholesterol | Graham et al. 2021 [15] | GLGC | European, 1,320,016 | GLGC 2021 EUR results; GWAS Catalog GCST90239658 |
| Alkaline phosphatase | Mbatchou et al. 2021 [14] | UK Biobank (field 30610) | British ancestry, 389,883 | GWAS Catalog GCST90013991 |
| Mean platelet volume | Mbatchou et al. 2021 [14] | UK Biobank (field 30100) | British ancestry, 396,616 | GWAS Catalog GCST90013981 |

**(B) Polygenic score weights (GWAS PRS)**

| Trait | Study | Method | Variants | Training data | Database / ID |
| --- | --- | --- | --- | --- | --- |
| Height | Yengo et al. 2022 [13] | SBayesC (GCTB 2.0) | 1,099,005 | GIANT EUR GWAS (including 23andMe) | GIANT consortium (EUR weights) |
| Total bilirubin | Privé et al. 2022 [16] | LDpred2-auto | 120,068 | UK Biobank, 391,124 European | PGS Catalog PGS002160 |
| HDL cholesterol | Privé et al. 2022 [16] | LDpred2-auto | 732,902 | UK Biobank, 391,124 European | PGS Catalog PGS002172 |
| LDL cholesterol | Graham et al. 2021 [15] | PRS-CS | 1,119,211 | GLGC European GWAS, 831,666 | PGS Catalog PGS000892 |
| Alkaline phosphatase | Privé et al. 2022 [16] | LDpred2-auto | 874,365 | UK Biobank, 391,124 European | PGS Catalog PGS002157 |
| Mean platelet volume | Privé et al. 2022 [16] | LDpred2-auto | 462,934 | UK Biobank, 391,124 European | PGS Catalog PGS002189 |

Methods: LDpred2 [17]; PRS-CS [18]. Databases: GWAS Catalog [19]; PGS Catalog [20].

### Supplementary Figures

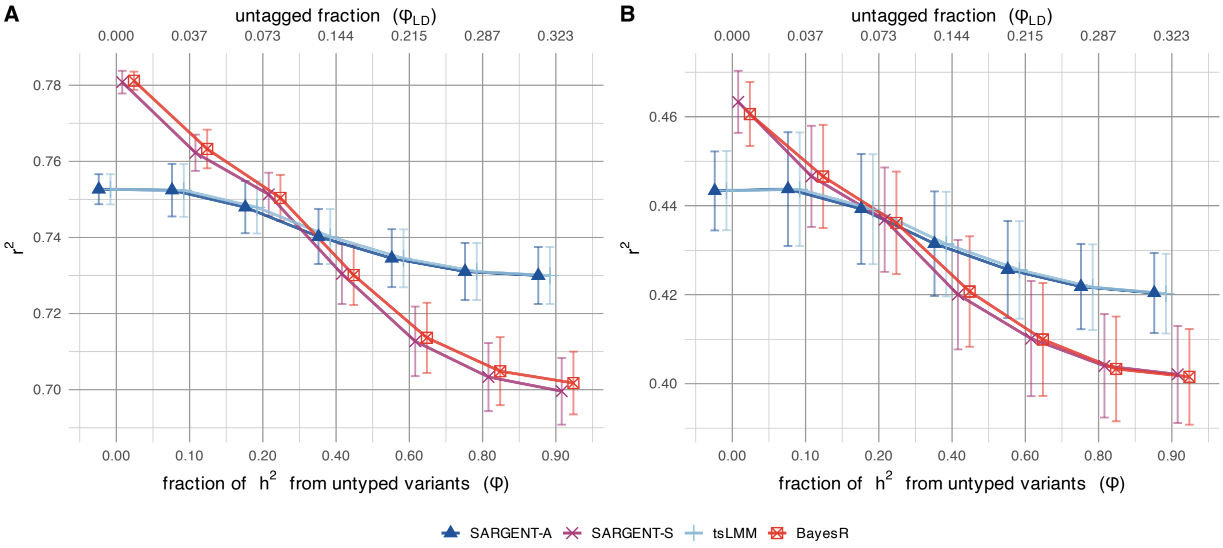


**Supplementary Figure S1: Prediction accuracy for SARGENT-A and SARGENT-S.** Held-out prediction accuracy $r^2$ as a function of the fraction of trait heritability accounted for by untyped variants ($\varphi$). Results are shown for simulated data with total $h^2 = 0.8$ (**A**) and $h^2 = 0.5$ (**B**). This figure focuses on the versions of SARGENT that consider SNPs only (SARGENT-S) or the ARG only (SARGENT-A), showing that SARGENT-S performs similarly to BayesR and SARGENT-A performs similarly to tsLMM, as expected from design. Points represent means over 10 replicates ($\pm 1$ SE) for the CEU population under the stdpopsim out-of-Africa model [21, 22], with $L = 500$ kb, $n_{\text{train}}/n_{\text{test}} = 1000/500$. The small shift along the $x$ axis in matched points is for visualization only.

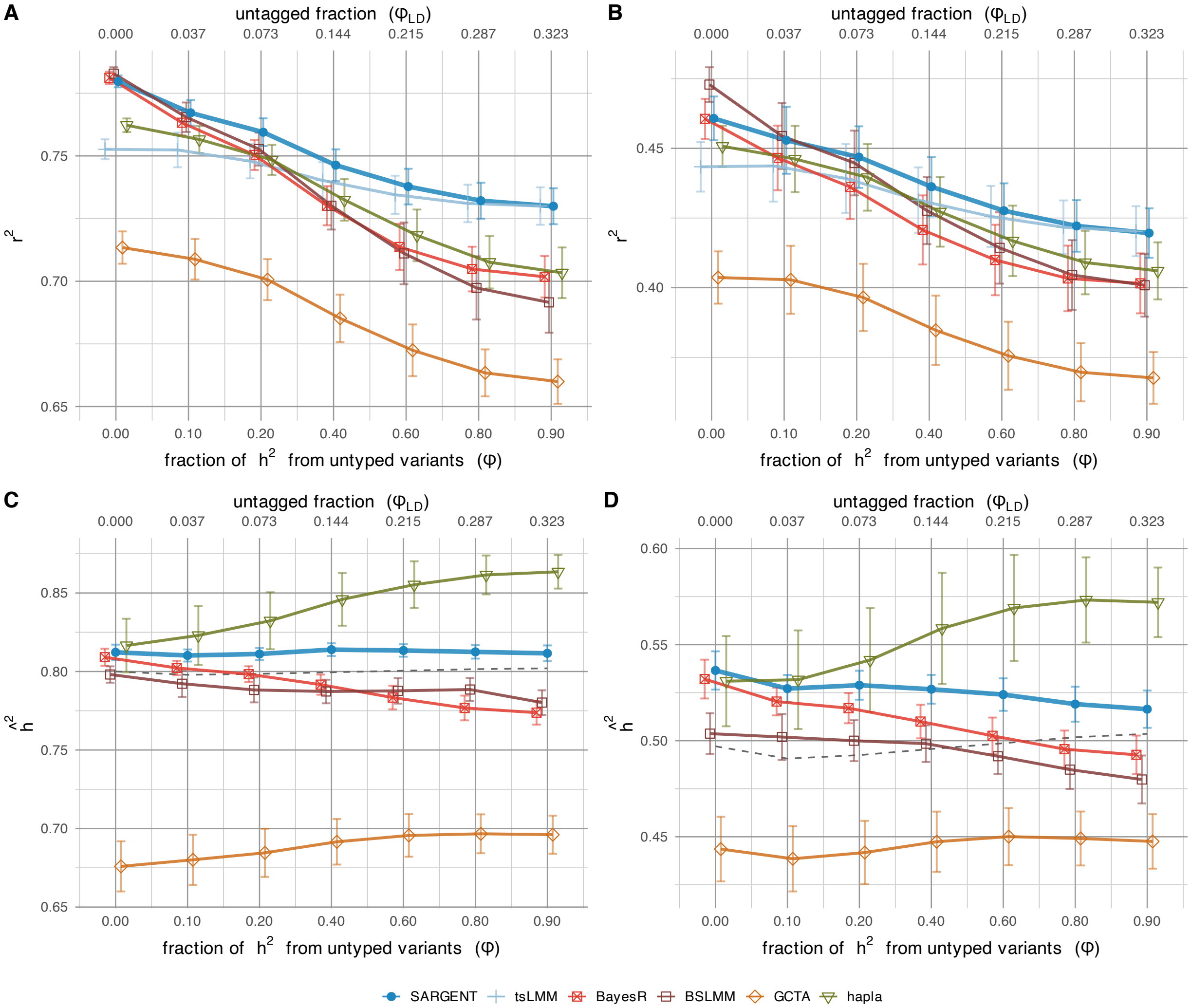



**Supplementary Figure S2: Prediction accuracy and heritability within an ancestry group (simulated data).** Held-out prediction accuracy $r^2$ **(A, B)** and heritability estimates $\hat{h}^2$ **(C, D)** for simulated CEU individuals as a function of the fraction of trait heritability accounted for by variants absent from the typed panel ($\varphi$). Results are shown for simulated data with total $h^2 = 0.8$ (left; **A, C**) and $h^2 = 0.5$ (right; **B, D**). In **C & D**, the dashed line indicates the true $h^2$, which varies slightly from the target value owing to scaling during simulation (**Methods**). In all panels, $\varphi$ (bottom $x$-axis) indicates the share of $h^2$ arising from untyped variants and $\varphi_{\text{LD}}$ (top $x$-axis) indicates the approximate share that cannot be recovered by the best-tagging SNP (see text). tsLMM is omitted from **C & D** because its variance-component $h^2$ uses a different normalization from the others. In all cases, points represent means over 10 replicates ($\pm 1$ SE). Simulations assumed the stdpopsim out-of-Africa model [21, 22], with $L = 500$ kb, $n_{\text{train}}/n_{\text{test}} = 1000/500$. Notice that panels **A&B** are closely related to **Fig. 2A**, but show absolute units and both heritability levels. Panel **C** directly reproduces **Fig. 2B**.

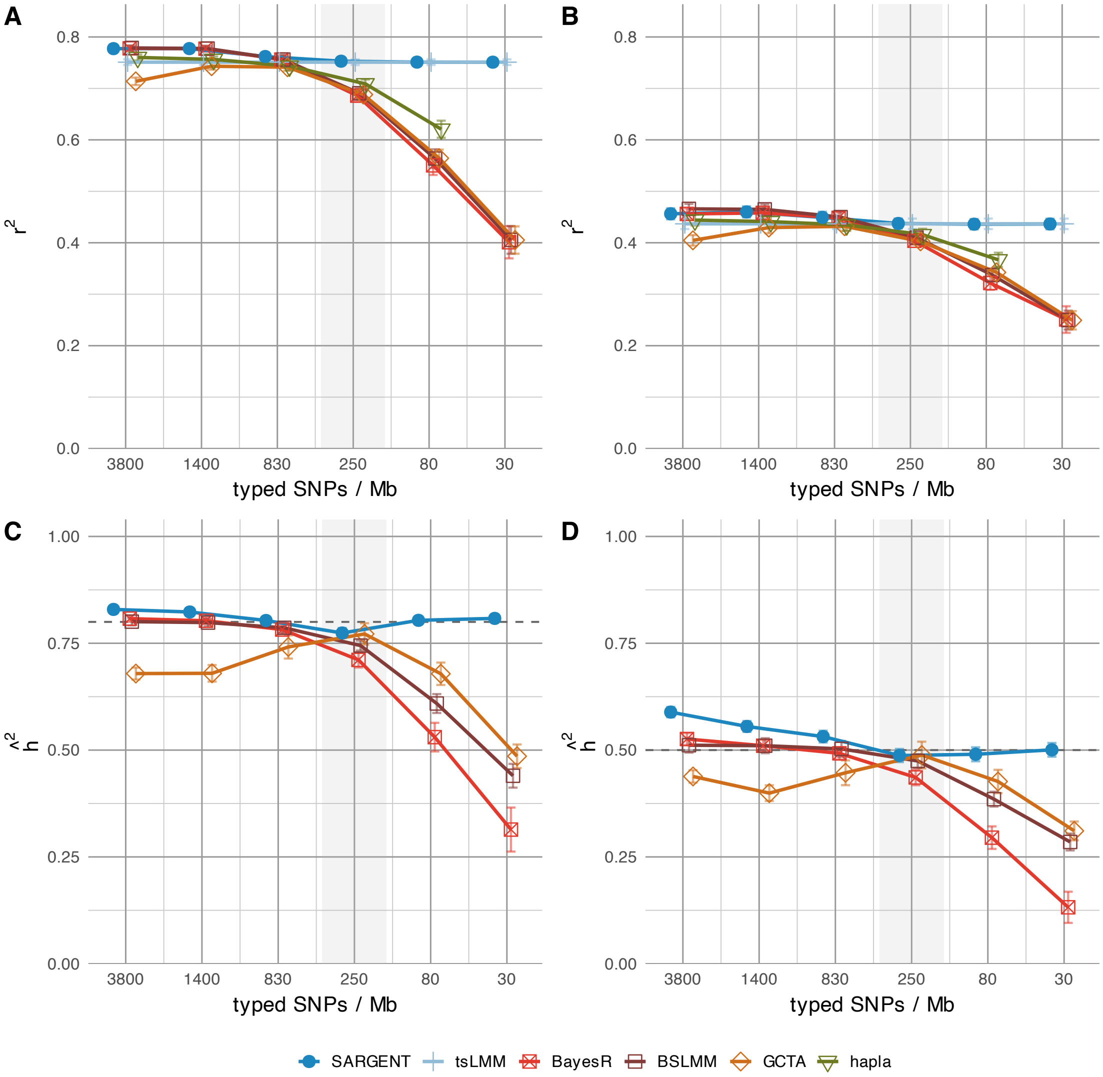



**Supplementary Figure S3: Prediction accuracy and heritability vs. typed-SNP density.** Held-out prediction accuracy $r^2$ **(A, B)** and heritability estimates $\hat{h}^2$ **(C, D)** as a function of the density of typed SNPs (SNPs/Mb), for simulated data at total $h^2 = 0.8$ **(A, C)** and $h^2 = 0.5$ **(B, D)**. Points represent means over 10 replicates ($\pm 1$ SE) for the CEU population under the stdpopsim out-of-Africa model [21, 22], with $L = 500$ kb, $n_{\text{train}}/n_{\text{test}} = 1000/500$. The values considered for SNP density ($x$-axis) are meant to approximate real platforms: 3,800 SNPs/Mb (whole-genome sequencing), 1400 (Illumina Omni5), 830 (Omni2.5), 250 (shaded: common arrays such as Illumina GSA $\sim$650K, OmniExpress $\sim$700K, and UK Biobank Axiom $\sim$820K), 80 ($\sim$240K) and 30 ($\sim$90K). Notice that these simulations do not include a separate class of SV-like causal variants (as in **Fig. 2**); here, causal SNPs either are or are not included simply based on sampling density.

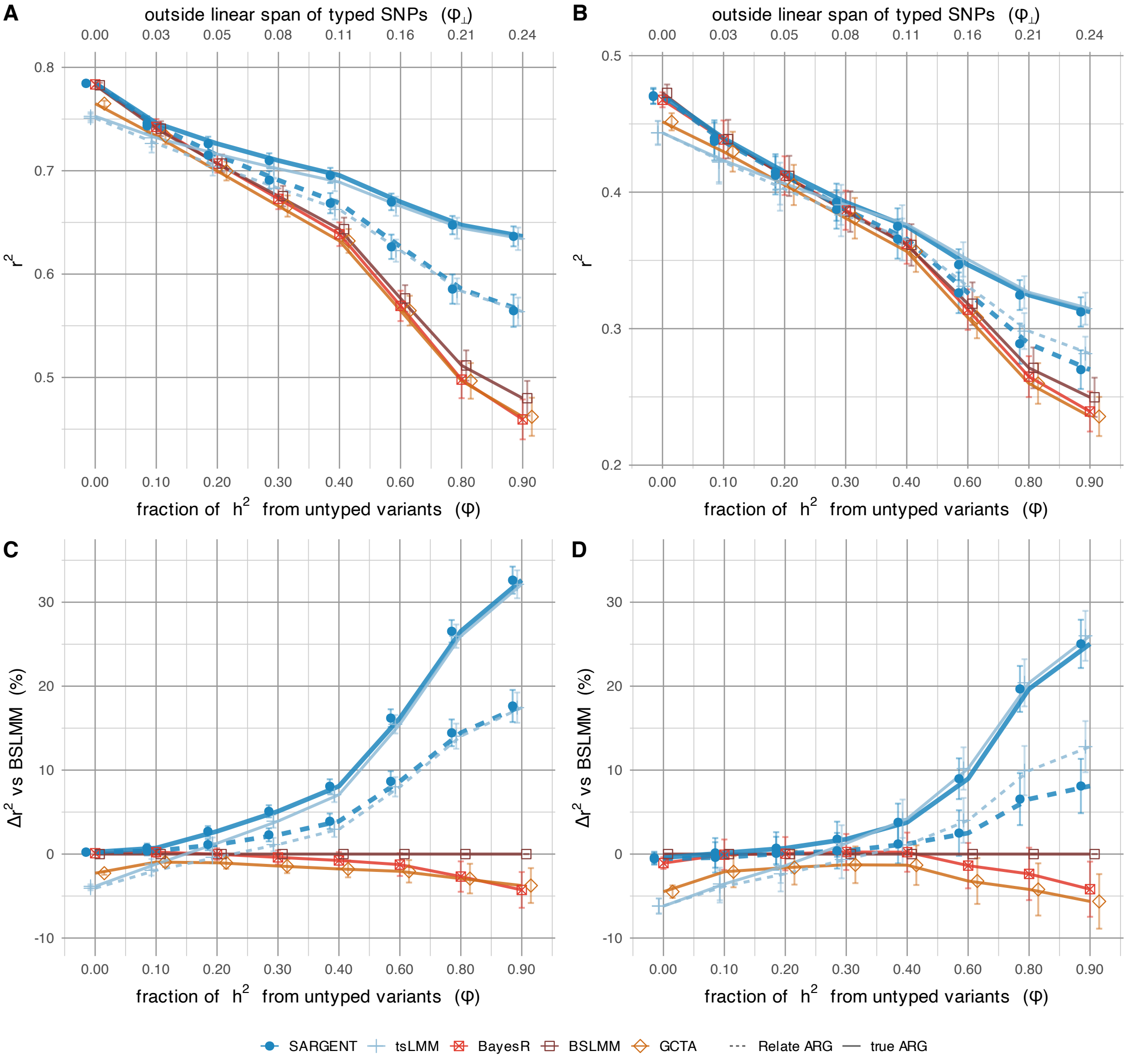


**Supplementary Figure S4: Prediction accuracy when untyped variants are present at low frequency (simulated data).** Held-out prediction accuracy $r^2$ for simulated CEU individuals as a function of the fraction of heritability from untyped variants ($\varphi$, bottom axis), when the 40 untyped causal variants have MAF 0.5–1% and the typed panel consists of all SNVs with MAF $\geq 1\%$ (see **Supplementary Methods**). Results are shown for total $h^2 = 0.8$ (**A, C**) and $h^2 = 0.5$ (**B, D**), in terms of both absolute $r^2$ (**A, B**) and $r^2$ relative to BSLMM. Line types indicate use of either the true (solid) or a Relate-reconstructed (dashed) ARG for SARGENT and tsLMM. The top axis shows the fraction of genetic variance outside the linear span of the typed SNPs ($\varphi_\perp$), estimated from separate reference samples (20,000/5,000 individuals; 3 replicates per value). Points represent means over 10 replicates ($\pm 1$ SE), with the same replicates at every value of $\varphi$. Simulations assumed the stdpopsim out-of-Africa model [21, 22], with $L = 500$ kb and $n_{\text{train}}/n_{\text{test}} = 1000/500$.

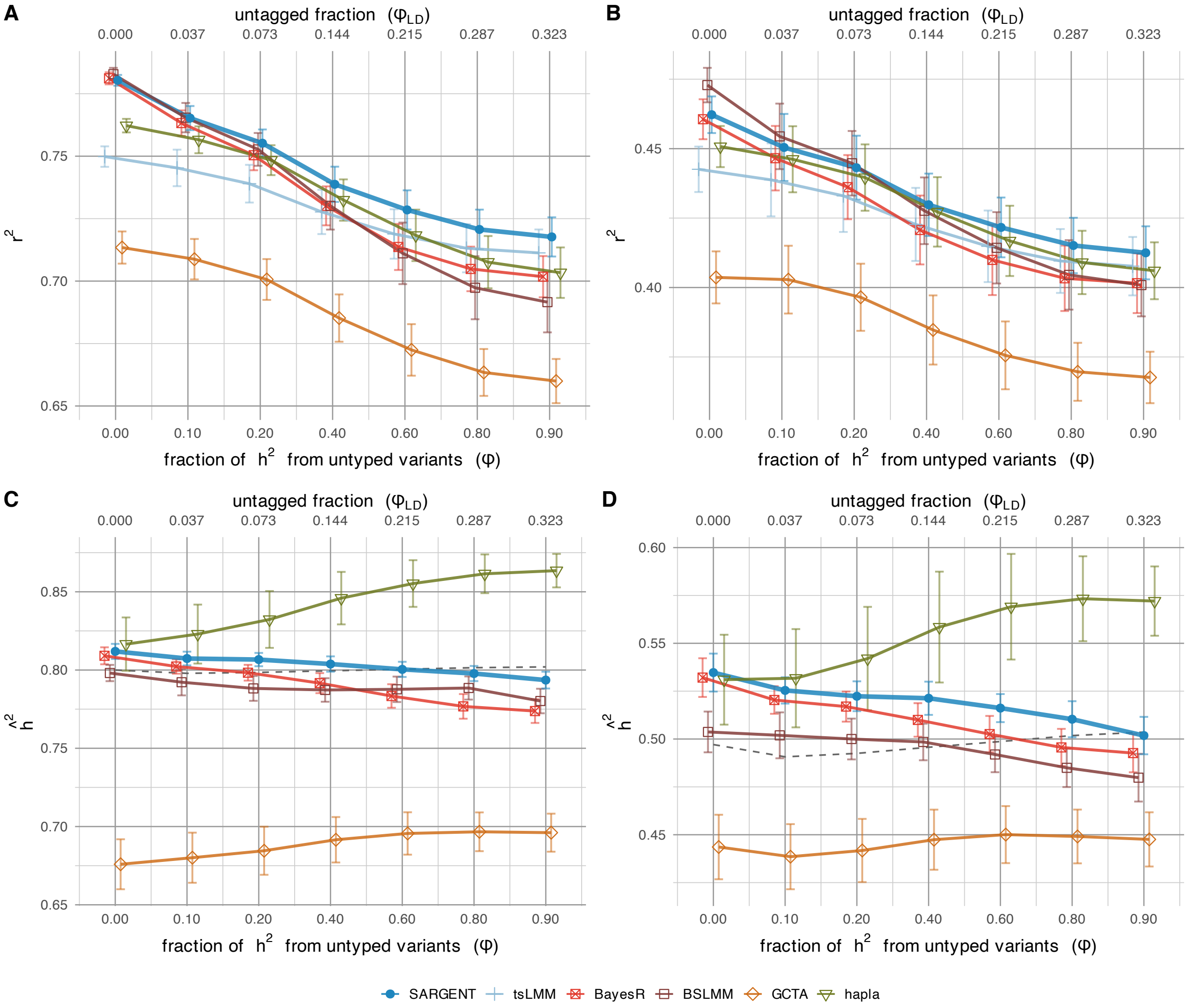


**Supplementary Figure S5: Prediction accuracy and heritability for reconstructed ARGs.** This figure exactly mirrors **Supplementary Fig. S2** except that ARGs were reconstructed from sequence data using Relate. Only typed SNPs were considered for reconstruction.

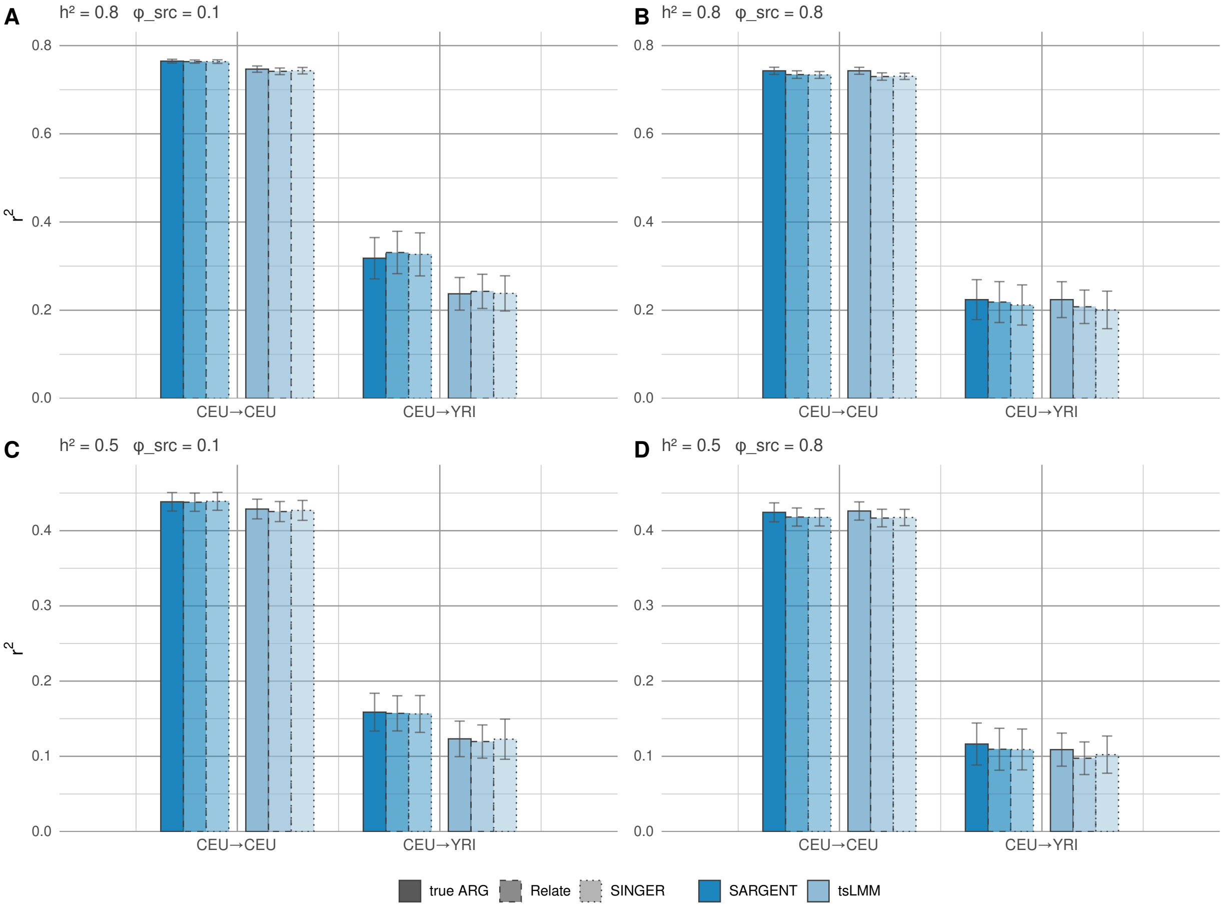


**Supplementary Figure S6: Prediction accuracy for Relate vs. SINGER.** Held-out prediction accuracy ($r^2$) for SARGENT and tsLMM with respect to the true simulated ARG (dark blue), an ARG reconstructed with Relate (medium blue, dashed), and an ARG reconstructed with SINGER [23] (light blue, dotted). Results are shown for total $h^2 = 0.8$ (**A**, **B**) vs. $h^2 = 0.5$ (**C**, **D**); and for $\varphi = 0.10$ (**A**, **C**) vs. $\varphi = 0.80$ (**B**, **D**). In each panel, results are shown both for cases of training and testing within CEU (left group), and cases of training in CEU and testing in YRI (right group), all with $n_{\text{train}} = 1000$, $n_{\text{test}} = 500$. As in previous experiments, sequence lengths were $L = 500\,\text{kb}$ and identical causal effects were assumed for both ancestry groups. Bars represent means over 10 seeds ($\pm 1$ SE). SINGER was run for 3,000 MCMC iterations, and evaluation was carried out with the final sample only.

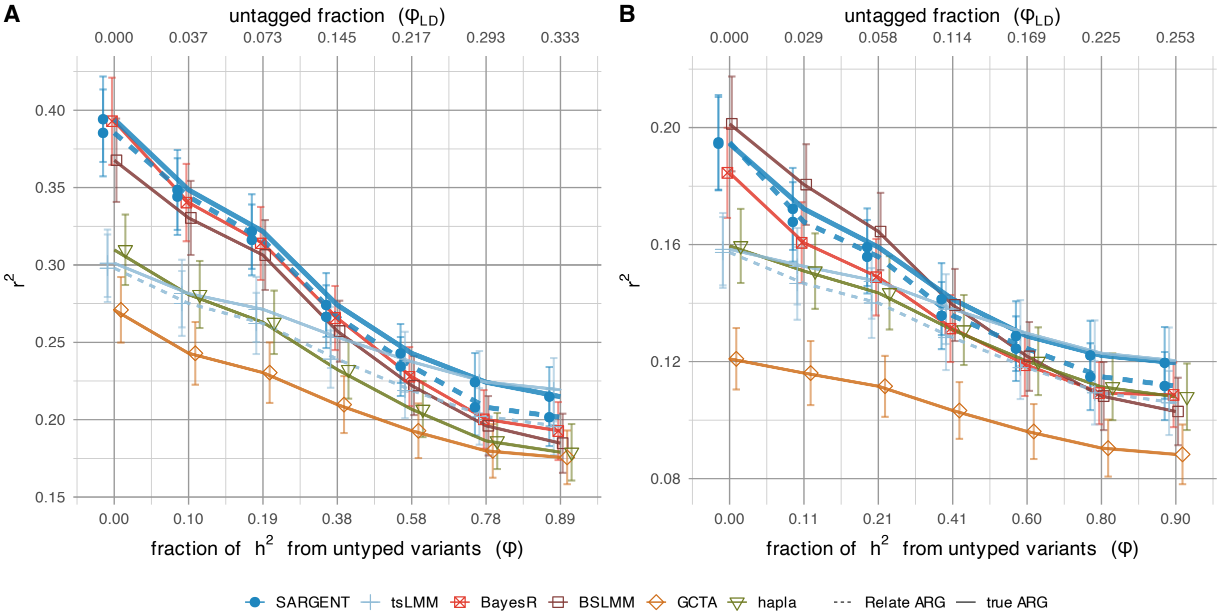



**Supplementary Figure S7: Cross-ancestry prediction accuracy (simulated data).** Held-out prediction accuracy $r^2$ in 500 YRI individuals after training on 1,000 CEU individuals from the same simulations, as a function of the fraction of trait heritability accounted for by untyped variants ($\varphi$), at **(A)** high ($h^2 = 0.8$) and **(B)** moderate ($h^2 = 0.5$) total heritability. Line types indicate use of either the true (solid) or a Relate-reconstructed (dashed) ARG for SARGENT and tsLMM. Points represent means over 40 replicates ($\pm 1$ SE). Note the differing $y$-axis scales in **A** and **B**. Simulations assumed the stdpopsim out-of-Africa model [21,22] with $L = 500$ kb, and causal effects are assumed to be identical in both populations. See **Fig. S9** for additional cross-ancestry transfers. Notice that panel **A** shows the same data as **Fig. 2C** but in absolute units.

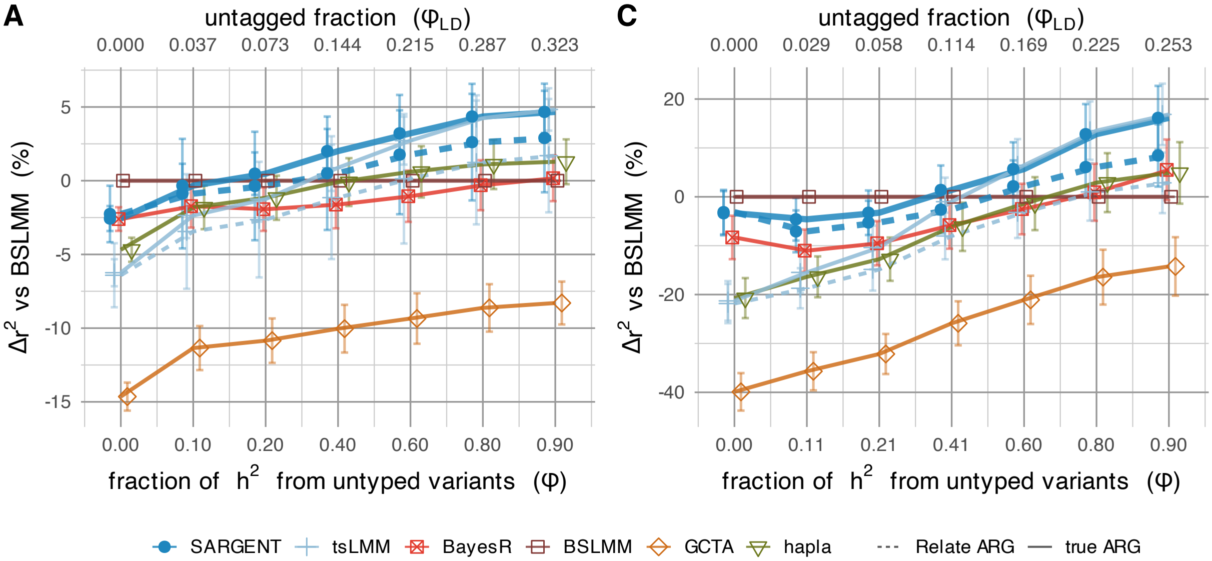


**Supplementary Figure S8: Prediction accuracy at total $h^2 = 0.5$, as a percent increase over BSLMM.** This figure reproduces **Fig. 2A&C** at moderate total heritability ($h^2 = 0.5$) instead of high total heritability ($h^2 = 0.8$). **(A)** Held-out prediction accuracy within an ancestry group (CEU); **(C)** the same quantity for a CEU→YRI transfer, in both cases as the percent increase in $r^2$ relative to BSLMM. Line types indicate use of either the true (solid) or a Relate-reconstructed (dashed) ARG for SARGENT and tsLMM. Points represent means over 10 **(A)** or 40 **(C)** replicates ($\pm 1$ SE). Note the differing $y$-axis scales in **A** and **C**. All other simulation parameters are as in **Fig. 2**.

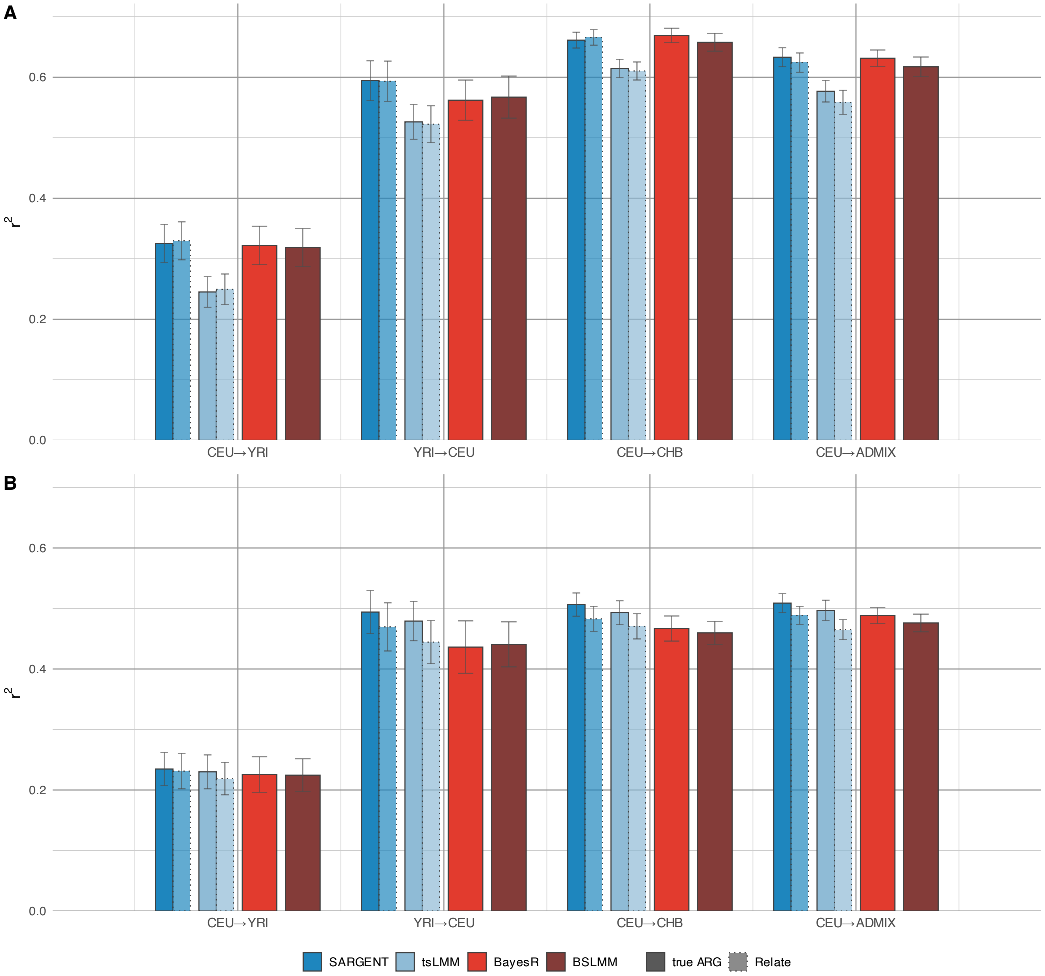


**Supplementary Figure S9: Prediction accuracy for various cross-ancestry transfers (high heritability).** Held-out prediction accuracy ($r^2$) for the CEU→YRI (see also **Fig. 2**), YRI→CEU, and CEU→CHB transfers, as well as a transfer from CEU to a simulated admixed group (ADMIX; see **Methods**). Results are shown for **(A)** low ($\varphi = 0.10$) and **(B)** high ($\varphi = 0.58$) rates of untyped variants. In each case, total $h^2 = 0.8$, $L = 500\,\text{kb}$, $n_{\text{train}} = 1{,}000$ and $n_{\text{test}} = 500$, with identical causal effects across populations. In the cases of SARGENT and tsLMM, a second bar (lighter color) shows the effect of using an ARG reconstructed by Relate in place of the true ARG (darker color).

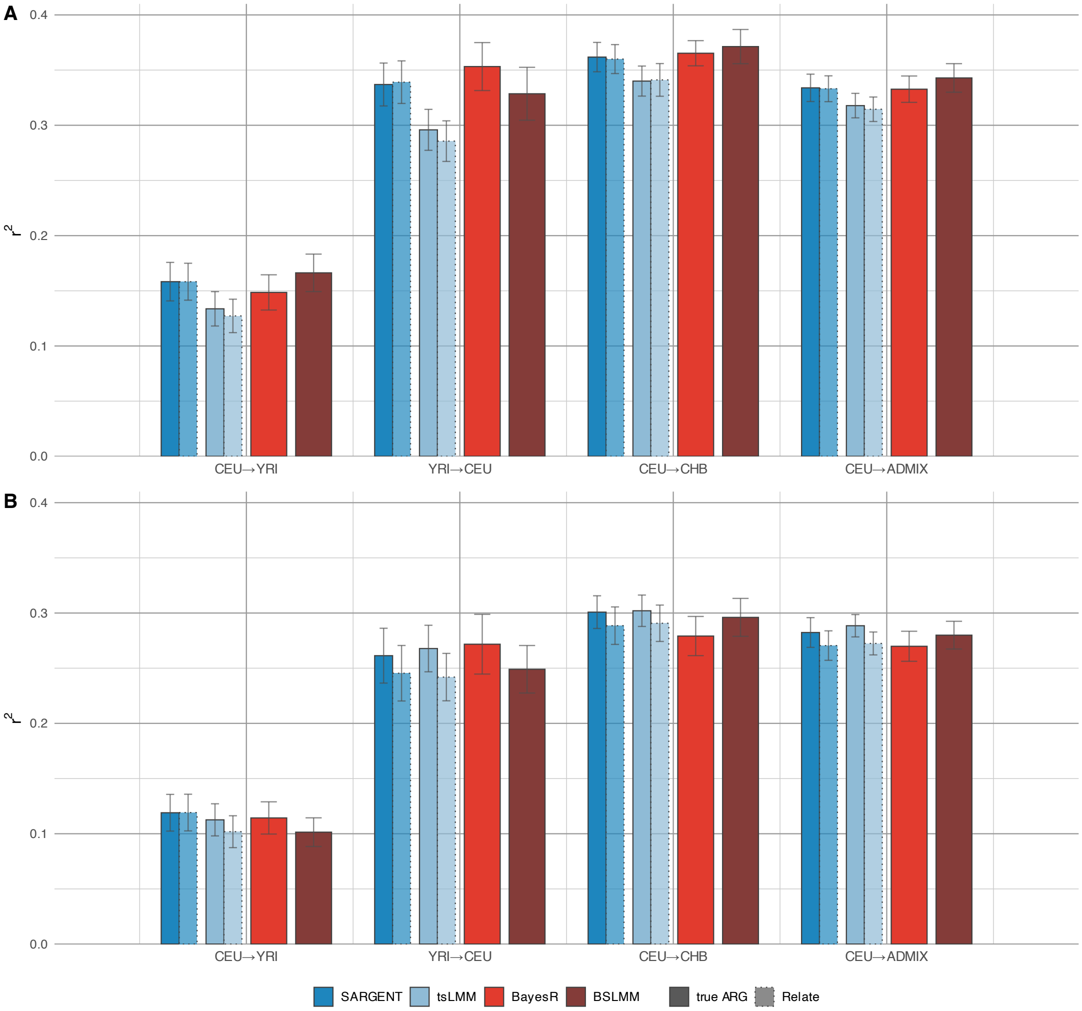


**Supplementary Figure S10: Prediction accuracy for various cross-ancestry transfers (moderate heritability).** This figure exactly mirrors **Supplementary Fig. S9** but with moderate total heritability ($h^2 = 0.5$) instead of high total heritability ($h^2 = 0.8$).

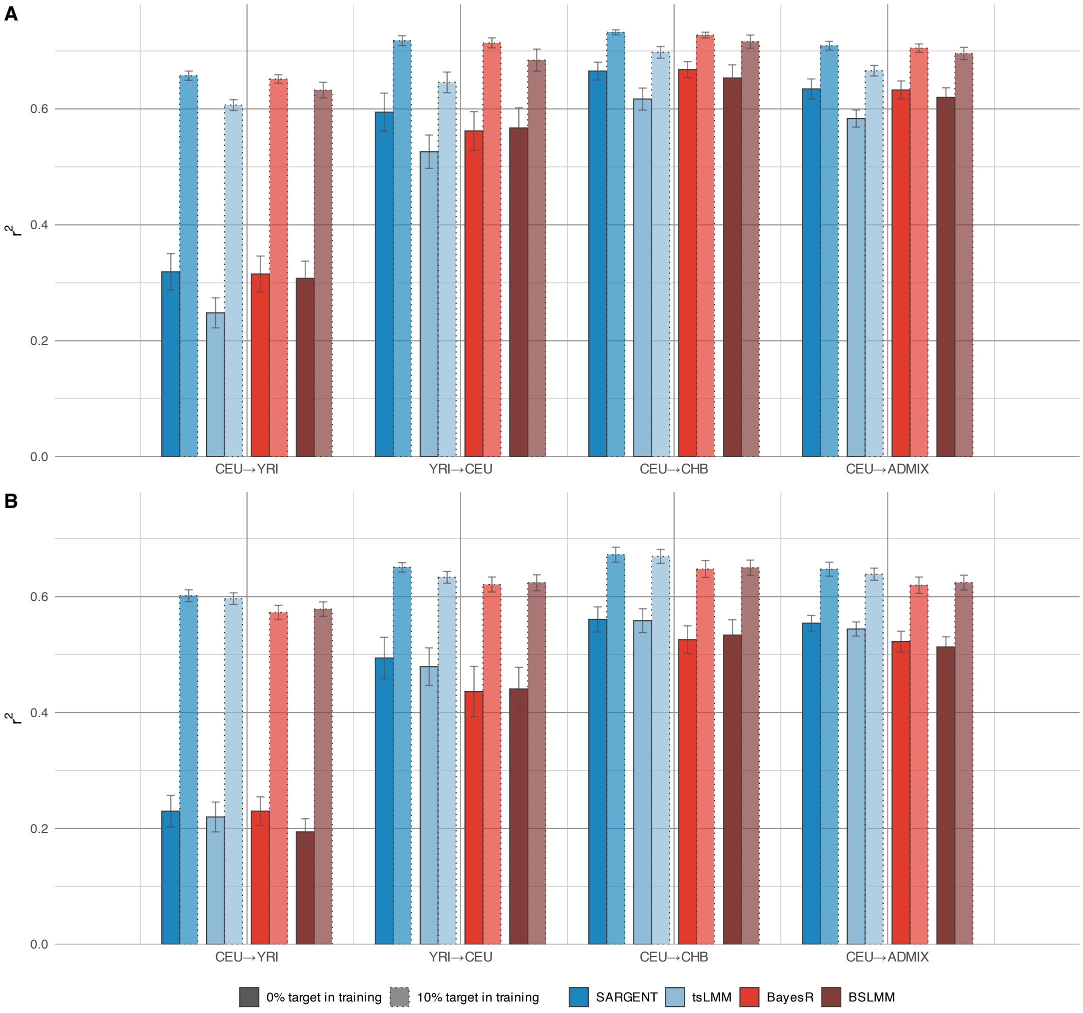


**Supplementary Figure S11: The effect of mixed training sets on cross-ancestry transfer.** This figure mirrors **Supplementary Fig. S9** but in addition to the standard case where the training and testing sets are drawn from separate ancestry groups (dark bars; repeated from **Supplementary Fig. S9**), it shows the effect of including some representatives of the target group in the training set (at 10% of training samples; light bars). These representatives of the target group do not overlap the ones used for testing. Because the two training compositions require separate simulations, dark and light bars come from independent replicates rather than paired ones. The effects of ARG reconstruction are not shown in this case.

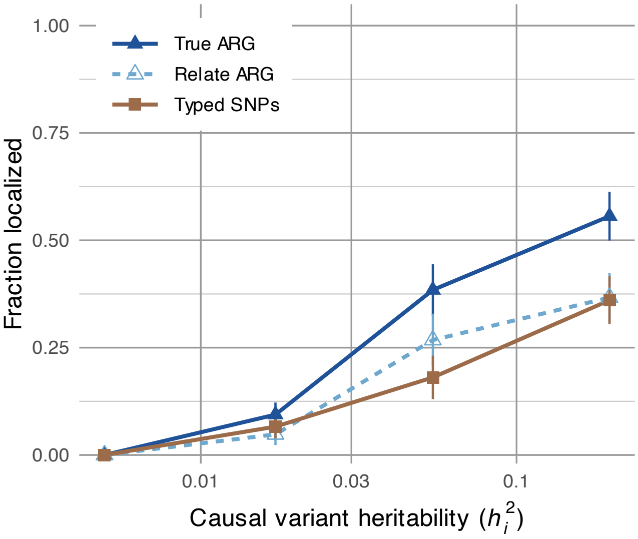


**Supplementary Figure S12: Localization of well-tagged untyped causal variants (simulated data).** As in **Fig. 2**, but with the untyped causal variants left at their natural frequencies (MAF $\geq 0.02$) rather than drawn at MAF 0.5–1%, so that the typed panel tags them well. At this density 92% have a typed SNP reaching $r^2 \geq 0.8$ with their carrier vector, against 46% for the variants of **Fig. 2**. All other simulation parameters are unchanged. Points represent means over the replicates contributing a variant to each bin (25–40 of 40; $\pm 1$ SE, clustered by replicate).

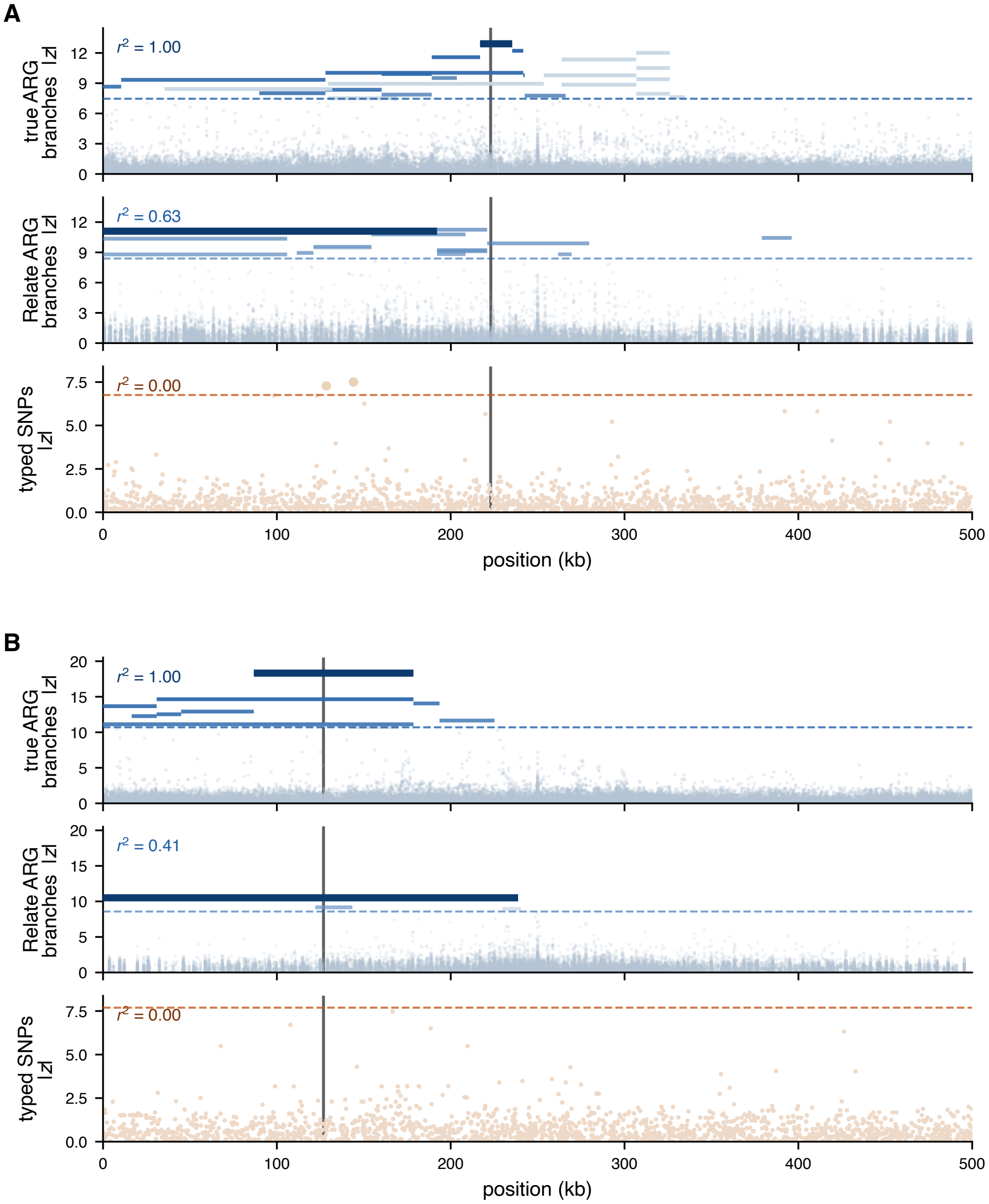


**Supplementary Figure S13: Branch scores in two example regions (simulated data).** Scores for the true ARG (top), the Relate-inferred ARG (middle), and typed SNPs (bottom) along two independent 500 kb regions, with the two ARG tracks sharing a $|z|$ scale. Branches significant at the 5% family-wise level are shown as bars spanning the corresponding intervals and others as points, shaded by $r^2$ (vertical line). The best-matching significant unit in each track is given a thick bar. The region in **(A)** contains four untyped causal variants and the region in **(B)** contains sixteen, with the marked variant carrying about 30% of heritability in each case. Simulations used 1,000/500 CEU individuals, $L = 500$ kb, $h^2 = 0.8$ carried entirely by untyped variants at MAF 0.5–1% (**Methods**).

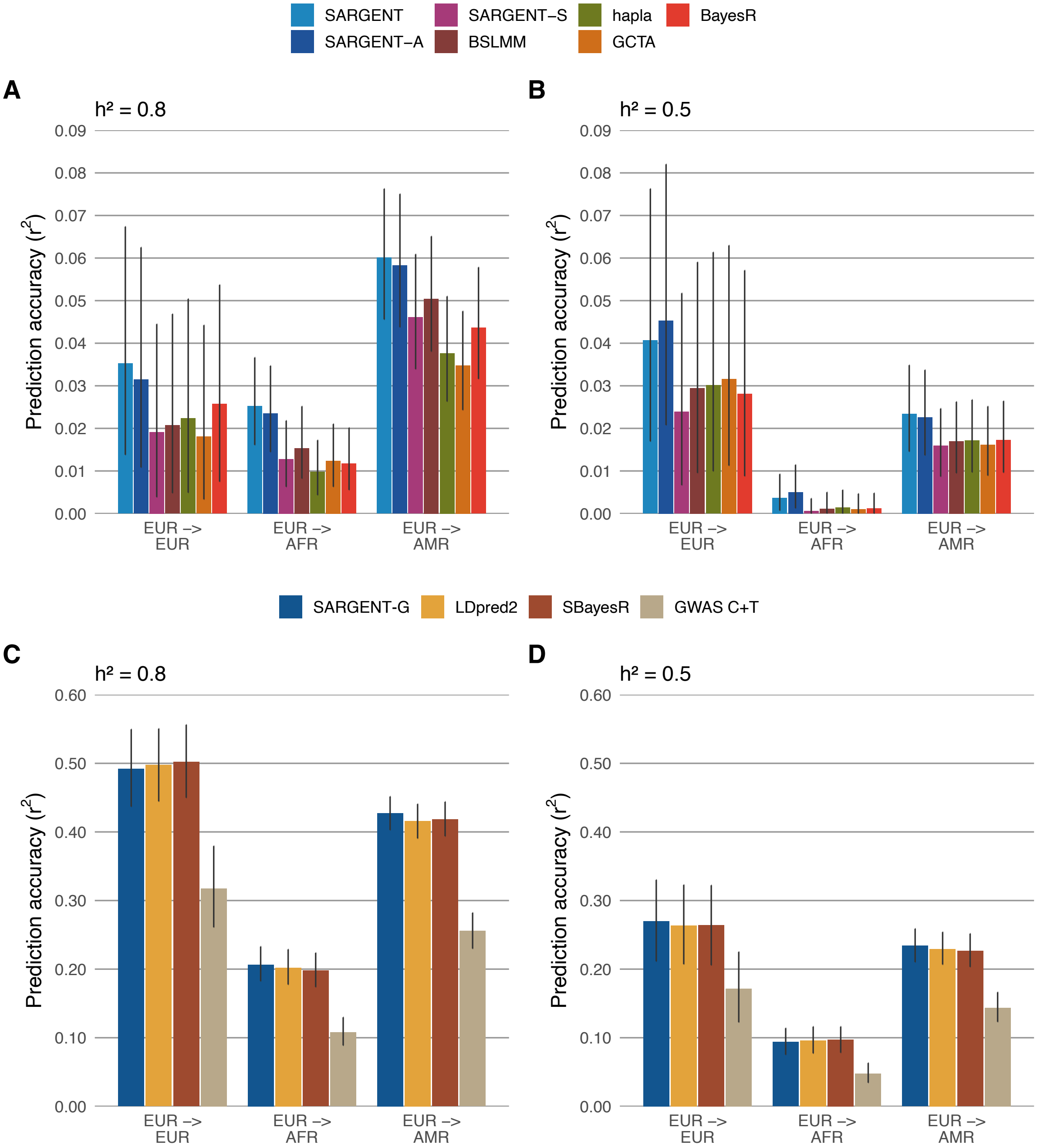


**Supplementary Figure S14: Prediction accuracy in whole-genome simulations.** Held-out prediction accuracy ($r^2$) within the European ancestry group (EUR→EUR) and across ancestry groups (EUR→AFR, EUR→AMR). **(A, B)** Methods using individual-level data only: SARGENT, SARGENT-A, SARGENT-S, BSLMM, hapla, GCTA and BayesR. **(C, D)** Methods using summary statistics from a simulated GWAS of 100,000 EUR individuals: SARGENT-G, LDpred2, SBayesR and GWAS C+T (clumping and thresholding of the simulated GWAS). **(A, C)** Total $h^2 = 0.8$. **(B, D)** Total $h^2 = 0.5$, using the same genetic values as (A, C). Error bars, 95% bootstrap confidence intervals (2,000 resamples of the test individuals). Simulations covered all 22 autosomes under the `AmericanAdmixture_4B18` model, with causal variants drawn from sites with MAF above 1% and typed SNPs at HapMap3 positions (**Methods**). Training and test sets are given in **Supplementary Table S3**.

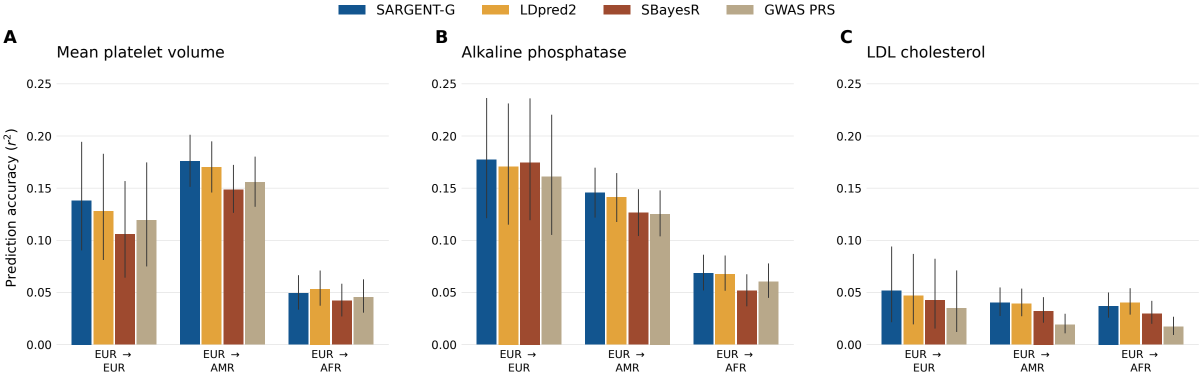


**Supplementary Figure S15: Prediction accuracy for additional traits (All of Us data).** Held-out prediction accuracy ($r^2$, squared Pearson correlation) within the European ancestry group (EUR→EUR) and across ancestry groups (EUR→AMR, EUR→AFR) for **(A)** mean platelet volume, **(B)** alkaline phosphatase and **(C)** LDL cholesterol. Methods are as in **Fig. 5**: SARGENT with GWAS summary statistics (SARGENT-G), LDpred2, SBayesR, and a published polygenic score (GWAS PRS). Error bars, 95% bootstrap confidence intervals.

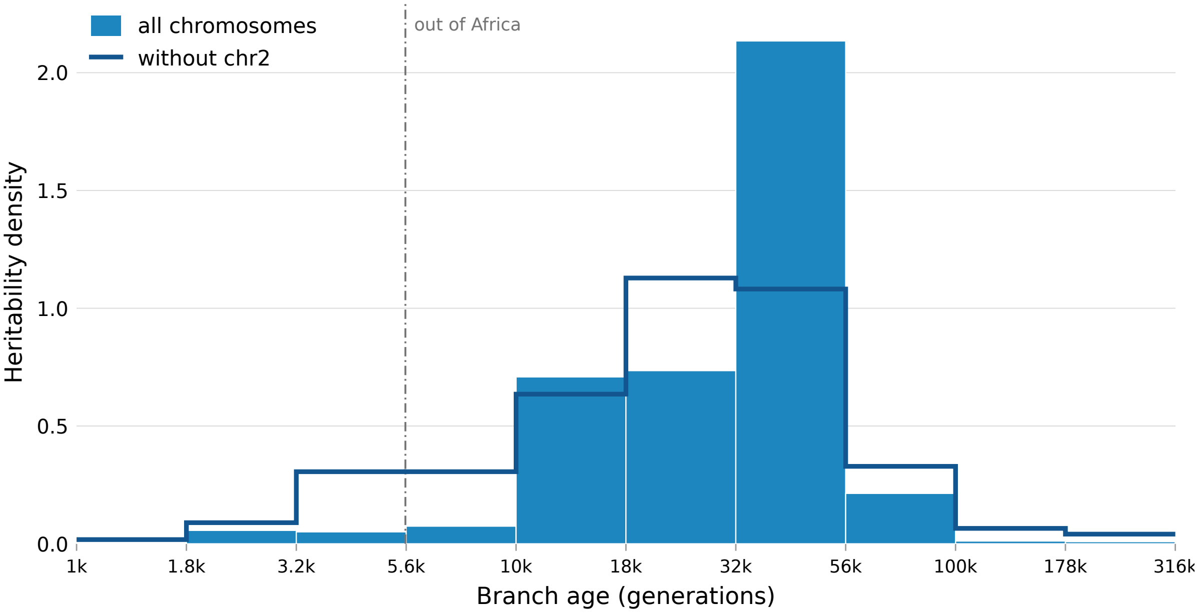


**Supplementary Figure S16: The allele age spectrum for total bilirubin with and without chromosome 2.** Contributions to the heritability of total bilirubin by allele age, estimated from the SARGENT-G SNP effects in the European-ancestry training sample, using all chromosomes (solid light blue) and with chromosome 2 removed from both the band and the total (dark blue outline). Bands are ten equal-width intervals on a $\log_{10}$ scale between 1,000 and 316,228 generations. Dashed line marks the out-of-Africa split.

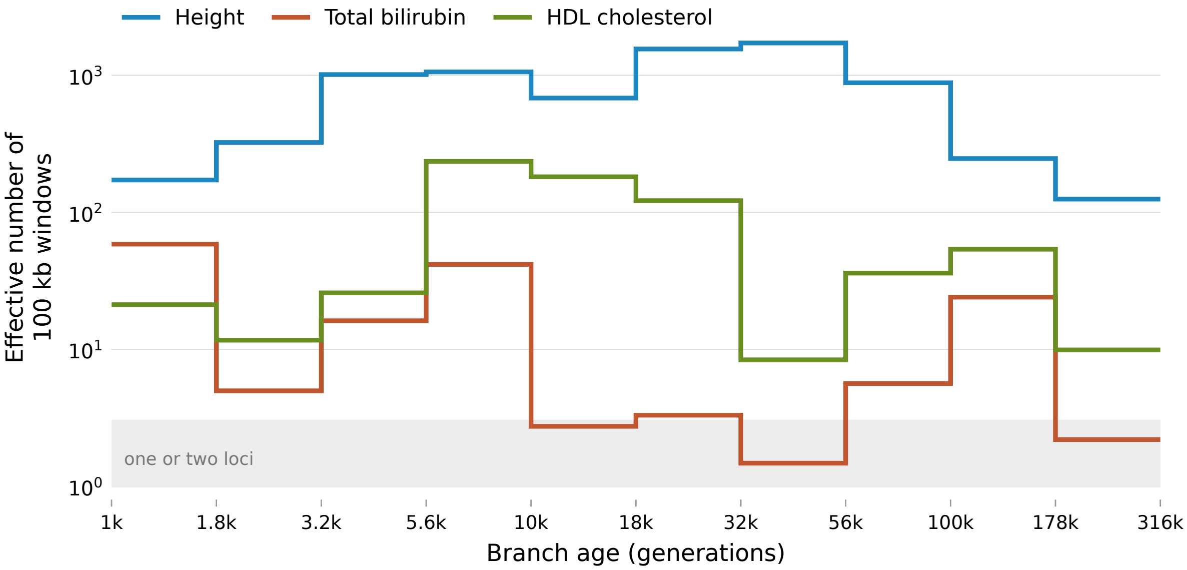


**Supplementary Figure S17: Effective number of contributing windows within each age band of the AAS (All of Us data).** For each age band, the effective number of 100 kb windows contributing to the AAS, computed from the SARGENT-G SNP effects in the European-ancestry training sample (**Methods**), shown on the same age axis as **Fig. 5D–F**. The shaded strip marks values $< 3$, indicating that only one or two loci contribute.
